# How perturbation response scores shape follow-up selection in single-cell chemical screens

**DOI:** 10.64898/2026.12.20.775567

**Authors:** Li Jiang, Yiwen Zhang, Meihua Yan, Jiahong Pang, Hui Li, Xi’ai Wu, Xin Li, Haojun Zhang

## Abstract

Single-cell chemical screens produce more candidates than can be followed up, and similar score rankings may still yield different outcomes. We retrospectively compared five scores in sciPlex3, OP3 and Tahoe-100M at nominal 20% budgets. Detection was split-half transcriptional concordance in a separate culture, donor or plate above a matched vehicle threshold. In sciPlex3, ordinary Euclidean energy V and RMS shared 854/908 selections (weighted Spearman ρ = 0.983), yet V yielded 19 fewer detections (−2.09 percentage points; simultaneous 95% interval, −3.74 to −0.33), the only interval excluding zero among nine primary energy–RMS comparisons. In OP3, Agreement was more strongly associated with whole-screen detection, yet yielded 103/108 detections versus 105/108 for RMS. Agreement gained 53 detections in sciPlex3, whereas in Tahoe it exchanged 10 of 17 wells without changing yield. Independent functional assays showed no consistent advantage. Score evaluation should include the observed outcomes of candidates selected at the intended budget.

---

When a single-cell chemical screen yields more candidates than can be followed up, the choice of ranking score can determine which candidates enter the shortlist. Two scores may rank nearly all candidates alike. Whether the choice matters depends on how the candidates selected by one score perform compared with those they displace.

A candidate can represent one compound at one dose in one cell line [1] or a treatment profiled across many cell lines [2]. Multiplexing has revealed how kinase inhibition alters the response to targeted therapy [3] and how primary ovarian cancer cells respond to different drugs [4]. Screens can also vary the genetic background [5] or combine drugs in the same experiment [6]. A follow-up well may therefore cover several cellular responses, even when it consumes only one place on the list.

High-throughput screening provides a precedent for judging a ranking by what happens to the selected hits. Assay quality can be assessed from the separation and variability of controls [7]. After a screen, the choice of statistic and the treatment of plate effects can alter which compounds qualify as hits [8, 9]. Wu and colleagues compared hit detection and confirmation in single and duplicate screens [10]. Yan and colleagues incorporated structure–activity relationships into hit selection and observed a higher confirmation rate than when they selected compounds by primary activity alone [11].

In transcriptional screens, the Connectivity Map combines signature strength with consistency across replicates [12]. Single-cell data allow comparisons of entire cell populations using distances [13, 14]. They also allow investigators to prioritize cell types by how well treatment status can be classified [15] or to estimate expression shifts while accounting for differences among individuals [16]. These approaches can assign different priorities to the same measured response.

The choice of what to measure next arises at several stages. IterPert uses earlier rounds to select genetic perturbations for a subsequent screen [17]. Wang and colleagues used response reliability to select training examples and estimate the number of cells needed per perturbation [18]. For unmeasured conditions, models can transfer a response to another cell type [19] or extrapolate to a new drug [20]. Other models predict the effects of drug combinations [21] or multigene perturbations [22]. Benchmarks test how well predictions generalize across cellular contexts [23, 24]. Here, each candidate has already been measured. Given a fixed number of follow-up slots, how many of the selected responses can be detected in a separate culture, donor or plate?

We compared root-mean-square (RMS) response magnitude, split-half reproducibility (Agreement) and three energy statistics in sciPlex3, OP3 and Tahoe-100M. At a nominal 20% budget, we tracked which conditions or wells each score added and displaced relative to RMS. We then examined whether vehicle controls could also cross the detection threshold and whether the scores distinguished candidates by independently measured viability or growth inhibition.

## Results

### Highly correlated rankings led to different follow-up yields

Replacing RMS with the ordinary Euclidean energy V statistic in sciPlex3 changed 54 of 908 selections and yielded 19 fewer detections in the other culture. We used each culture in turn to rank compound–cell line–dose conditions and the other to evaluate them (Fig. 1a). This gave 4,486 directional records across 24 strata defined by cell line, dose and culture direction. We counted a detection when split-half concordance in the evaluation culture exceeded the 95th percentile of a matched vehicle null distribution.

**Figure 1.**
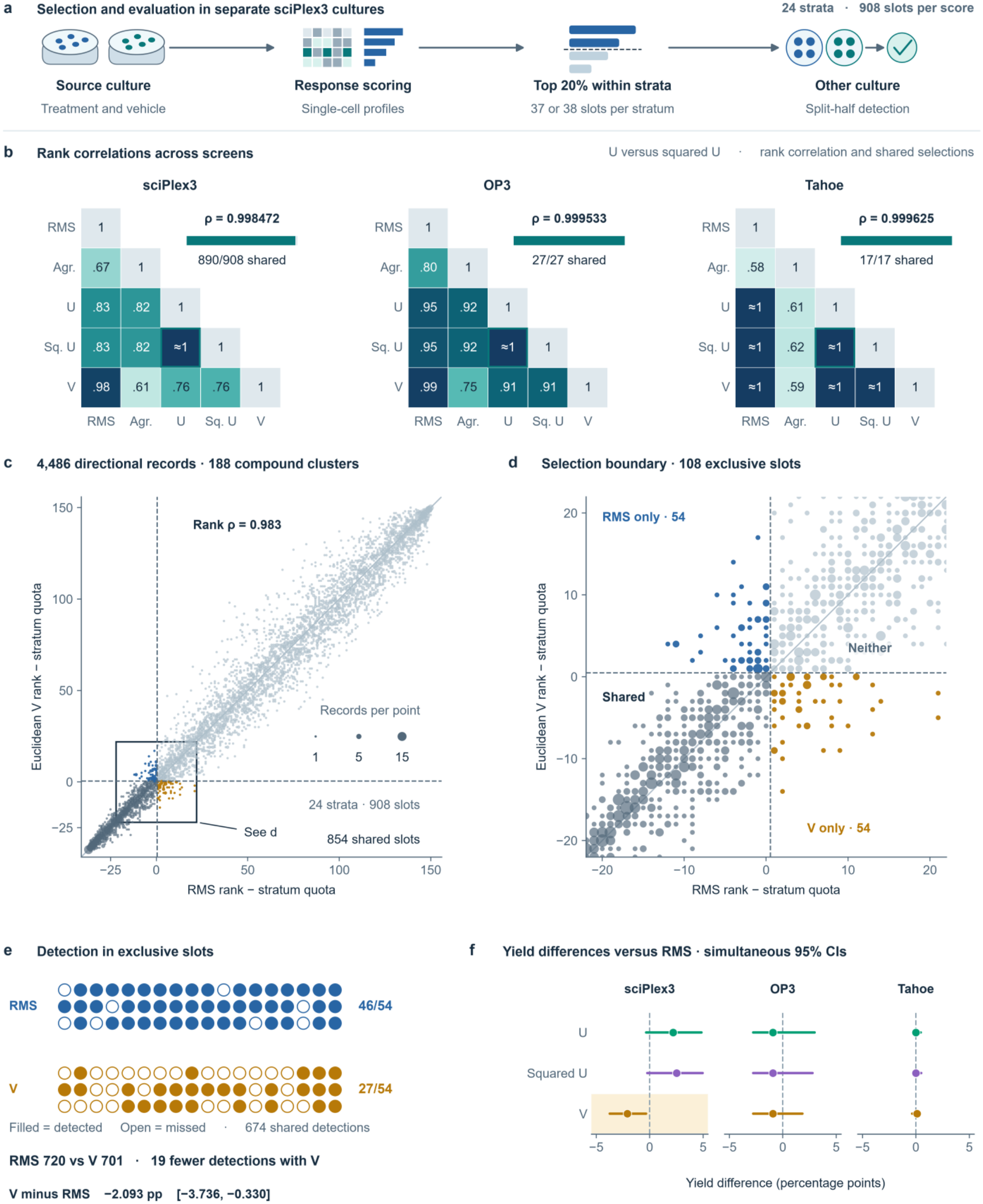
Similar rankings yield different follow-up outcomes in sciPlex3. a, At a nominal 20% budget, each score selected 37 or 38 directional records within each of 24 cell line–dose–culture-direction strata; the other culture supplied the evaluation. b, Pairwise Spearman correlations for five scores, weighted by stratum size in sciPlex3. Teal bars show U versus squared-U list overlap. c,d, Within-stratum ranks relative to each stratum’s selection quota for 4,486 directional records from 188 compound clusters. Dashed lines mark the last selected rank, and d enlarges the boxed region in c. Dark and light gray mark records selected by both scores or neither; blue and ochre mark RMS- and V-exclusive records. Point area represents multiplicity. e, The 854 shared selections contributed 674 detections. The 54 RMS-only selections contributed 46 detections and the 54 V-only selections 27; replacing the former with the latter reduced yield from 720/908 to 701/908. Filled dots mark detections. Exclusive entries are not paired one-to-one. f, Differences from RMS with Bonferroni simultaneous 95% intervals for nine primary contrasts. V minus RMS in sciPlex3 was −2.09 percentage points (−3.74 to −0.33). Intervals condition on measured experiments and thresholds. RMS used all eligible source cells; distance scores used shared samples capped at 256 cells per arm, with ten draws averaged when capped.

The two scores ranked candidates similarly within strata (mean Spearman correlation weighted by stratum size, 0.983) and shared 854 of 908 selections (94.1%, Fig. 1b–d). These shared selections contributed 674 detections to each list. Among candidates selected by only one score, 27 of 54 met the criterion for V and 46 of 54 for RMS. V therefore yielded 701/908 detections and RMS 720/908, a difference of −2.09 percentage points (simultaneous 95% interval, −3.74 to −0.33, Fig. 1d–f).

Of the nine primary comparisons of energy statistics with RMS across three screens, only the interval for ordinary Euclidean V in sciPlex3 excluded zero (Fig. 1f). RMS and Agreement used all eligible source cells. The distance scores used the same samples of up to 256 cells per arm, averaged over ten shared draws when the cap applied. The observed difference therefore cannot be attributed to the formula alone.

### The two U statistics gave similar rankings across screens

Energy statistics compare distances between cells from different groups with distances between cells from the same group [25]. The ordinary and squared Euclidean U statistics had rank correlations above 0.998 in each screen. Their sciPlex3 lists shared 890/908 slots, yielding 740 and 743 detections respectively. Their primary OP3 and Tahoe lists were identical (Fig. 1b and Extended Data Fig. 7d–f).

Ordinary Euclidean U and V used the same sampled cells, features, distances and draw aggregation, differing in within-arm denominators and diagonal treatment. In sciPlex3, U and V shared 739 of 908 selections per list after matching compound, cell line, dose and culture direction. The shared selections contributed 625 detections to each list. Of the 169 selections unique to each list, 115 met the criterion for U and 76 for V (Supplementary Table 8b). U thus yielded 39 more detections than V, a difference of +4.30 percentage points (simultaneous 95% interval, 1.43 to 6.94). In OP3, U and V each yielded 104 detections (0.00 percentage points, −2.78 to 3.70). In Tahoe, U yielded 819 and V 820 (−0.12 percentage points, −0.24 to 0.47). We examined these contrasts after inspecting outcomes and calculated simultaneous intervals for the three exploratory comparisons separately (Extended Data Fig. 3d–f).

With the same cells, features and scaling, squared Euclidean V equals 2p×RMS², where p is the number of features. This known identity concerns a squared-distance reference, whereas the primary V score uses ordinary Euclidean distance. The matched-input check and finite-cell simulation clarify the definitions without attributing the observed list effects to that identity (Extended Data Fig. 7b,c).

### Stronger association across OP3 wells did not translate into higher yield

In OP3, the unit of selection was a treatment well. We used raw counts and pure-DMSO controls from donor 1 to define gene panels and rank 135 wells. We evaluated the selected 27 wells in donor 3 across four equally weighted blood cell backgrounds (Fig. 2a). Across all wells, split-half Agreement correlated more strongly than RMS with the proportion of backgrounds meeting the detection criterion (Spearman ρ = 0.414 versus 0.259, paired difference +0.155, pointwise 95% interval 0.053 to 0.263, Fig. 2b).

**Figure 2.**
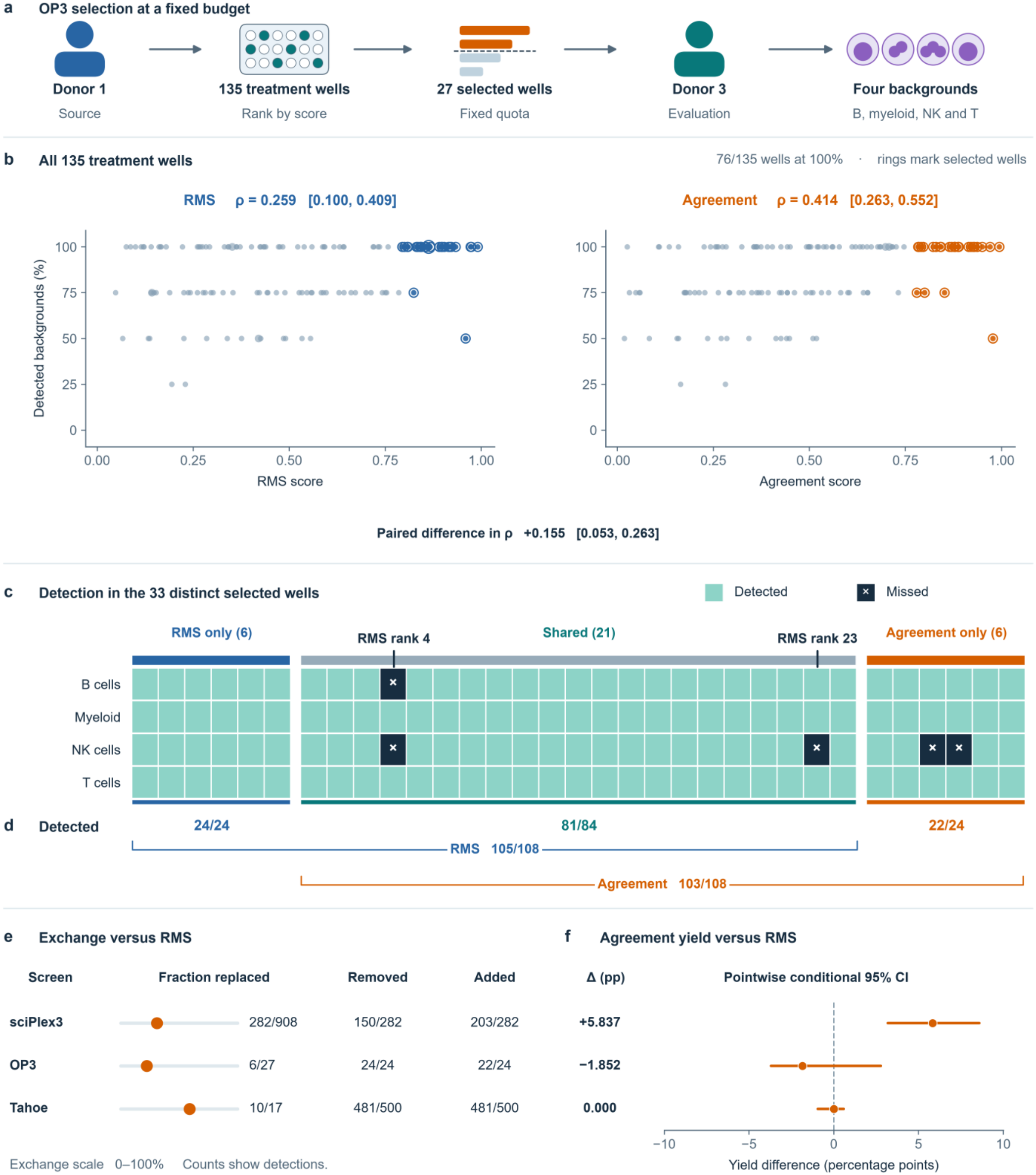
Stronger association across OP3 wells did not improve selected-list yield. a, Donor 1 scores ranked 135 wells and each method selected 27 for evaluation in donor 3 across four equally weighted cell backgrounds. b, Observed score values for all wells; point area scales with coincident observations and rings mark selected wells. Seventy-six wells reached 100% detection. Spearman correlations and the Agreement-minus-RMS difference are shown with pointwise 95% intervals. c, Columns show the 33 distinct selected wells in score-rank order. Crosses mark five missed detections among 132 selected well–background measurements; the wells at RMS ranks 4 and 23 accounted for three shared misses and were selected by all five methods. d, Shared wells contributed 81/84 detections, RMS-only wells 24/24 and Agreement-only wells 22/24; brackets show whole-list totals among 108 measurements per method. e, Fraction of decision slots exchanged across screens; a slot is a directional condition in sciPlex3 or a well in OP3 or Tahoe. OP3 and Tahoe outcomes are evaluated across four and 50 backgrounds, respectively. f, Whole-list yield differences with conditional pointwise 95% intervals from 10,000 paired compound-cluster draws with reranking. These contrasts are separate from the nine primary energy comparisons. In the primary Tahoe direction, both methods yielded 819/850 detections.

Of the 33 distinct wells selected by either score, the 21 shared wells contributed 81/84 detections. All 24 well–background measurements from the six wells unique to RMS met the criterion. Even if every incoming measurement had met it, Agreement could only have matched RMS. The six incoming wells contributed 22/24 detections (Fig. 2c,d). Agreement yielded 103/108 detections and RMS 105/108, a difference of −1.85 percentage points (pointwise 95% interval, −3.70 to 2.78, Fig. 2e,f).

A post hoc review showed that the three well–background measurements below threshold on the RMS list came from two wells selected by all five methods. Their RMS ranks were 23 and 4, within the cutoff of 27. Supplementary Note 10 gives the complete ranks and tie rule. The RMS lists were nested. The first 14 wells gave 54/56 detections and the first 27 gave 105/108. Each energy strategy exchanged two wells versus RMS, with 7/8 incoming and 8/8 displaced detections.

### Agreement increased observed yield in sciPlex3 and left it unchanged in Tahoe

We knew the earlier Agreement selection results before extending the comparison to all five scores. In sciPlex3, the 626 slots shared with RMS contributed 570 detections. Agreement added 282 slots with 203 detections and displaced 282 with 150. This exchange yielded 53 more detections (773 versus 720 of 908), a difference of +5.84 percentage points (pointwise 95% interval, 3.19 to 8.59, Fig. 2e,f). Scoring used source-only features, but eligibility and evaluation features drew on both cultures. The gain applies to cross-culture detection under these conditions (Supplementary Notes 2 and 4).

In Tahoe, we selected 17 of 84 wells on plate 6 and evaluated each across 50 equally weighted backgrounds on plate 14. Agreement shared seven wells with RMS and replaced ten. Incoming and displaced wells each gave 481/500 detections. Both lists gave 819/850. The difference was 0.00 percentage points (pointwise 95% interval, −0.94 to 0.59, Fig. 2e,f). One plate pair and an interval spanning zero do not establish equivalence.

Across the five budgets from 10% to 50%, sciPlex3 V–RMS point differences were negative, whereas OP3 Agreement–RMS differences changed from zero to negative and then positive (Extended Data Fig. 3). We varied these nested quotas to assess sensitivity to budget. They reuse the same observations and cannot identify an optimal budget. Secondary source–evaluation response correlation and continuous reliability are shown for the full 18-comparison energy–RMS simultaneous family (Extended Data Fig. 4). They share source information or the primary endpoint’s construct and supply no independent functional replication.

### Vehicle controls exceeded score thresholds under two distinct designs

In OP3, we compared each of 16 donor 3 vehicle wells with other vehicle cells from the same plate and background. We used donor 1 features and excluded the query well from both the reference and null pools. All five scores jointly exceeded their descriptive threshold in 42/56 supported well–background units, involving 15/16 wells (Fig. 3a–c). Eight possible units lacked support.

**Figure 3.**
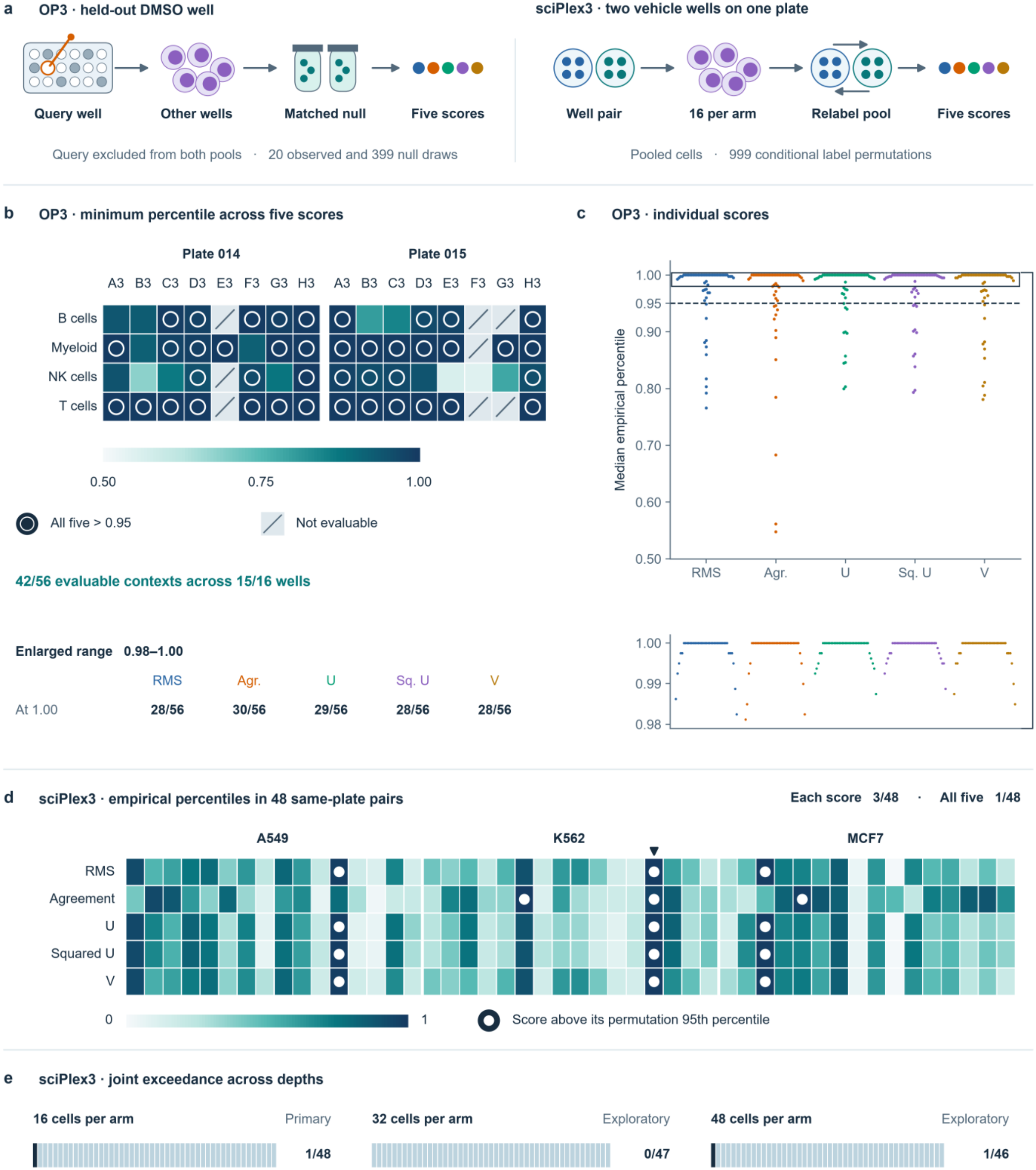
Physical vehicle measurements under two distinct null designs. a, Distinct physical-vehicle null designs. In OP3, each query well was excluded from its reference and cell-null pools (20 observation and 399 cell-null draws). In sciPlex3, labels were permuted 999 times between same-plate vehicle wells using 16 cells per arm at the primary depth. b, Minimum of five median empirical percentiles for each supported OP3 well–background. Rings mark joint exceedance above 0.95; slashes mark unsupported cells. Of 56 supported combinations, 42 exceeded jointly, and 15/16 wells had at least one joint exceedance. c, All 56 OP3 values by score; the lower view expands 0.98–1.00. Counts give values equal to 1.00 and the dashed line marks 0.95. d, Empirical percentiles for 48 same-plate sciPlex3 pairs. White dots mark values above the method-specific type-7 permutation 95th percentile. Each method exceeded in three pairs; the triangle marks the single joint exceedance. e, Joint exceedance counts across supported pairs at 16, 32 and 48 cells per arm (1/48, 0/47 and 1/46). The higher-depth analyses are exploratory. The two designs use different null distributions and support, so their exceedances do not define comparable false-positive rates.

In sciPlex3, 96 vehicle wells formed 48 same-plate pairs. At 16 cells per arm, each score exceeded its conditional permutation threshold in 3/48 pairs and all five jointly in 1/48 (Fig. 3d,e). Joint exceedances occurred in 0/47 and 1/46 supported pairs at the exploratory depths of 32 and 48 cells per arm, respectively (Extended Data Fig. 1). Different reference pools, permutation units and denominators prevent direct false-positive-rate comparison or subtraction from treatment yields.

### Functional assays showed no consistent advantage for any score

We next asked whether higher scores corresponded to greater drug sensitivity. PRISM measured 120-h viability independently of the 24-h sciPlex3 transcriptional screen in an activity-preselected cohort [26]. Exact-identity matching yielded 114 compound–line pairs from 60 structures, with 57 pairs each in A549 and MCF7 (Fig. 4a,b). Equal-line mean Spearman correlations with negative viability area under the curve (−AUC) ranged from 0.580 to 0.621 (Extended Data Fig. 2e). The Agreement–RMS difference was +0.018 (simultaneous 95% interval, −0.101 to 0.131). All four simultaneous intervals included zero (Fig. 4c). Selecting 12/57 per line changed zero to three candidates versus RMS (Extended Data Fig. 5).

**Figure 4.**
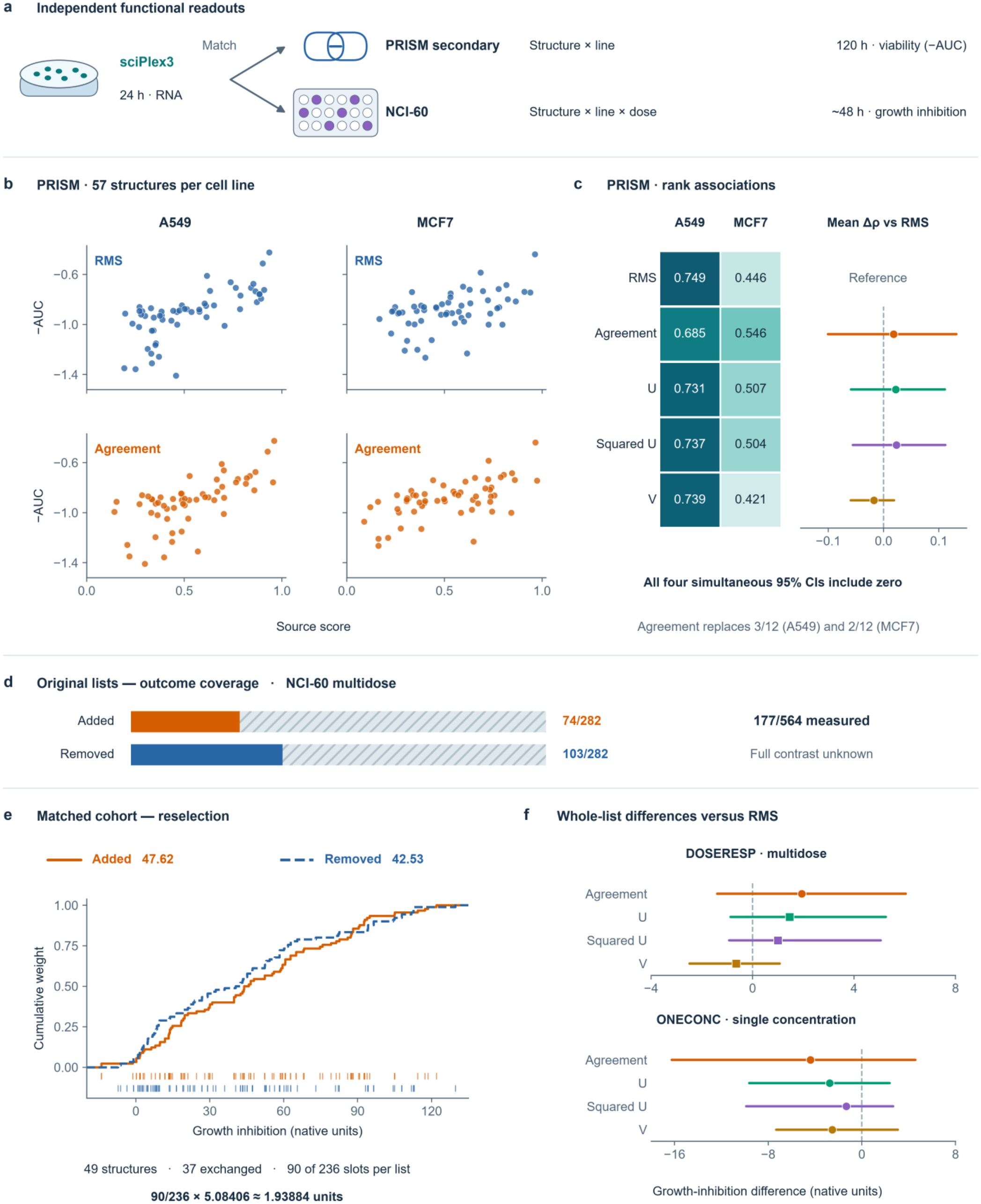
Functional phenotypes of selected and exchanged candidates. a, Separate matches connect sciPlex3 at 24 h with PRISM viability at 120 h and NCI-60 growth inhibition at approximately 48 h. The assays use different cohorts and materials. b, PRISM native negative area under the curve (−AUC) against two source scores in an activity-preselected cohort of 60 structures; each cell line contributes 57 observations. c, Per-line Spearman correlations and equal-line mean differences from RMS with simultaneous 95% intervals across four contrasts. All intervals include zero. Agreement replaced 3/12 A549 and 2/12 MCF7 selections. d, Multidose outcome coverage among original Agreement–RMS exchanges; hatching marks missing outcomes. Only 177/564 exclusive directional entries were observed, leaving the complete original-list contrast unidentified. e, Reselection within 564 matched conditions from 49 structures using its own quotas. Steps show cumulative absolute design weights normalized within each exchange group; rugs mark 90 added and 90 displaced entries from 37 structures. Entries reuse entity-level outcomes and are not paired one-to-one. Mean outcomes were 47.62 and 42.53, corresponding to +1.94 units across 90/236 slots. f, Whole-list differences in native growth-inhibition units. Circles show conditional pointwise 95% intervals; squares show Bonferroni simultaneous 95% intervals for three multidose energy contrasts. Agreement estimates were +1.94 (−1.40 to +6.04) for multidose and −4.38 (−16.24 to +4.58) for exploratory single concentration.

Did the change in the sciPlex3 list that yielded 53 additional detections also increase growth inhibition? NCI-60 measurements [27] covered only part of the original sciPlex3 exchange between Agreement and RMS. Multidose measurements (DOSERESP) covered 74/282 added and 103/282 displaced entries, or 177/564 exclusive directional records (Fig. 4d). Single-concentration measurements (ONECONC) covered 34/122 exclusive entries at 10 μM. Neither resource identified the full original-list contrast.

We could instead ask which candidates the two scores would select if eligibility were restricted to conditions with matched growth measurements. Matching by structure, cell line and dose in DOSERESP gave 49 structures and 564 conditions. The 564 original records count the two culture directions separately. The matched set counts each structure–line–dose combination once. Agreement replaced 90 of 236 slots per list, involving 37 structures. Mean growth inhibition was 47.62 for added entries and 42.53 for displaced entries. Across 90 of 236 selected slots, this corresponded to a whole-list difference of +1.94 units (pointwise 95% interval, −1.40 to 6.04, Fig. 4e,f). The two equally weighted source cultures gave +4.76 and −0.88 while reusing external outcomes.

Exploratory ONECONC reselection at 10 μM comprised 37 structures, 107 conditions and 44 slots. Replacing 17 slots gave −4.38 units (pointwise 95% interval, −16.24 to 4.58, Fig. 4f). The estimates differed in sign, but this exploratory comparison does not establish an interaction.

The 107 complete-score ONECONC conditions comprised 90 shared conditions and 17 additional conditions; Supplementary Table 11e reports the earlier coverage counts and the single shared MCF7 condition without complete source scores. Table 1 summarizes how to compare follow-up decisions at a fixed budget.

**Table 1.**
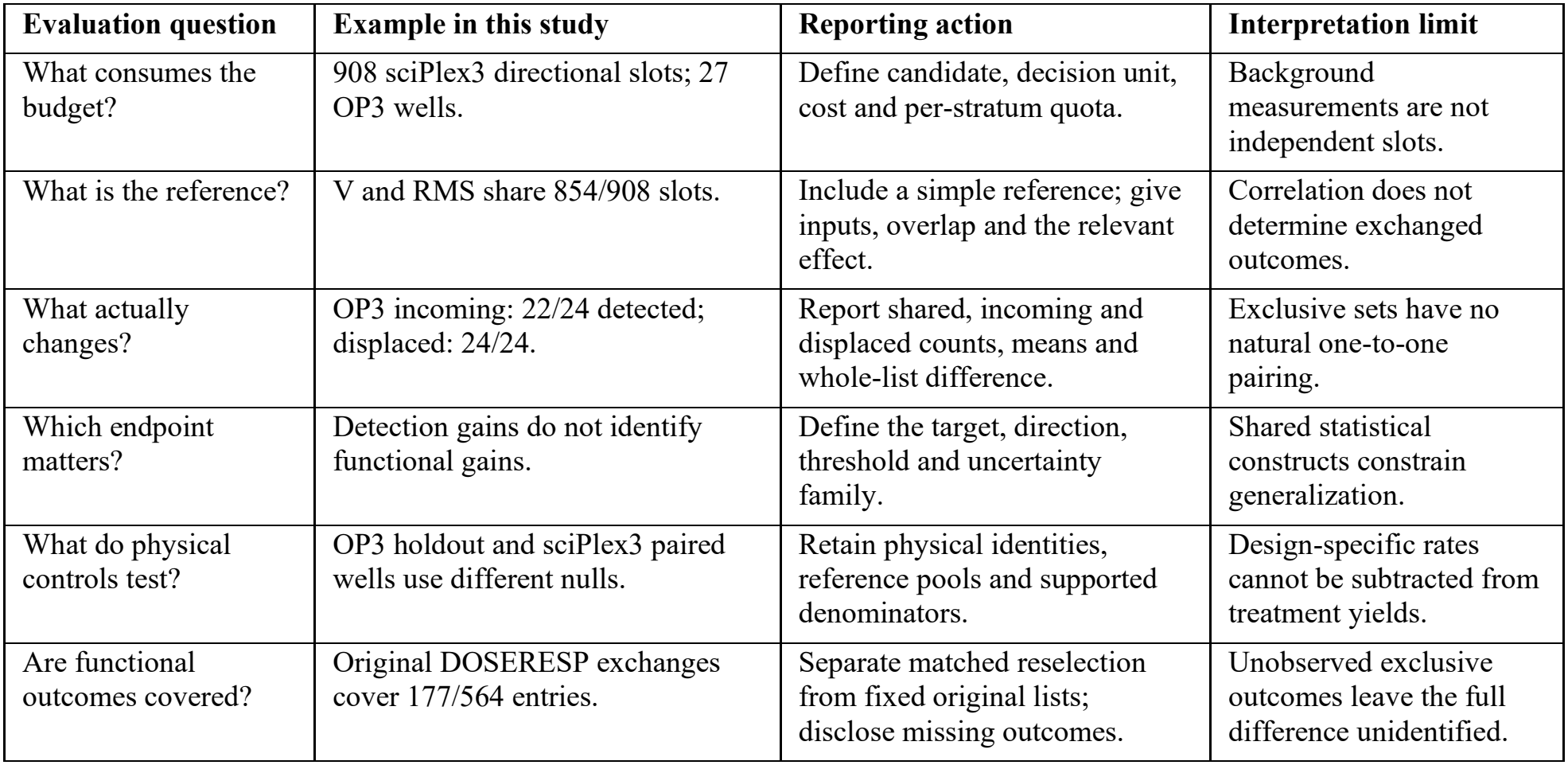
Six questions for reporting a follow-up decision.

## Discussion

In sciPlex3, two scores with a rank correlation of 0.983 shared 854 of 908 selections, yet ordinary Euclidean V yielded 19 fewer detections than RMS. In OP3, Agreement correlated more strongly with detection across all 135 wells. At a budget of 27 wells, we observed two fewer detections with Agreement than with RMS (103/108 versus 105/108). The pointwise 95% interval for the difference included zero (−3.70 to 2.78 percentage points). Agreement yielded 53 additional detections in sciPlex3 and the same number as RMS in Tahoe.

Virtual screening methods have long been evaluated on how early active compounds appear in a ranking [28]. A fixed follow-up budget makes it possible to ask a more specific question. What did the candidates entering the list contribute compared with those they displaced? In OP3, all 24 measurements from the six wells selected by RMS alone met the criterion, leaving no room for improvement. The six wells selected by Agreement alone contributed 22 detections. At other budgets, different wells entered the comparison and the estimated difference changed sign. In Tahoe, exchanging ten of 17 wells left yield unchanged because each exclusive set contributed 481 detections. With equal costs per selection, the fraction exchanged bounds the possible difference in binary yield. The outcomes of those exchanges determine its size and direction.

The two changes to the energy statistic had different consequences for selection. Switching from ordinary to squared Euclidean distance while retaining the U estimator left 890 of 908 sciPlex3 selections in common. Switching from U to V at the same ordinary Euclidean distances left 739 in common. The latter comparison holds cells, features and draws fixed and isolates how within-group distances enter the statistic. We examined it after seeing the outcomes. The primary comparison of V with RMS also changes cell sampling, as V used at most 256 cells per arm and RMS used all eligible cells. The identity relating squared Euclidean V to RMS applies only to matched inputs.

The choice of comparator also affects how a benchmark is interpreted. Ahlmann-Eltze and colleagues found that deep learning models for genetic perturbations did not outperform simple linear predictors [29]. Miller and colleagues found that such models could outperform uninformative baselines on calibrated metrics [30]. Systema showed how shared variation can inflate apparent predictive accuracy [31]. In our measured screens, a related issue arises because Agreement and the detection criterion both use split-half concordance. In sciPlex3, Agreement used features from the source culture, but eligibility and evaluation features drew on both cultures. The 53 additional detections therefore quantify cross-culture concordance under this design.

Even vehicle wells could yield high scores. In OP3, all five scores exceeded their respective thresholds in 42 of 56 supported vehicle well–background measurements. OP3 compared individual wells with cells from other wells, whereas sciPlex3 permuted labels within pairs of wells. Each result describes specificity under its own reference distribution.

Phenotypic profiles can help predict compound activity [32], and short-term transcriptional responses can predict longer-term viability [33]. Brouwer and colleagues found that predicted post-treatment profiles improved drug-response prediction even when reconstruction accuracy was modest [34]. Here the question was whether the compounds selected for their transcriptional response also showed greater sensitivity in an independent assay. Given reports of both discordance [35] and agreement [36] across pharmacogenomic screens, we interpret the 120-h PRISM viability and approximately 48-h NCI-60 growth measurements separately. Neither assay showed a consistent advantage for any score.

This comparison was retrospective, and we knew the earlier Agreement results before extending it to five scores. With one evaluation donor in OP3 and one plate pair in Tahoe, the intervals quantify uncertainty conditional on the measured experiments and cannot estimate variation across new donors, cultures, plates or laboratories. Functional measurements covered only part of the original lists, and NCI-60 reselection addressed the subset of candidates with matched measurements.

For a screen with a fixed follow-up budget, we suggest reporting the selection unit and quota, the overlap with a reference list and the outcomes of the candidates entering and leaving the list (Table 1). The accompanying fixed-list checker uses observed outcomes to calculate the difference in yield between two lists when that difference is identifiable. Uncertainty requires a separate analysis. Reporting the difference and its interval alongside rank correlation shows what the choice of score meant at the intended budget.

## Online Methods

### Study design and data sources

We retrospectively evaluated follow-up decisions for chemical perturbations that had already been measured. We used sciPlex3 single-cell RNA measurements from GSE139944 [1], OP3 donor profiles from GSE279945 [23], and the Tahoe-100M Plate 6 and Plate 14 inputs [2]. Independent viability measurements came from the official PRISM Repurposing 19Q4 secondary-screen release [26, 37].

NCI-60 growth measurements used the classic October 2026 release [27]. Supplementary Table 1 describes the analysis units and data transformations. All available observations meeting the study-specific rules were retained. We analyzed the three screens separately.

sciPlex3 contributed A549, K562 and MCF7 cells at 10, 100, 1,000 and 10,000 nM. The theoretical design contains 188 compounds × 3 cell lines × 4 doses = 2,256 compound–line–dose combinations. The paired-condition table contains 2,255 combinations. The available records do not establish the reason for one absent theoretical combination. Of those, 2,243 met the common-support rules, including at least six treated cells in both cultures. Both culture directions yielded 4,486 directional records across 24 line–dose–direction strata, 188 compounds and 908 selected slots. The paired eligibility rules and original assessment features contain information from both cultures. The source-only sensitivity changed the scoring features while preserving this assessment population.

OP3 used donor 1 for scoring and donor 3 for evaluation, with B-cell, myeloid, NK-cell and T-cell backgrounds receiving equal weight. Controls were restricted to the pure-DMSO identifier LSM-36361 and matched within plate and context. Donor 2 expression was excluded from computation. Source scoring required at least six treatment cells and two matched controls. The primary intersection contained 135 compound-treatment wells with source and evaluation support in all four contexts. The earlier mixed-CONTROL continuous-analysis cohort is a separate population and is excluded from these comparisons.

Tahoe used 5 μM treatment wells shared between Plate 6 and Plate 14. Primary common support comprised 84 treatment wells in 50 nested cell backgrounds. Each background required source score and evaluation endpoint support, including at least six treated and eight vehicle cells for the original profile construction. Plate 6 supplied source scores and Plate 14 supplied outcomes. The reciprocal direction reuses the experiment and is included only in the supporting tables. The experiment supplies one evaluation plate pair.

### Expression representation and source feature selection

For count-based inputs, each cell’s counts were divided by its library total over the full measured gene set, scaled to one million and transformed by the natural logarithm of one plus the result. Gene restriction followed library-size calculation. OP3 counts were read from the integer-valued raw count layer, with 21,265 raw features, correcting an earlier processed-layer interpretation. Within each source context, the main panel contained the 2,000 genes of greatest source-vehicle variance in source order. OP3 gene panels were defined from donor 1 vehicle cells and used for donor 1 candidate scoring and donor 3 detection and physical vehicle evaluation. Tahoe used the corresponding source-plate panel. Source sciPlex3 rankings used source-culture vehicle variance. Its original assessment panel was selected across the paired cultures and remained fixed for evaluation.

RMS and Agreement retained their original full-source-cell definitions. Distance methods used common deterministic treatment and vehicle samples, capped at 256 cells per arm. If either arm exceeded this cap, the statistic was averaged over ten shared deterministic draws. Uncapped arms retained all available cells. The matched-input identity check used exactly the cells and features supplied to its two calculations. Its identity does not imply identical inputs for the full-source RMS ranking and capped distance rankings.

### Response statistics

Let X = {x₁,…,xₙ} and Y = {y₁,…,yₘ} denote treated and matched vehicle cell vectors in the same p-dimensional expression space. Define the response vector Δ = mean(X) − mean(Y). RMS magnitude is

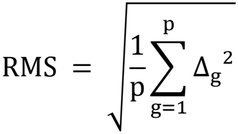

For each of ten deterministic cell partitions, treatment and vehicle cells were split into two disjoint, approximately equal halves within their original pools. Agreement is the median Spearman correlation across the ten pairs of treatment-minus-vehicle half-response vectors. Average ranks were used for tied expression values.

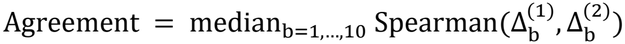

The correlation type, partition construction and aggregation define the Agreement implementation evaluated here.

We used distance-based two-sample statistics [25, 38]. For distances of negative type, energy distance also has a kernel representation [39]. For a symmetric distance d, the energy U statistic is

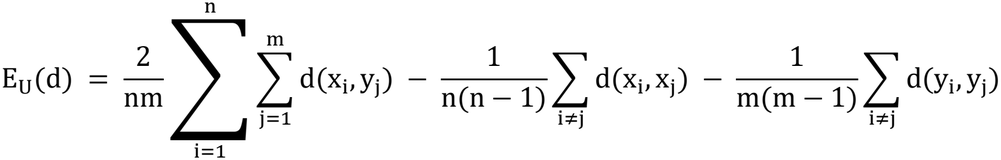

The energy V statistic is

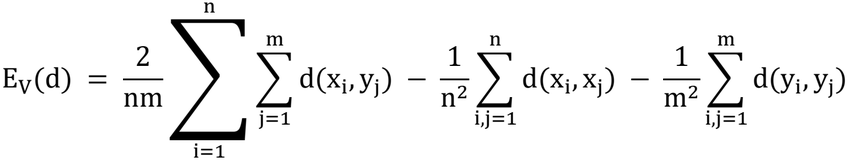

The U form requires at least two cells per arm. V includes the zero diagonal distances. Ordinary Euclidean U and V use d(x,y) = ||x−y||₂. Squared Euclidean U uses d(x,y) = ||x−y||₂². Negative U estimates were retained on their native scale. Under matched inputs, squared Euclidean V and U satisfy

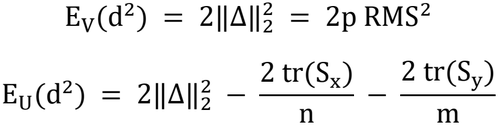

Here Sₓ and Sᵧ are unbiased sample covariance matrices, and d² denotes squared Euclidean distance. The squared-distance statistics therefore have different distributional information from ordinary energy distance [25]. Across repeated shared draws the identity is averaged as 2p times the mean of per-draw RMS², not 2p times the square of mean RMS.

The distance comparisons are formula-level adaptations in a common log-transformed expression representation. scPerturb and Pertpy motivate the selected definitions [13, 14]. Their native workflows can use different representations, preprocessing, software defaults and inferential procedures. Our results apply to the stated implementations. Supplementary methods with restricted support were kept outside the five-method primary panel.

### Finite-cell simulation

The Gaussian simulation generated independent standard-normal cell vectors in p=96 dimensions, with n=8, 16, 32 or 64 cells per arm. Each depth and state used 160 independent draws with seed 20261218. The shifted state added 0.9 to the first 12 features of one arm. Extended Data Fig. 7c displays the exchangeable state. These simulations describe the specified synthetic distributions.

### Held-out transcriptional outcomes

We defined detection in the evaluation culture, donor or plate by comparing split-half transcriptional concordance with a matched vehicle threshold. The half-support n was the largest supported power of two satisfying 2n ≤ Ntreated and 4n ≤ Nvehicle. The primary support required n ≥ 2. A deterministic parent pool of 2n treated cells and a separate parent pool of 2n plate-matched vehicle cells were held fixed. Ten partitions split each parent pool into halves of n cells. The median Spearman correlation between the two treatment-minus-vehicle response vectors defined continuous evaluation reliability.

For each of 399 null trials, 4n vehicle cells were sampled and divided into a pseudo-treatment parent pool of 2n cells and a reference parent pool of 2n cells. Their memberships stayed fixed across the ten internal partitions, preserving the same dependence as the observation statistic. Null construction was specific to plate, context and support. The linear-interpolation empirical 95th percentile, equivalent to R quantile type 7 [40], supplied the threshold. A success required the observed median correlation to exceed this value strictly. These thresholds quantify a conditional cell-sampling comparison within the observed experiment.

The corrected computation preserved these parent-arm identities. Earlier implementations repartitioned a null parent pool across the ten repeats and were replaced. In Tahoe, the corrected null also used a new deterministic seed key. The combined effects of dependence correction and the changed Monte Carlo stream on old-to-current thresholds are inseparable in the reported comparison. Supplementary Note 4 describes the corrections and the earlier results they affected.

Continuous reliability was a secondary outcome. A further secondary outcome was the Spearman correlation between full source and evaluation treatment-minus-control response profiles. This shares source information with the ranking statistic. Supplementary Table 5 gives the results and sample sizes for analyses with centered responses and disjoint source cells or features. All secondary outcomes retain their native scales and exploratory interpretation.

### Fixed-budget policies and candidate exchange

Within each sciPlex3 line–dose–direction stratum, candidates were ranked by decreasing source score, with ascending compound identifier resolving ties. The quota was ceil(0.2N − 10⁻¹²). The 24 strata supplied 454 slots per direction and 908 total slots. These are dependent counterfactual selections across the same measured conditions.

OP3 and Tahoe used the physical treatment well as the decision unit. Within each source background, scores were converted to within-background percentiles before averaging. OP3 used average-tie ranks transformed as (rank − 0.5)/N. Tahoe used average-tie ranks transformed as (rank − 1)/(N − 1), with the aggregated score rounded to 12 decimal places before stable ordering. We used each screen’s original percentile transform. The reason for the difference is unknown. Background percentiles were averaged with equal weights, with deterministic compound identifiers resolving ties. OP3 selected 27 of 135 wells, and Tahoe selected 17 of 84. Outcomes were averaged equally over the four or 50 backgrounds. Successful well–background measurements therefore have denominators of 108 or 850. Cell support ranked source treated-cell counts under the same aggregation. Uniform-random performance is the exact expected outcome under the same quotas. The observed constrained oracle orders the known outcomes under the same selection constraints and provides a retrospective upper reference.

For equally weighted selected lists of size K, R incoming and R displaced candidates, shared members cancel from the mean difference:

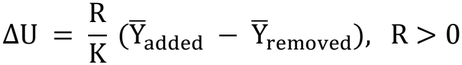

Here ΔU is alternative minus reference and the barred terms are the incoming and displaced means. For R=0 the net difference is zero and exclusive-set means are undefined. For outcomes in [a, b], the absolute difference in mean yield is bounded by (b − a)R/K. For binary detection or detection proportions, this reduces to |ΔU| ≤ R/K. We report PRISM and NCI-60 contrasts on their native scales without clipping. For strata h with prespecified nonnegative weights w_h_ summing to one, equal within-stratum quotas K_h_ and exchanged counts R_h_, the corresponding comparison is

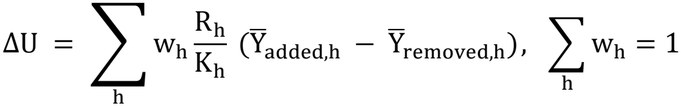

For outcomes in [a_h_, b_h_] within stratum h, the absolute contrast is bounded by the sum of w_h_(b_h_ − a_h_)R_h_/K_h_. Arbitrary stratum weights do not justify replacing this sum by a pooled R/K bound. A stratum with R_h_=0 contributes zero without assigning a mean to an empty set. sciPlex3 weights each stratum by K_h_ divided by the total number selected, so its pooled selected-slot decomposition is valid. For OP3 and Tahoe, first define the equally weighted physical-well outcome over B supported backgrounds by

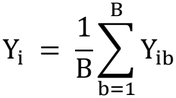

Here B is four for OP3 and 50 for Tahoe. The well is then an equally weighted decision unit within its selected set. Equal experimental cost was assumed within each budget. The formulas preserve each experiment’s selection constraints and outcome weights.

### Conditional inference and source-cell stability

Cells from the same sample can be correlated [41], so comparisons of cell states across conditions must account for between-sample variation [42, 43]. We distinguished the unit of selection from the unit of replication [44]. Because a compound could contribute multiple doses, cell lines or culture directions, we resampled compounds as clusters [45].

Fixed-budget intervals used 10,000 paired multinomial compound-cluster bootstrap draws with seed 20261216. Each compound’s doses, cell lines, backgrounds and dependent directions shared a multiplicity. All methods used the same draw weights. Background percentiles and quotas were recalculated and candidates reranked using the original source scores. Bootstrap list expansion allowed partial multiplicities at the boundary. Percentile intervals condition on the observed experiments, cells, feature panels, controls, endpoints and thresholds. Fixed-list reweighting estimates a separate conditional quantity and is supplied in the source tables.

The nine primary energy-versus-RMS comparisons comprised three definitions in three systems. Bonferroni simultaneous 95% intervals [46] used tail probabilities 0.025/9 and 1−0.025/9. The exploratory secondary family contains 18 energy–RMS comparisons across two continuous endpoints and three screens, with tail probabilities 0.025/18 and 1−0.025/18. Because we knew the earlier Agreement results, we report pointwise conditional 95% intervals for these contrasts. All-candidate association intervals also used compound clustering. The direct ordinary U–V comparisons were examined after outcome inspection and used both pointwise intervals and a separate three-comparison simultaneous family. Identical observed outcomes and intervals spanning zero leave equivalence untested.

Source-cell stability used 100 planned draws with seed 20261218. Each arm contributed min(32, floor(0.8N)) cells, requiring at least four. Matched vehicle pools shared sampling indices. Top-20% Jaccard values were calculated relative to the full-source ranking and, separately, to a same-depth reference. For each method in the primary screens, 100 comparisons with the full-source ranking and 99 with the same-depth reference were estimable per ranking unit. These draws describe conditional computational stability. Unsupported draws and cohorts are reported with their denominators.

### Physical vehicle controls

OP3 used all 16 physically identified donor 3 vehicle wells across four cell populations. For each query well, reference cells and null draws came from the other vehicle wells on the same donor 3 plate in that population, with the query well excluded. The gene panels were defined from donor 1. Twenty observed draws were compared with 399 matched remaining-pool cell-null draws for each method. A supported well–context unit exceeded the descriptive criterion when its median empirical percentile was strictly greater than 0.95. The primary summary reports all-five joint exceedance across 56 supported units and the count of physical wells with at least one such context. Eight of 64 possible units lacked sufficient support. A well can contribute several dependent contexts.

sciPlex3 used 96 author-labelled vehicle wells forming 48 same-plate pairs. The main analysis sampled 16 cells per arm and used 999 conditional label permutations of the paired-well cells. A score exceeded its threshold when its observed value was strictly greater than the type-7 95th null percentile. After the primary analysis, we explored sensitivity to sampling depth using 32 and 48 cells per arm.

The original authors’ hash-quality filter retained 13,004 of 15,494 relevant vehicle cells. Retention included marked asymmetry in two wells, from 242 to 21 cells and from 96 to 37 cells. Missingness could depend on unmeasured cell properties. The OP3 and sciPlex3 designs yield procedure-specific diagnostics. They provide no shared false-positive-rate comparison.

### PRISM chemical mapping and functional evaluation

For the primary PRISM cohort (A), we matched compounds by their full standard InChIKey [47] and required all four source doses in both culture directions for each cell line. Adding parent-only matches (B) defined the sensitivity cohort (A+B). Primary support comprised 114 compound–line pairs from 60 entities. A549 and MCF7 each had 57 pairs, with 54 entities shared between lines. This broader cohort comprised 127 pairs and 67 entities. Source percentiles were calculated within the full sciPlex3 line–dose–direction candidate population using average rank divided by N, then averaged over the eight dependent dose–direction slots.

The official eight-dose secondary-screen AUC supplied the phenotype Y = −AUC on its native scale, without clipping. Lower viability AUC therefore gives larger Y. The Extended Data Fig. 2c aggregation sensitivity is shown for population A, with 57 pairs per line. The median-aggregation analysis in Supplementary Table 7h uses the broader cohort, with 64 A549 pairs and 63 MCF7 pairs. Its differences therefore reflect both aggregation and cohort composition. The MTS010 redo measurement took precedence over the earlier HTS002 version for the same curve. They were treated as versions of the same measurement. The secondary cohort was selected through a preceding activity screen. Source transcription was measured at 24 h and PRISM viability at 120 h over different dose schedules.

We calculated Spearman association separately by line and averaged the two correlations with equal weights. Compound-cluster bootstrap inference used 10,000 draws and seed 20261219, preserving shared compounds between lines. Four method-versus-RMS contrasts used Bonferroni simultaneous 95% intervals. At the nominal 20% budget, each line selected 12 of 57 candidates. We compared mean Y with the expectation under uniform random selection and with RMS, and counted the candidates exchanged. Sensitivity analyses varied the mapping rule, source direction, aggregation and assay version. We also adjusted for cell support and examined the influence of individual entities by omitting each in turn. We had seen the MCF7 result for TAK-901 (S2718) in an earlier analysis. We retained it in the primary analysis and repeated the correlation analysis without it. The functional evaluation was exploratory.

### NCI-60 identity, matching and functional selection

Classic DOSERESP and ONECONC data used October 2026 attachment version 21, with the corresponding data dictionaries [27]. The classic assay measures approximately 48-h growth using the sulforhodamine B assay [48, 49]. Multidose testing can reflect earlier activity-based entry, and the single-concentration archive also has a screening history. Neither resource establishes an unselected population. Matching used exact full standard InChIKeys, traceable official NSC identifiers, single-fragment structures and no unspecified potential stereochemistry. We used version 12 of the NCI structure records [50]. Source aliases sharing a structure used the arithmetic mean of raw scores. Lexical representative source catalog identifier followed by full key resolved ties. Only exact-identity common-support candidates entered functional evaluation.

The matched models were A549, K562 and MCF7. DOSERESP’s actual CONCENTRATION in M encodes log10 values −8, −7, −6 and −5. ONECONC’s own dictionary encodes actual molar concentration 0.00001. LOG_HI_CONCENTRATION was excluded from dose matching. Available outcomes were restricted to conditions scored by all five methods in both source cultures. Within each line–dose–direction stratum, we ranked candidates by decreasing score and applied the same tie rules to make ceil(0.2N−10⁻¹²) selections anew. Multidose selection supplied 118 slots per direction, or 236 total. Single-concentration selection supplied 22 per direction, or 44 total.

NSC aliases were deduplicated by structure×line×actual dose×EXPID. Numerically identical summaries collapsed. Conflicting summaries within the same experiment were excluded together. Valid experiments with finite AVERAGE_GIPRCNT and positive COUNT_GIPRCNT received equal weight within condition. The endpoint was Y=100−mean(AVERAGE_GIPRCNT), retained without clipping. Higher values indicate greater growth inhibition. The number of cell divisions during the assay can affect growth-inhibition measures [51]. Y measures neither death rate, target specificity nor clinical efficacy. The auxiliary endpoint was condition-averaged GIPRCNT≤50, reported as a change in threshold attainments per 100 slots. It is distinct from a fitted GI50 concentration.

Strata were weighted by K divided by direction-specific total K. Source directions each received weight one half and reused the same external outcomes. Exchange-side means used weights proportional to stratum weight×R/K. Whole-list contrasts used method minus RMS throughout. Native growth-inhibition units carry no percentage-point success interpretation. Empty exclusive-set means remained undefined with zero contribution. Historical original-list coverage preserved each original member and quota. The complete original functional contrast was reported only if all noncancelling outcome coefficients were observed. Missing outcomes received no imputed values.

We used 10,000 paired entity-cluster draws per resource with seed 20261219. Each draw sampled G entities with replacement from G matched entities. Multiplicities were shared across every dose, line, method and source direction. In each draw, we reranked the original source scores using the resampling multiplicities and recalculated N, the rounded-up quota K and the direction-specific weights. At the cutoff, we included only as many copies of a candidate as the quota allowed. An empty originally supported stratum made the full draw missing, with no replacement draws. All 10,000 bootstrap draws for each resource yielded estimable contrasts. DOSERESP Agreement used a pointwise conditional 95% percentile interval. Its three energy comparisons used a separate Bonferroni simultaneous 95% family. All ONECONC and auxiliary binary intervals were exploratory pointwise 95%. The delete-one-entity range is a sensitivity diagnostic. Intervals condition on these matched entities, source cultures and external measurements and leave laboratory-, era- and new-culture variation unestimated. Supplementary Note 9 and Supplementary Table 11 provide accounting and timing.

### Timing, missingness and software

Historical selection and Agreement results were known before the extensions. We specified the five-score comparison before generating the new scores and joining outcomes. The PRISM and NCI protocols preceded their respective primary outcome joins. The ordinary U–V contrasts and original-list coverage summaries followed outcome inspection. Supplementary Notes 4 and 9 and Supplementary Table 9 describe these stages and the corrections.

Missing scores and outcomes were represented explicitly. Primary candidate denominators were preserved, and methods with incomplete common support were excluded from full-policy comparison. Negative U values were retained. No outcome-derived imputation was used. Secondary methods were evaluated only on their separately declared support populations. Sample-size selection followed available supported units, without a prospective power calculation. Computational selection was deterministic given the specified seeds and inputs. We calculated the new scores before linking them to evaluation outcomes. Only this calculation was blinded to those outcomes.

We checked arithmetic against derived tables and regenerated the figures. These checks did not independently reproduce the raw-data analyses or the bootstrap draws. Software versions and execution details accompany the code.

### AI-assisted work

OpenAI Codex (GPT-6) assisted with literature retrieval, scientific framing, manuscript drafting and editing, historical analysis code, execution of specified post hoc analyses, figure plotting, code-generated vector schematics, layout and consistency checks against source tables. The figures use plotted data and code-generated vector elements; no generative image-model assets were used. The authors are responsible for the final content and for checking all scientific claims and citations.

## Data availability

Original sciPlex3 and OP3 data are identified by GSE139944 and GSE279945. Tahoe source access is described in the original publication [2]. PRISM viability measurements came from the official Repurposing 19Q4 secondary-screen release [26]. Aggregate figure source tables, shareable supplementary tables and source descriptions accompany the supplementary materials. Raw PRISM and NCI measurements are accessed through their original providers and are excluded from the accompanying materials. NCI data dictionaries and structure records identify the October 2026 release [27, 50]. Aggregate NCI-derived results carry source attribution and the official NCI reuse notice. Reconstructing some panels requires individual candidate, well or experiment records beyond the shared tables. Supplementary Note 8 describes which figures require these records.

## Code availability

The accompanying code includes plotting scripts, derived-table checks, formula tests and selected original analysis scripts. The aggregate data support regeneration of Extended Data Figs. 2–6. The main figures and Extended Data Figs. 1 and 7 also require individual records (Supplementary Note 8). The standalone fixed-list checker (NM2_FIXED_LIST_CHECKER_V1.zip) accepts selected identities, strata, decision units, outcomes and equal within-stratum item weights. It checks quotas, duplicate keys, weights and shared outcomes, identifies shared and exclusive members, and reports identifiable means and contrasts. Missing shared outcomes can cancel from a contrast while leaving absolute means unidentified. Missing exclusive outcomes leave the net contrast unidentified. A synthetic example, expected output, field dictionary and tests accompany the checker. It does not process cells, rescore candidates, optimize lists or perform statistical inference. Repeating the full analyses requires the original datasets and computational environment.

## Acknowledgements and funding

Haojun Zhang received funding from the National Natural Science Foundation of China, grant 82374226. The funder had no role in study design, data collection and analysis, the decision to publish or preparation of the manuscript.

## Author contributions

Li Jiang contributed methodology, formal analysis, visualization and original drafting. Yiwen Zhang contributed data analysis and visualization. Meihua Yan contributed conceptualization, formal analysis and methodology. Jiahong Pang contributed validation and visualization. Hui Li contributed resources and data curation. Xi’ai Wu contributed software. Xin Li contributed visualization. Haojun Zhang contributed conceptualization, supervision, funding acquisition, review and editing. Li Jiang, Yiwen Zhang and Meihua Yan contributed equally.

## Ethics and secondary use

This study reanalyzed existing source datasets under their applicable access and reuse terms. No new participant recruitment or intervention was undertaken.

## Supplementary Information

How perturbation response scores shape follow-up selection in single-cell chemical screens

### Supplementary Note 1. Interpreting the measurements

The five primary scores summarize different statistical constructs. RMS is the root mean square of the mean treatment-minus-control vector. Agreement is the median of ten Spearman correlations, each calculated between two half-sample treatment-minus-vehicle response vectors. Ordinary energy U estimates a distance-based two-sample quantity after removing self-pair terms. Squared energy U removes sample-variance terms from squared mean displacement. Ordinary energy V includes zero diagonal pairs and has a finite-sample offset under exchangeability. Negative U values were retained. Squared Euclidean V is a separate mathematical reference, equal to 2p × RMS² on identical inputs. Matched-input calculations and the simulation under exchangeable cell labels are supplied with Extended Data Fig. 7.

The two U methods had highly similar observed rankings, with 890 shared sciPlex3 selections among 908 slots and identical primary OP3 and Tahoe lists. These empirical relationships depend on the eligible candidates and representation. Numerical identity, rank correlation, selected-set overlap and uncertainty of outcome contrasts answer different questions. Supplementary Table 2 retains both exact correlations and candidate-list summaries.

The RMS and Agreement scores use full historical source pools. Distance methods use common deterministic arms capped at 256 cells and ten draws when capped. The identity check enforces matched inputs separately. This distinction affects the scope of comparisons with formula-level implementations of statistics used by scPerturb and Pertpy.

### Supplementary Note 2. What the evaluation outcomes establish

Thresholded transcriptional success means that split-half reliability in the evaluation sample strictly exceeds its support-matched conditional vehicle threshold. Its null uses 399 fixed-arm trials, each with ten partitions. Continuous reliability preserves the same outcome without thresholding. Source–evaluation profile correlation measures concordance of the response direction across samples while sharing source information with scoring. Coupling sensitivities center shared components or use disjoint source cells and alternate features, with supported cohorts reported in Supplementary Table 5.

sciPlex3 evaluates two reciprocal culture directions across 12 line–dose strata, yielding 24 line–dose–direction strata. Its 908 selected slots represent dependent counterfactual decisions across 2,243 paired conditions. OP3 and Tahoe rank physical wells after equal-background aggregation and evaluate the selected wells in four and 50 backgrounds. Their 108 and 850 outcome measurements retain within-well dependence. The random reference is an analytic expectation. The constrained oracle uses known outcomes under the same quota structure. It estimates observable headroom in this experiment. With the original features, RMS yielded 719 detections. Source-only ranking gave 720, the denominator-matched reference used here. Agreement yielded 773 in both versions.

Compound-cluster intervals retain repeated doses, contexts and directions and rerank the recorded source scores in every draw. The resampling conditions on observed experiments, cells, features and thresholds. It leaves culture-, donor-, plate- and laboratory-level variation unestimated. Fixed-list tests and reranking intervals use different conditional hypotheses. For sciPlex3 Agreement versus RMS, the source-only fixed-list exact compound-cluster sign-flip test gave two-sided P = 0.076. Its conditional null assumes independent, sign-symmetric compound net contributions. The historical-feature counterpart gave P = 0.085. A separate historical trained-model comparison of 774 versus 719 detections gave P = 0.076 (unrounded 0.07593772978859563) and is not a direct-score comparison.

The corresponding unrounded source-only and historical direct-score values are 0.07614775054956313 and 0.08515218944298195. The fixed-list tests use the corresponding membership for each scoring version. Each exact two-sided test keeps candidate membership fixed and is post hoc. The compound-cluster bootstrap is a different conditional procedure that reranks and reselects candidates in each draw.

### Supplementary Note 3. Physical controls and incomplete support

OP3 contributes 16 vehicle wells and 64 possible well–background units. Fifty-six units support the five core scores. All five have median empirical percentiles strictly above 0.95 in 42 supported units, with at least one exceeding context in 15 wells. Each query well was excluded from its reference and null. Twenty observed draws and 399 remaining-pool null draws describe conditional separation at matched support. Several dependent contexts belong to the same physical well.

sciPlex3 contributes 96 vehicle wells forming 48 same-plate pairs. At 16 cells per arm, each score exceeds its conditional permutation threshold in three pairs and the joint count is one. At 32 and 48 cells per arm, support decreases to 47 and 46 pairs, with joint exceedance counts of zero and one. The deeper analyses extended the original execution scope and are exploratory. These procedures retain different reference and null structures, so their proportions carry separate interpretations.

The author hash-quality filter excludes 2,490 of 15,494 relevant sciPlex3 vehicle cells. In MCF7 replicate 2 plate48, one arm decreases from 242 to 21 cells. In A549 replicate 2 plate40, one arm decreases from 96 to 37. Missingness can depend on unobserved properties. The available checkpoint defines the retained population and supports explicit attrition accounting. Supplementary Table 3 includes raw arm sizes, support and per-method results. The biological and technical causes of the OP3 diagnostic remain unresolved.

### Supplementary Note 4. Corrections, result exposure and historical scope

Several corrections preceded the reported comparisons. OP3 source expression was reconstructed from the integer raw count layer with full-library normalization and pure-DMSO controls. Earlier interpretations of a processed layer and mixed control populations produced legacy results with different populations. Main candidate selection uses the corrected 135-well population. The earlier 141-compound mixed-control continuous cohort is excluded from the current comparison cohort.

The evaluation null originally changed pseudo-treatment and reference memberships during repeated splits. The corrected computation holds the parent arms fixed for both observed and null statistics. Tahoe also changed its recorded deterministic null key. The effects of these two changes on earlier thresholds remain combined. We traced reported values to derived tables and checked selected calculations. Complete independent raw-data and bootstrap reexecution was outside its scope.

With the original features, Agreement exceeded RMS by 54 detections (773 versus 719, +5.95 percentage points). With source-only scoring, the difference was 53 (773 versus 720, +5.84 percentage points). The earlier trained policies used different models and are excluded from these direct-score comparisons.

The source-only sensitivity followed historical outcome exposure. The focused score protocol preceded new full-cohort score generation and joins while historical results remained known. PRISM followed a protocol specified before matching outcomes, with a known MCF7 TAK-901/S2718 exposure. The direct ordinary U–V contrast was examined after results were visible. Supplementary Table 9 records the chronology. These timings support transparent retrospective interpretation.

Details of the computational environment and dates of the successive analyses accompany the reproduction instructions.

### Supplementary Note 5. PRISM measurements, mapping and sensitivity

Primary mapping (A) requires full standard InChIKey identity and complete source support, yielding 114 compound–line pairs from 60 entities. A549 and MCF7 each contain 57 pairs and share 54 entities. Including parent-only matches (B) yields 127 pairs and 67 entities. The phenotypic outcome is negative eight-dose secondary-screen AUC, retained without clipping. The source assay measures transcription at 24 hours over four doses and two culture directions, while PRISM measures viability at 120 hours. The secondary-screen compounds passed an earlier activity selection.

Source percentiles are computed within the full line–dose–direction source cohort and averaged over eight dependent slots. The PRISM evaluation uses entity-cluster bootstrap draws, preserving shared compounds across lines. The primary pooled summary is an equal-line mean of within-line Spearman correlations. Four score-versus-RMS differences receive simultaneous intervals. Top-20% policies select 12 of 57 candidates per line. All five scores have positive observed outcome uplift relative to random expectation. Comparative differences remain uncertain and candidate changes are small.

Supplementary Table 7 provides primary associations, paired contrasts, budget performance and the mapping, median aggregation, source-direction, redo, known-exposure, leave-one-entity-out and partial-association sensitivities. The original redo and earlier curves are versions of the same assay. The median-aggregation sensitivity in Supplementary Table 7h uses the broader supported A+B cohort, with 64 A549 and 63 MCF7 pairs. Extended Data Fig. 2c displays the population A sensitivity subset, with 57 pairs per line. These results differ in aggregation and cohort composition. Each table and display identifies its cohort. Viability inhibition supports functional relevance within this selected cohort. General potency, target engagement and therapeutic utility require measurements for those specific objectives.

### Supplementary Note 6. Supplementary tables and source-data use

The shareable parts of the numbered tables are supplied as UTF-8 tab-separated files. Each supplied part is a complete machine-readable table with its own headers.

SUPPLEMENTARY_TABLE_INDEX.tsv records dimensions and origins. These files preserve native precision. Percentages and percentage points are presentation transformations of source fractions. CI names containing conditional or ci95 refer to pointwise intervals unless the simultaneous family is explicitly named.

Supplementary Table 1 describes study units, support and source/evaluation relationships. Supplementary Table 2 provides ranking relationships, top-20% changes and matched-input identity checks. Supplementary Table 3 provides both physical-control designs and depth support.

Supplementary Table 4 provides main budget estimates, contrasts, replacements, curves and full-candidate associations. Supplementary Table 5 provides secondary endpoint, coupling and source-cell stability results. Supplementary Table 6 records endpoint and restricted secondary-method support.

Supplementary Table 7 provides PRISM results and sensitivities. Supplementary Table 8 records the exploratory ordinary U–V comparisons and replacement sets. Supplementary Table 9 records analysis timing and exposure. Supplementary Table 10 gives six evidence-linked practical questions, matching Table 1. Supplementary Table 11a–e provides NCI support and aligned overlap, exchanges, continuous and auxiliary binary outcomes, source scenarios and influence, and historical coverage with unknown complete contrasts.

PANEL_SOURCE_MAP.tsv links each panel to its inputs and indicates which files can be shared. Unsupported units and undefined exclusive-set means remain explicit. Supplementary Note 8 lists the exceptions to data sharing.

### Supplementary Note 7. Practical evaluation of response scores

The six questions in Supplementary Table 10 address the budget unit, reference score, actual exchanges, target endpoint, physical controls and functional-outcome coverage. Each row gives observed evidence, an executable reporting recommendation and an interpretation limit. They match Table 1. Prospective evaluation in new experiments can assess their performance in a specified decision workflow.

### Supplementary Note 8. Reproduction and access

The local workflow regenerates all eleven figures. The shareable aggregate workflow regenerates Extended Data Figs. 2–6. Figures 1–4 and Extended Data Figs. 1 and 7 are supplied in full as editable artwork. Rebuilding them also requires local candidate, well or assay records. Supplementary Tables 2c, 3a and 3b remain local. The selected original scripts document algorithms and require external inputs. Arithmetic checks on derived values and targeted checks of implementation do not amount to independent reanalysis of raw data or repetition of historical resampling.

Online Methods and DATA_ORIGINS.tsv identify the original publications and data providers. Raw PRISM and NCI measurements are excluded. Consult the original providers for access and reuse conditions.

### Supplementary Table 10. Evidence-linked practical questions

#### What consumes the budget?

908 sciPlex3 directional slots; 27 OP3 wells. Define candidate, decision unit, cost and per-stratum quota. Background measurements are not independent slots.

#### What is the reference?

V and RMS share 854/908 slots. Include a simple reference; give inputs, overlap and the relevant effect. Correlation does not determine exchanged outcomes.

#### What actually changes?

OP3 incoming: 22/24 detected; displaced: 24/24. Report shared, incoming and displaced counts, means and whole-list difference. Exclusive sets have no natural one-to-one pairing.

#### Which endpoint matters?

Detection gains do not identify functional gains. Define the target, direction, threshold and uncertainty family. Shared statistical constructs constrain generalization.

#### What do physical controls test?

OP3 holdout and sciPlex3 paired wells use different nulls. Retain physical identities, reference pools and supported denominators. Design-specific rates cannot be subtracted from treatment yields.

#### Are functional outcomes covered?

Original DOSERESP exchanges cover 177/564 entries. Separate matched reselection from fixed original lists; disclose missing outcomes. Unobserved exclusive outcomes leave the full difference unidentified.

### Supplementary Note 9. NCI functional outcomes and coverage

The classic October 2026 DOSERESP and ONECONC releases were matched by exact full standard InChIKey, target line and actual molar dose. The protocol restricted functional evaluation to exact-identity, single-fragment structures with defined potential stereochemistry and common score support. Official source dictionaries, NSC provenance, actual-concentration coding, duplicate-experiment rules and endpoint aggregation are specified in Methods. The growth outcome is native Y=100−condition-averaged GIPRCNT, without clipping. Positive method-minus-RMS differences mean stronger growth inhibition for that task. Auxiliary threshold attainment uses averaged GIPRCNT≤50 and remains exploratory.

After five-method, two-direction common support, DOSERESP contains 49 structures, 564 conditions, 2,370 valid condition×EXPID summaries and 230 distinct EXPIDs. Three lines, four doses and two dependent source directions define 24 strata. Each direction supplies 118 slots. Agreement adds and removes 90 slots, involving 37 structures. The 180 signed exchange records refer to 138 unique external conditions. Seven conditions cancel across source directions, leaving 131 nonzero merged coefficients. The largest entity contributes 6.67% of gross absolute exchange weight before cancellation. The pooled added and removed means use stratum weight×R/K, normalized over exchange weight. The displayed means are 47.62 and 42.53. The full-precision gap rounds to +5.08. Multiplication by 90/236 gives +1.94. Subtraction after display rounding changes the last digit. Native-precision values accompany the tables.

The equally weighted multidose source scenarios contribute +4.76 and −0.88. Delete-one-entity estimates range from +0.95 to +2.66 without a sign change. That deletion diagnostic leaves the opposite source-scenario signs unchanged as a scientific limitation. The exploratory ONECONC task has 37 structures, 107 conditions, 121 valid condition×EXPID summaries and 15 EXPIDs. It supplies six strata and 22 slots per direction. Agreement exchanges 17/44 slots across 20 entities. Added and removed means are 79.40 and 90.74. The entire-list contrast is −4.38, with a pointwise interval of −16.24 to +4.58. Its delete-one range is −9.06 to −2.48.

Aligned resource overlap uses the same common-support filtering on both resources. At 10 μM, let O be the ONECONC entity×line set, D10 the DOSERESP 10 μM set and Dany all DOSERESP doses projected to entity×line. Their sizes are 107, 142 and 143. The intersection O∩D10 has 90 entries. Both O−D10 and O−Dany have 17. Before common-support filtering, O has 108 entries, D10 has 143, and their intersection has 91, again leaving 17. Both resources lose the same MCF7 condition, identified in the local correction keys, through incomplete source-score support. The previous reporting summary calculated overlap from the broader condition-outcome table while cohort sizes came from common-support selection. This reporting-scope mismatch changes no locked member, effect or interval. The final text uses 107/90/17. There are 32 shared structures and five ONECONC-only structures. EXPID identifiers have no intersection. Reused structures, cell models and source scores preserve dependence despite different experiment identifiers.

Historical coverage preserves original members. Multidose outcomes cover 74 added, 103 removed, 231 shared and 720 neither-selected directional records, totaling 1,128. Every covered external condition appears exactly once in each of the two source scenarios. Exclusive coverage is 177/564 directional entries, involving 38/144 source catalog identifiers. The original 908 slots and the matched task’s 236 slots define different selections. For ONECONC, the original 10 μM scope retains 224 slots and covers 34/122 exclusive entries. Supplementary Table 11e retains known covered-only contributions with denominators and explicitly unknown complete contrasts. These contributions leave unobserved terms unknown. The 37 multidose exchange entities include 32 outside the prior PRISM exchange set and seven outside its exact-identity cohort. These comparisons use different reference sets.

DOSERESP Agreement uses a pointwise conditional interval. Its three energy comparisons use a separate three-comparison Bonferroni family. All ONECONC and binary intervals are exploratory pointwise intervals. The 10,000 entity-cluster draws per resource share entity multiplicities across doses, lines and source scenarios, rerank observed scores and recompute N and ceiling quotas. Empty supported strata make draws missing without replacement. All reported draws were estimable.

We specified the NCI protocol after seeing the sciPlex3 and PRISM findings and an incidental non-target NCI example during source searching. The targeted matched outcomes had not yet been examined. We summarized coverage of the original 10 μM ONECONC lists after evaluating the matched lists. These comparisons are retrospective.

### Supplementary Table 11. NCI matching, functional selection and historical coverage

Tables 11a–e respectively provide support and overlap, stratified exchanges, outcomes and interval families, source scenarios and deletion diagnostics, and historical coverage with unidentified complete contrasts. Native-precision TSV files are listed in SUPPLEMENTARY_TABLE_INDEX.tsv.

### Supplementary Note 10. Fixed-list membership and exchange verification

We matched sciPlex3 selections by compound, cell line, dose and culture direction across 24 strata. Ordinary Euclidean U and V shared 739 of 908 selections per list, with 625 detections among the shared selections. The 169 selections unique to U contributed 115 detections and the 169 unique to V contributed 76, giving totals of 740 and 701, respectively (Supplementary Tables 8a,b). The two U definitions shared 890 of 908 selections. Both implementations (R and Python) calculated the energy statistics on the same cells and aggregated the same draws.

OP3’s two incomplete RMS wells retain 3/4 and 2/4 detections. The former fails the NK-cell background and ranks 23, 27, 26, 27 and 22; the latter fails B-cell and NK-cell backgrounds and ranks 4, 2, 3, 3 and 4, in RMS, Agreement, ordinary U, squared U and V order. All five retain both. The squared-U tie spans ranks 26 and 27, with both inside the quota. Full identifiers and the existing tie scores remain in the local verification table. RMS 10% membership (14 wells) is nested in 20% membership (27 wells), yielding 54/56 and 105/108 detections. These readbacks do not define an outcome-selected subgroup.

Across the five existing 10%, 20%, 30%, 40% and 50% budgets, sciPlex3 V–RMS detection-count differences are −6, −19, −18, −22 and −22; OP3 Agreement–RMS differences are 0, −2, +4, +4 and +10. Each displayed rate difference uses its own quota denominator. The 20% design remains the primary budget. The complete 18-member exploratory secondary energy family uses simultaneous intervals, including sciPlex3 V–RMS response-correlation difference −0.01046 [−0.01823, −0.00241] and continuous-reliability difference −0.00541 [−0.00970, −0.00088]. The two U results and all three screens are retained in the same source table. These secondary readouts share source information or endpoint construction and are not independent functional replication.

The fixed-list checker takes two lists of selected candidates as input. It reports shared, incoming and displaced identities and counts, identifiable whole-list and shared/exclusive means, the signed-sum and exchange contrasts, and numeric direct-minus-exchange and signed-sum-minus-exchange errors. Supported decision-unit labels are well and condition; backgrounds must already be aggregated into the prespecified well outcome. Nonnegative stratum weights sum to one, and item weights are positive and equal within each stratum. It validates the synthetic example, zero swaps, missing shared/exclusive outcomes, invalid keys/quotas/weights/units and continuous outcomes in [−1,0] and outside [0,1], reverse-direction signs and weighted strata. Internal regressions cover four alternatives to RMS in each of the three primary-scope screen comparisons. Public aggregate regression verifies counts and arithmetic only; the candidate-level keys remain local. It provides no confidence intervals or biological conclusions.

---

**Extended Data Figure 1.**
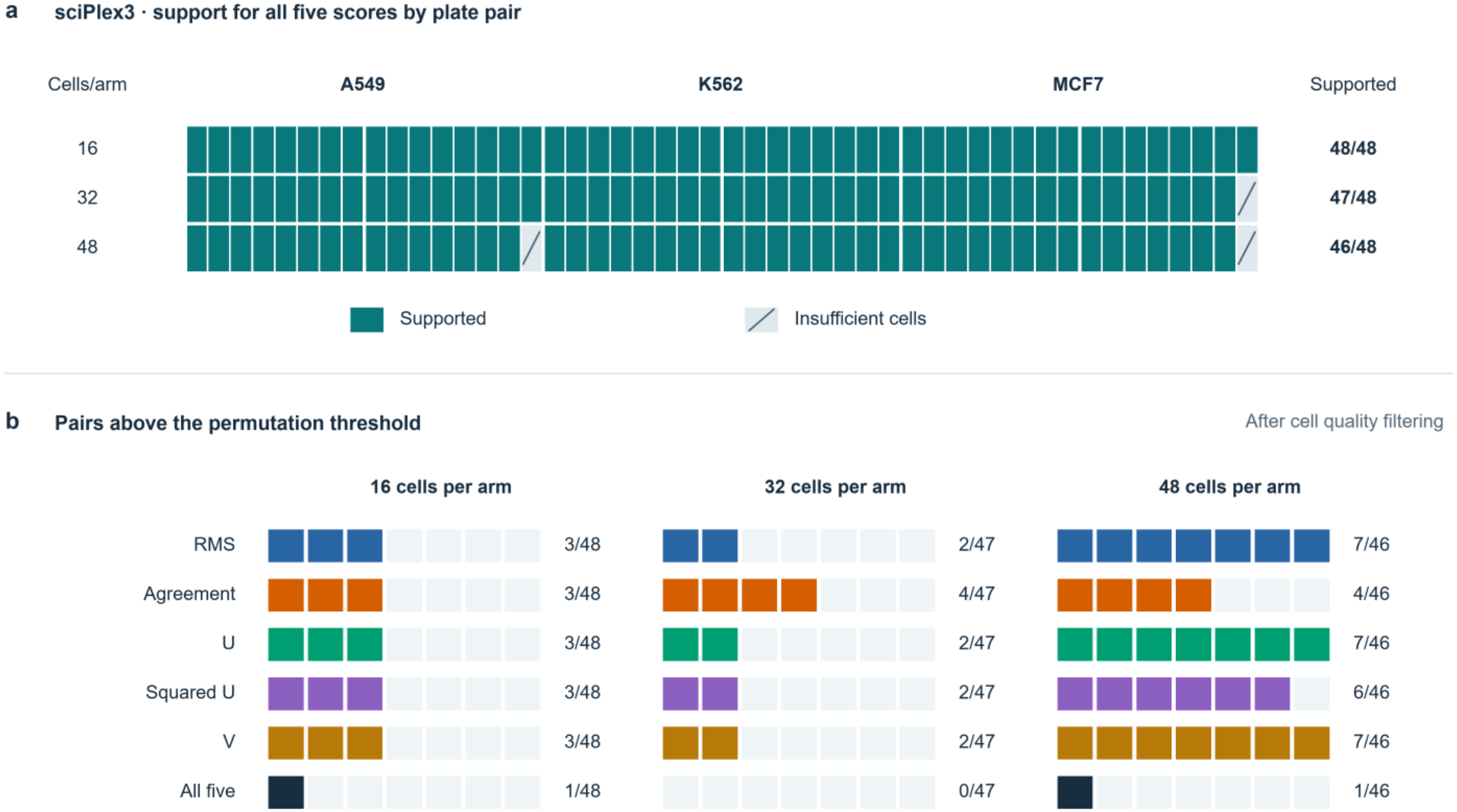
Physical vehicle support and sampling depth in sciPlex3. a, Columns follow Fig. 3d; slashes mark unsupported pairs. At 16, 32 and 48 cells per arm, 48, 47 and 46 same-plate pairs supported all five methods. b, Per-method and joint counts above the type-7 95th conditional label-permutation percentile. Each colored tile marks one exceeding pair. The primary depth is 16 cells per arm; higher-depth analyses are exploratory. Hash-quality filtering removed 2,490 of 15,494 relevant vehicle cells, with marked asymmetry in two wells.

**Extended Data Figure 2.**
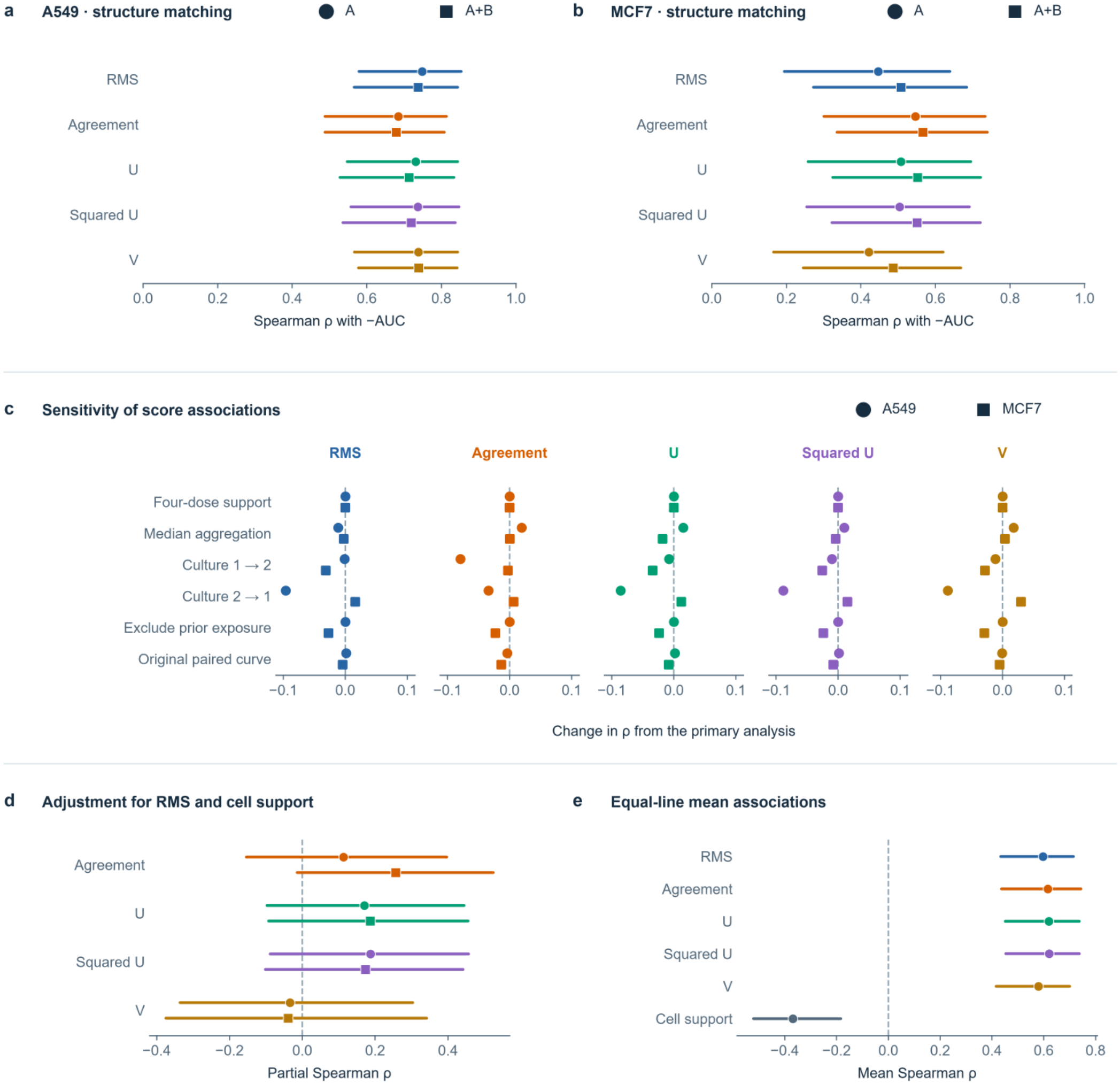
PRISM mapping and aggregation sensitivities. a,b, Per-line Spearman associations with negative AUC under full-structure mapping A and broader mapping A+B, which also permits parent-only matches. Circles mark A and squares A+B; points and lines show correlations and pointwise 95% compound-bootstrap intervals. A comprises 114 pairs and 60 compounds; A+B comprises 127 pairs and 67 compounds. c, Sensitivity estimates for dose support, direction, historical exposure and median aggregation. Circles denote A549 and squares MCF7. The A-only median sensitivity uses 57 pairs per line; Supplementary Table 7h uses broader A+B populations (64 A549 and 63 MCF7 pairs), changing cohort as well as aggregation. d, Per-line partial rank associations adjusted for RMS and cell support with pointwise 95% compound-bootstrap intervals. Score collinearity limits precision. e, Equal-line mean Spearman correlations in population A with pointwise 95% entity-cluster intervals; cell support is the reference.

**Extended Data Figure 3.**
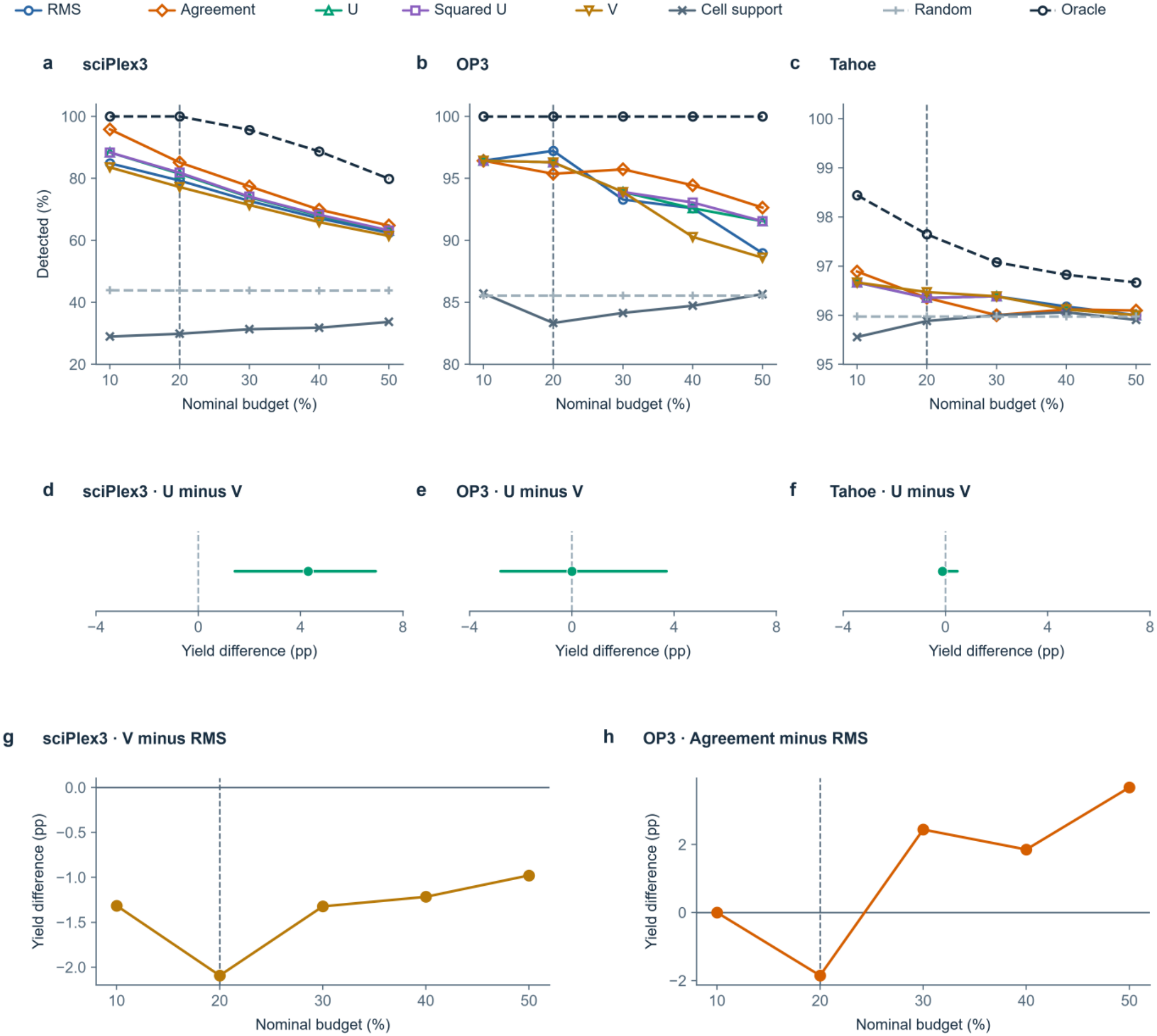
Budget curves and exploratory U-V contrasts. a–c, Yields at 10–50% budgets for five methods, cell-support reference, uniform-random expectation and outcome-informed constrained oracle. Dashed lines mark the original 20% budget; vertical scales differ across screens. d–f, Post hoc ordinary Euclidean U–V contrasts with a separate three-comparison simultaneous 95% family at 20%. g,h, V–RMS sciPlex3 and Agreement–RMS OP3 rate differences at each existing quota using the selected-measurement denominator. The OP3 estimate changes sign across quotas. Nested budgets are dependent sensitivities; no optimal budget was selected. Contrasts are in percentage points.

**Extended Data Figure 4.**
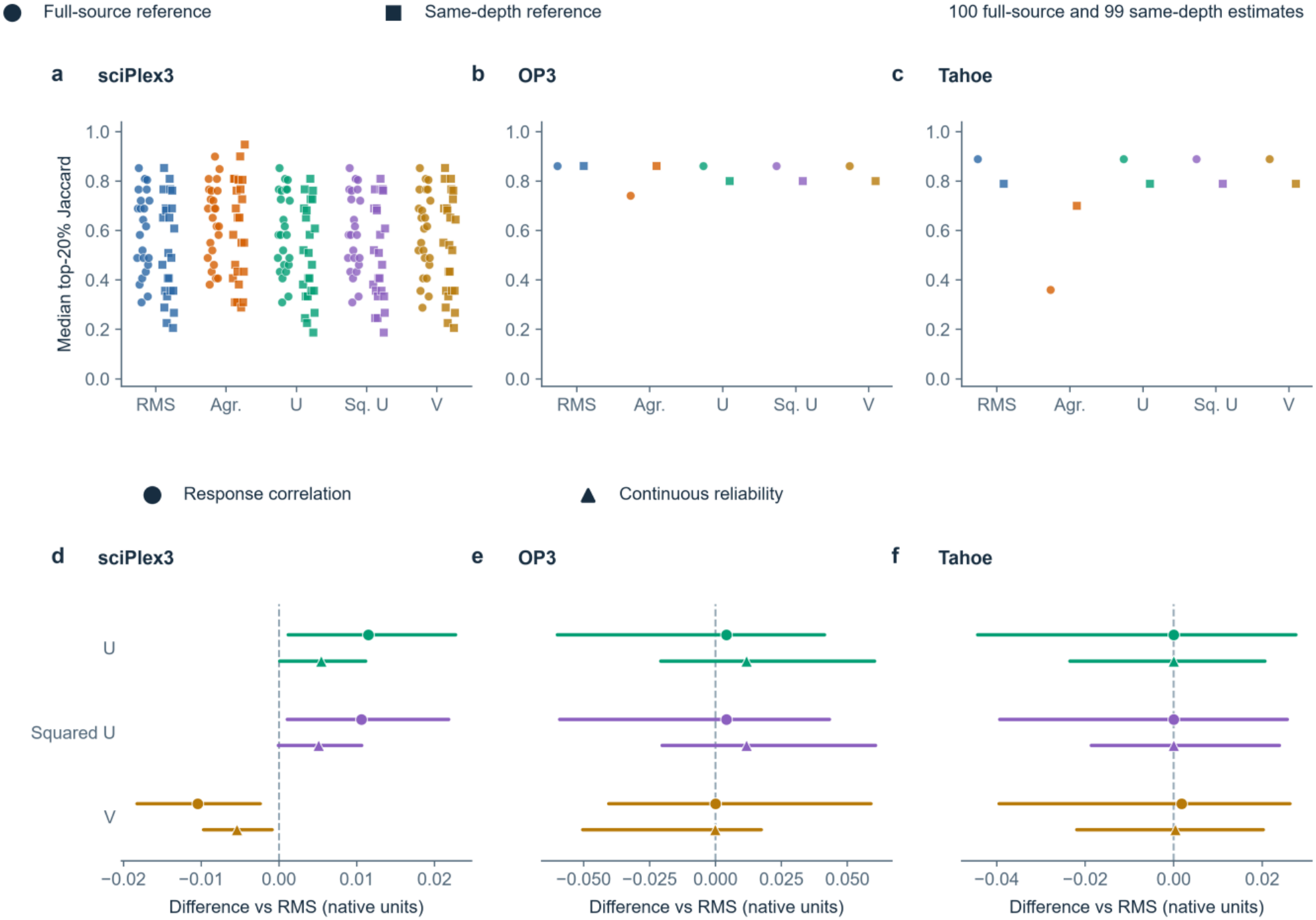
Conditional source-cell stability and secondary endpoints. a–c, Median top-20% Jaccard similarity to full-source (circles) or same-depth (squares) rankings for each method and ranking unit. sciPlex3 has 24 units per method; OP3 and the primary Tahoe direction have one each. Of 100 planned draws per unit, 100 full-source and 99 same-depth comparisons were estimable. d–f, The 18 secondary energy–RMS contrasts across three screens, two endpoints and three energy definitions. Circles show source–evaluation response correlation and triangles continuous evaluation reliability. Lines mark Bonferroni simultaneous 95% intervals; supplementary endpoint matrices show pointwise intervals. Source–evaluation correlation shares source information, and continuous reliability shares the primary detection construct. Reciprocal directions and strata remain dependent.

**Extended Data Figure 5.**
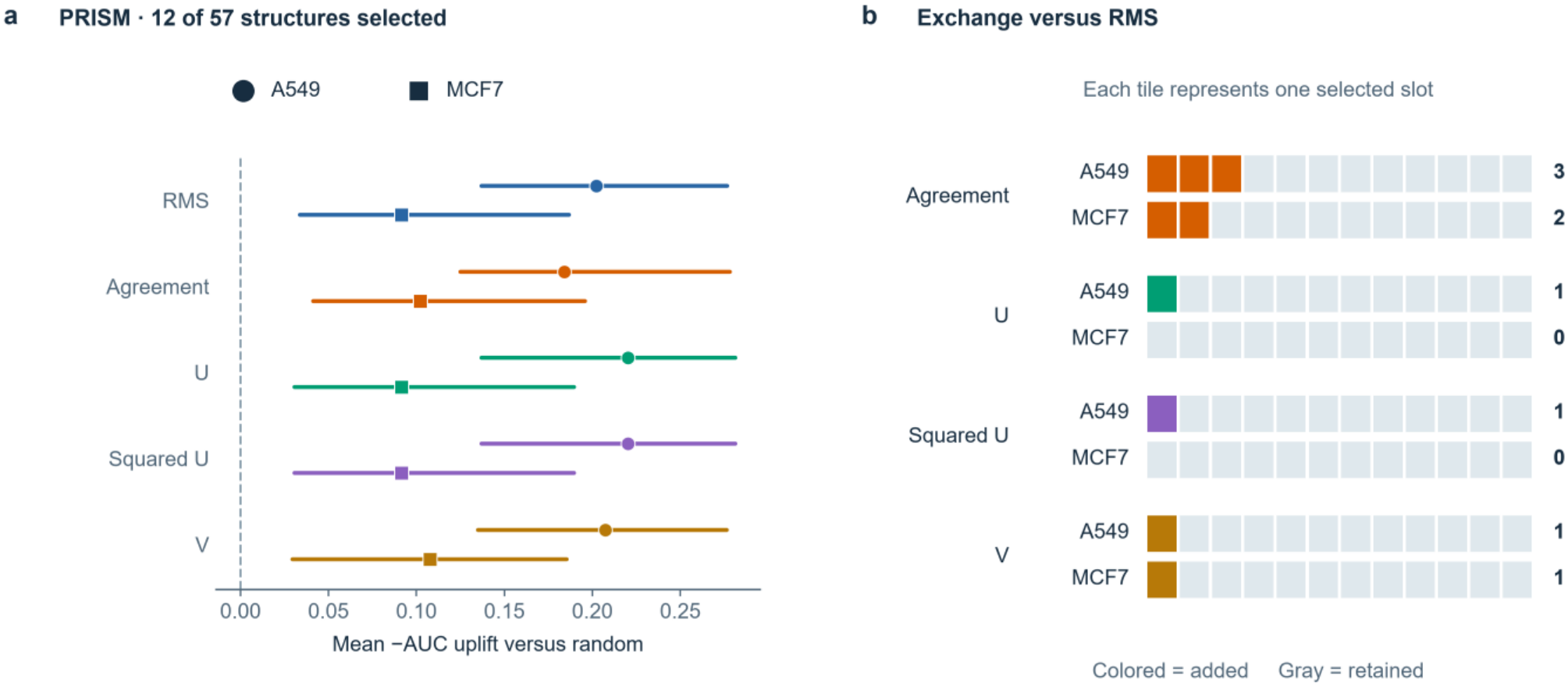
PRISM random-reference uplift and candidate exchange. a, Mean native −AUC uplift over the uniform-random expectation at 12/57 selections per line, with pointwise conditional intervals. Circles mark A549 and squares MCF7. b, Each colored tile marks a candidate added relative to RMS at the same quota; gray tiles mark retained candidates. Removed and added counts are equal. Alternatives exchange zero to three candidates per line. The primary exact-identity cohort contains 114 pairs from 60 structures. Colors match Fig. 4.

**Extended Data Figure 6.**
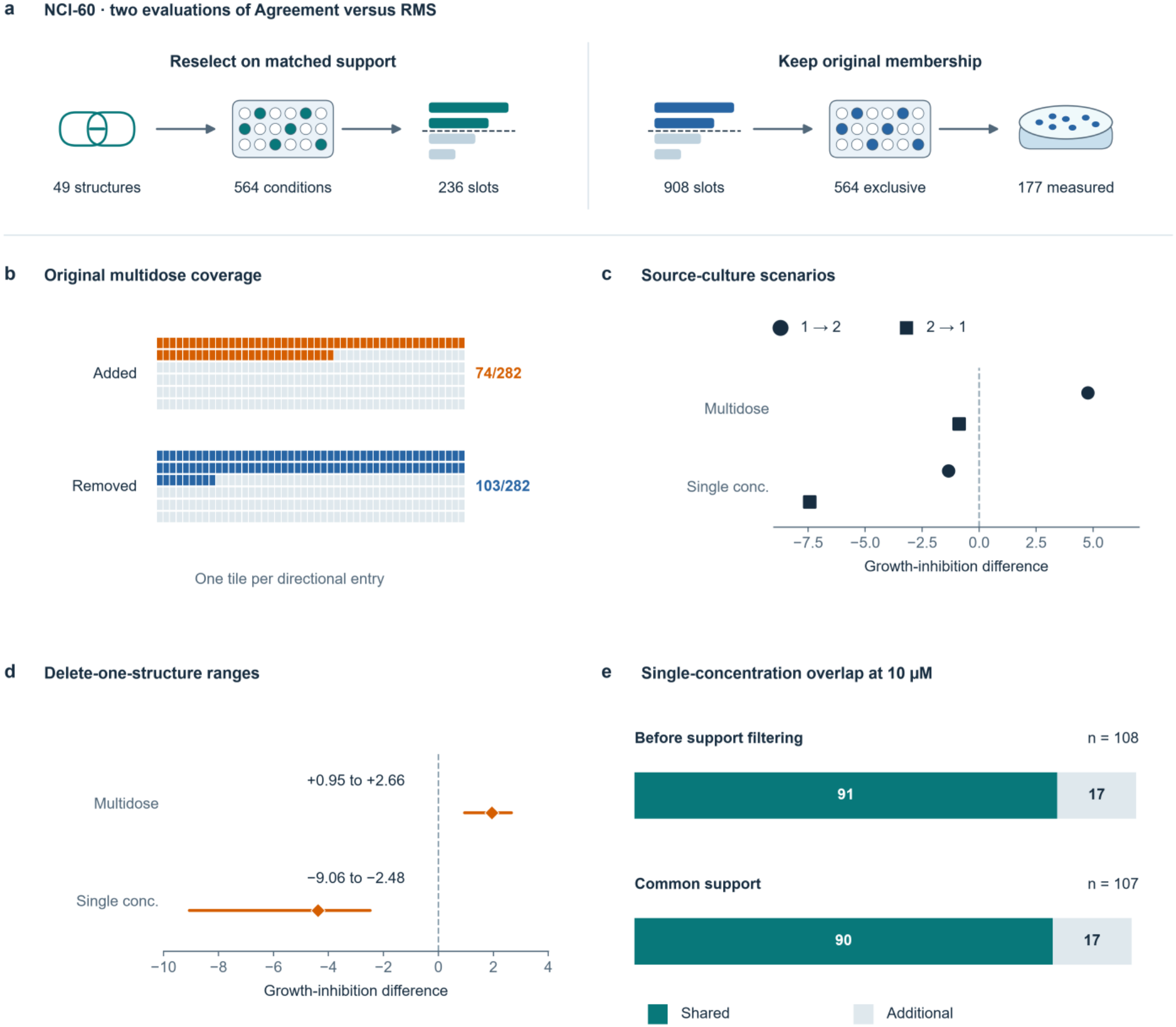
NCI matched reselection, historical coverage and influence. a, Matched common-support reselection uses its own candidate pool and quotas; historical coverage retains the original sciPlex3 lists and leaves their full functional difference unidentified. b, Directional entry coverage for multidose measurements: 74/282 added and 103/282 displaced. c, Whole-list Agreement-minus-RMS estimates by source-culture direction; both reuse external outcomes and are shown without directional intervals. d, Delete-one-entity ranges (+0.95 to +2.66 for multidose; −9.06 to −2.48 for single concentration) and full-data estimates. These ranges do not quantify sampling uncertainty. e, Common-support single-concentration set: 107 conditions, 90 shared and 17 additional entity–line pairs. One shared MCF7 condition lacked complete score support. Counts deduplicate dose, aliases and source directions; structures, lines and scores remain dependent.

**Extended Data Figure 7.**
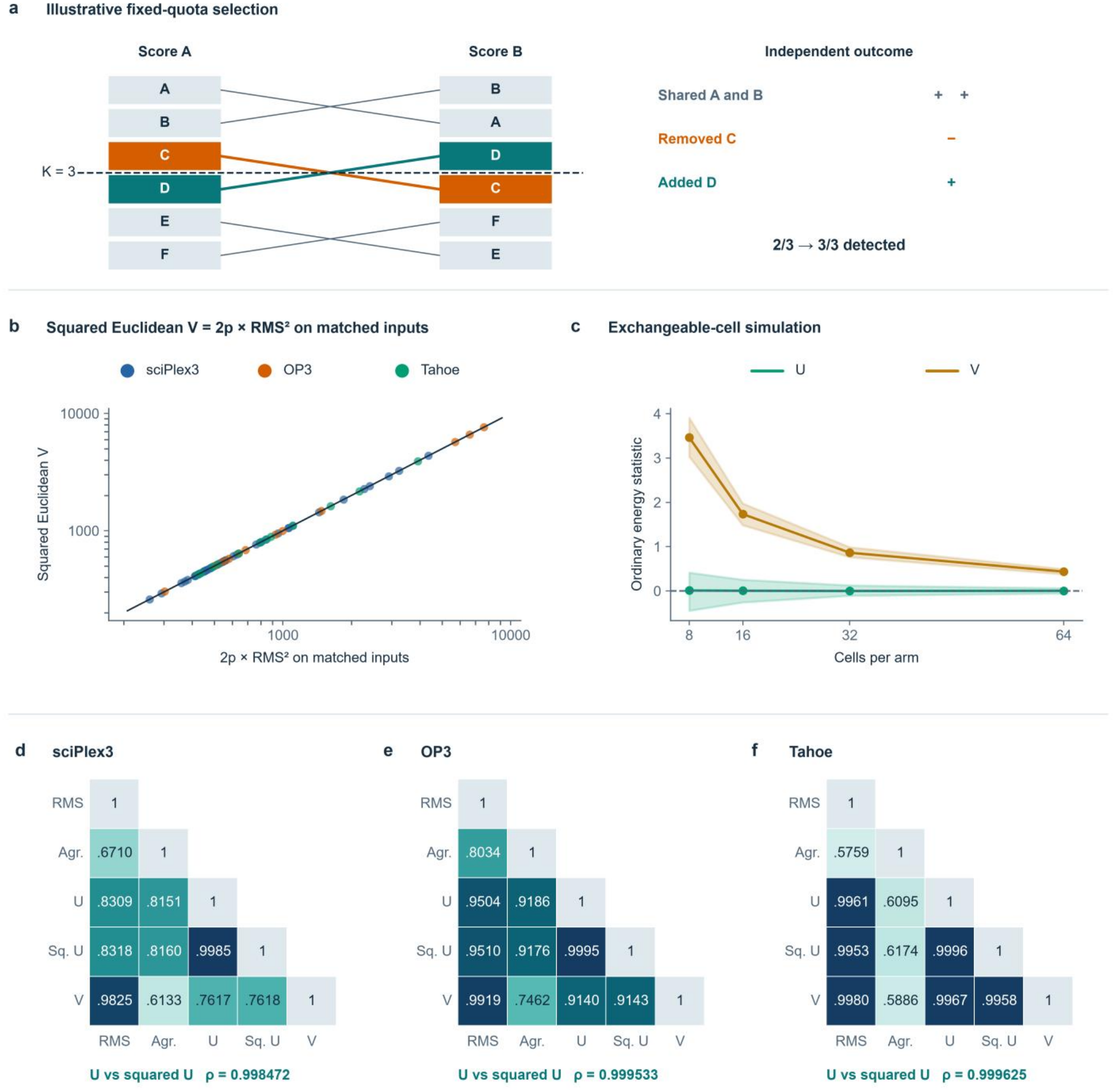
Statistical definitions, matched inputs and ranking relationships. a, Illustrative exchange of one candidate at a quota of three; hypothetical outcomes change yield from two to three successes. This panel contains no observed screening data. b, Matched-input checks for 72 candidate–context records compare squared Euclidean V with 2p × RMS², where p is the feature count. The diagonal is the known identity. c, Simulation under exchangeable cell labels (160 simulated pairs per support depth and method); lines show mean ordinary Euclidean energy scores and shading the 2.5th–97.5th percentiles. d–f, Pairwise Spearman correlations for five scores in sciPlex3, OP3 and Tahoe. Matrix entries are rounded to four decimals. The correlations between the ordinary and squared Euclidean U statistics were 0.998472, 0.999533 and 0.999625 in sciPlex3, OP3 and Tahoe, respectively. Diagonal cells equal one; aggregation is screen-specific.

