## Supplementary tables, data and code for "How perturbation response scores shape follow-up selection in single-cell chemical screens": SHARING_SCOPE.md

# NM2 V3.2.7 supplementary tables, source data and code

How perturbation response scores shape follow-up selection in single-cell chemical screens

Individual source files for candidates, experimental units and external measurements are withheld. Supplementary Tables 2c, 3a and 3b are local only. The shared Table 7k and its source omit entity identifiers. The original selection lists cannot be reconstructed from the aggregate files. The figures display derived observations and do not license reuse of third-party raw data. See 06_REPRODUCIBILITY/DATA_ORIGINS.tsv for source versions, including National Cancer Institute Developmental Therapeutics Program attribution and the NCI reuse notice.
