## Supplementary tables, data and code for "How perturbation response scores shape follow-up selection in single-cell chemical screens": check_aggregate_results.py

```
"""Check supplied aggregate results without raw data or resampling."""
from pathlib import Path
import argparse,json,sys
import numpy as np
import pandas as pd
parser=argparse.ArgumentParser()
parser.add_argument('--package',type=Path,default=Path(__file__).resolve().parents[2])
parser.add_argument('--output',type=Path,required=True)
args=parser.parse_args()
root=args.package; rows=[]
def read(name): return pd.read_csv(root/'05_SOURCE_DATA'/name,sep='\t')
def check(name,condition,detail=''):
 rows.append(dict(check=name,status='PASS' if bool(condition) else 'FAIL',detail=str(detail)))
def close(x,y): return np.allclose(x,y,rtol=1e-10,atol=1e-10,equal_nan=True)
ag=read('NCI_aggregate.tsv');ci=read('NCI_intervals.tsv');di=read('NCI_directions.tsv')
strata=pd.read_csv(root/'04_SUPPLEMENTARY/Supplementary_Table_11b_NCI_Exchanges.tsv',sep='\t')
check('aggregate key uniqueness',not ag.duplicated(['resource','method']).any())
check('interval key uniqueness',not ci.duplicated(['resource','method','endpoint']).any())
for row in ag.itertuples():
 key=row.resource+' '+row.method
 check('native list subtraction '+key,close(row.selected_mean_Y-row.RMS_mean_Y,row.delta_Y))
 check('binary list subtraction '+key,close(row.selected_mean_binary-row.RMS_mean_binary,row.delta_binary))
 check('signed record weight '+key,close(row.nominal_exchange_weight,row.swapping_records/2/row.slots_both_directions))
 check('native exchange identity '+key,close(row.nominal_exchange_weight*(row.added_exchange_mean_Y-row.removed_exchange_mean_Y),row.delta_Y))
 check('binary exchange identity '+key,close(row.nominal_exchange_weight*(row.added_exchange_mean_binary-row.removed_exchange_mean_binary),row.delta_binary))
 z=strata[strata.resource.eq(row.resource)&strata.method.eq(row.method)]
 check('stratum weights '+key,close(z.weight.sum(),1))
 check('stratum direct subtraction '+key,close(z.selected_mean_Y-z.RMS_mean_Y,z.direct_delta_Y))
 expected=np.where(z.R.eq(0),0,z.R/z.K*(z.added_mean_Y-z.removed_mean_Y))
 check('stratum replacement identity '+key,close(expected,z.delta_Y))
 check('stratum aggregate '+key,close((z.weight*z.delta_Y).sum(),row.delta_Y))
 check('slot count '+key,close(z.K.sum(),row.slots_both_directions))
 check('exchange count '+key,close(z.R.sum()*2,row.swapping_records))
 for dim,zz in di[di.resource.eq(row.resource)&di.method.eq(row.method)].groupby('dimension'):
  check('dimension decomposition '+key+' '+dim,close(zz.aggregate_contribution_Y.sum(),row.delta_Y) and close(zz.weight.sum(),1))
for row in ci.itertuples():
 key=row.resource+' '+row.method+' '+row.endpoint
 simultaneous=row.resource=='DOSERESP' and row.method!='M2' and row.endpoint=='Y'
 check('inference family '+key,row.interval_type==('Bonferroni_family_three' if simultaneous else 'pointwise_95'))
 check('recorded draws '+key,row.draws_requested==row.estimable_draws==10000 and row.empty_draws==row.otherwise_invalid_draws==0)
 check('ordered interval '+key,row.lower<=row.upper)
ov=read('NCI_support_overlap.tsv')
for stage in ['locked_common_support','pre_common_support_outcomes']:
 z=ov[ov.record_type.eq(stage)].set_index('stage')['count']
 check('aligned set subtraction '+stage,z.O-z.O_intersection_D10==z.O_minus_D10 and z.O_minus_Dany<=z.O_minus_D10)
 check('structure partition '+stage,z.shared_structures+z.ONECONC_only_structures==37)
h=read('NCI_historical_coverage.tsv')
check('unknown complete historical contrasts',h.complete_delta_Y.isna().all() and not h.complete_net_difference_identifiable.astype(str).str.lower().eq('true').any())
check('coverage addition',close(h.added_covered+h.removed_covered,h.exclusive_covered))
y=read('Fig4b_fixed_budget.tsv');rp=read('Fig4d_replacements.tsv')
for (dataset,method),z in rp.groupby(['dataset','method']):
 z=z.set_index('membership');b={'sciPlex3':1,'OP3':4,'Tahoe':50}[dataset];base=y[y.dataset.eq(dataset)].set_index('method')
 check('transcriptional exchange '+dataset+' '+method,close((z.loc['Added','E1_sum']-z.loc['Removed','E1_sum'])*b,base.loc[method,'successes']-base.loc['M1','successes']))
pr=read('Fig3d_PRISM_budget.tsv')
check('PRISM native sign',close(pr.mean_Y,-pr.mean_AUC))
args.output.mkdir(parents=True,exist_ok=True)
pd.DataFrame(rows).to_csv(args.output/'CHECK_DETAILS.tsv',sep='\t',index=False)
summary=dict(status='PASS' if all(x['status']=='PASS' for x in rows) else 'FAIL',checks=len(rows),failures=[x for x in rows if x['status']=='FAIL'],scope='supplied aggregate arithmetic and frozen interval metadata; no raw analysis or resampling')
(args.output/'CHECK_SUMMARY.json').write_text(json.dumps(summary,indent=2),encoding='utf-8')
print(json.dumps(summary));sys.exit(summary['status']!='PASS')
```
