## Supplementary tables, data and code for "How perturbation response scores shape follow-up selection in single-cell chemical screens": ENVIRONMENT.md

# Rendering and verification

Windows, Python 3.12.8, installed Arial regular and bold fonts, Microsoft Word desktop for Office Math layout and export. Use a writable TEMP directory outside the package. Arial files are not distributed.

- numpy 2.5.5
- pandas 3.1.2
- matplotlib 3.11.2
- PyMuPDF 2.2
- Pillow 13.0.0
- python-docx 1.2.0
- lxml 6.2.1

Read-only source verification used replication-structure-bioc:20261115, image sha256:4a429a7919201234e7571ae3ced36db7af5f30878ffc461bba582a7417f3ceb0. See METHODS_ENVIRONMENT_AND_CHRONOLOGY.md for the historical analyses.
