## Supplementary tables, data and code for "How perturbation response scores shape follow-up selection in single-cell chemical screens": exchange_audit.py

```
"""Audit two fixed equal-quota selections. Arithmetic only; no inference."""
import argparse,csv,json,math
from pathlib import Path

def load(path):
 rows=list(csv.DictReader(Path(path).open(encoding='utf-8-sig',newline=''),delimiter='\t'))
 if not rows:raise ValueError('empty input')
 return rows

def number(x,missing=False):
 if missing and (x is None or str(x).strip().lower() in {'','na','nan','null','none'}):return None
 v=float(x)
 if not math.isfinite(v):raise ValueError('nonfinite numeric input')
 return v

def keyed(rows):
 out={}
 for r in rows:
  key=(r['stratum'],r['candidate'])
  if not all(str(v).strip() for v in key) or not r['decision_unit'].strip():raise ValueError('empty identity or decision unit')
  if key in out:raise ValueError('duplicate key: '+repr(key))
  if r['decision_unit'] not in {'well','condition'}:raise ValueError('unsupported decision unit: use well or condition; preaggregate backgrounds')
  w=number(r['weight'])
  if w<=0:raise ValueError('item weights must be positive')
  out[key]=dict(unit=r['decision_unit'],outcome=number(r['outcome'],True),weight=w)
 return out

def audit(reference,alternative,stratum_weights):
 b,a=keyed(reference),keyed(alternative);weights={}
 for row in stratum_weights:
  h=row['stratum'];w=number(row['weight'])
  if not h.strip() or h in weights or w<0:raise ValueError('empty/duplicate stratum or negative stratum weight')
  weights[h]=w
 if not math.isclose(math.fsum(weights.values()),1,rel_tol=0,abs_tol=1e-12):raise ValueError('stratum weights must sum to one')
 if {k[0] for k in a}!={k[0] for k in b} or set(weights)!={k[0] for k in a}:raise ValueError('incompatible strata')
 result=[]
 for h,w in weights.items():
  aa={k for k in a if k[0]==h};bb={k for k in b if k[0]==h}
  if len(aa)!=len(bb):raise ValueError('unequal within-stratum quotas')
  allrows=[a[k] for k in aa]+[b[k] for k in bb]
  if len({x['unit'] for x in allrows})!=1:raise ValueError('incompatible decision units')
  if not all(math.isclose(x['weight'],allrows[0]['weight'],rel_tol=1e-12,abs_tol=0) for x in allrows):raise ValueError('unequal item weights: simple R/K identity is inapplicable')
  shared=aa&bb;added=aa-bb;removed=bb-aa
  for k in shared:
   x,y=a[k]['outcome'],b[k]['outcome']
   if (x is None)!=(y is None) or (x is not None and not math.isclose(x,y,rel_tol=1e-12,abs_tol=1e-12)):raise ValueError('inconsistent shared outcomes')
  def items(keys,table):
   return [dict(stratum=k[0],candidate=k[1],decision_unit=table[k]['unit'],outcome=table[k]['outcome'],weight=table[k]['weight']) for k in sorted(keys)]
  def mean(keys,table):
   values=[table[k]['outcome'] for k in sorted(keys)]
   return None if not values or any(v is None for v in values) else math.fsum(values)/len(values)
  am,bm=mean(aa,a),mean(bb,b);im,om=mean(added,a),mean(removed,b)
  exchange=0.0 if not added else None if im is None or om is None else len(added)/len(aa)*(im-om)
  direct=None if am is None or bm is None else am-bm
  # Signed sum cancels shared observations before evaluating missingness.
  signed=None if exchange is None else math.fsum([a[k]['outcome'] for k in sorted(added)]+[-b[k]['outcome'] for k in sorted(removed)])/len(aa)
  consistent=None if exchange is None else math.isclose(exchange,signed,rel_tol=1e-10,abs_tol=1e-12) and (direct is None or math.isclose(exchange,direct,rel_tol=1e-10,abs_tol=1e-12))
  result.append(dict(stratum=h,stratum_weight=w,decision_unit=allrows[0]['unit'],quota=len(aa),shared=len(shared),added=len(added),removed=len(removed),shared_items=items(shared,a),incoming_items=items(added,a),displaced_items=items(removed,b),direct_minus_exchange_error=None if direct is None or exchange is None else direct-exchange,signed_sum_minus_exchange_error=None if signed is None or exchange is None else signed-exchange,shared_mean=mean(shared,a),added_mean=im,removed_mean=om,swap_fraction=len(added)/len(aa),reference_mean=bm,alternative_mean=am,direct_mean_difference=direct,signed_sum_difference=signed,exchange_difference=exchange,arithmetic_consistent=consistent,missing_shared=sum(a[k]['outcome'] is None for k in shared),missing_exclusive=sum(a[k]['outcome'] is None for k in added)+sum(b[k]['outcome'] is None for k in removed),contrast_identifiable=exchange is not None))
 def weighted(field):
  active=[r for r in result if r['stratum_weight']>0]
  return None if any(r[field] is None for r in active) else math.fsum(r['stratum_weight']*r[field] for r in active)
 return dict(direction='alternative minus reference',scope='fixed supplied lists; arithmetic only; no uncertainty estimates',strata=result,reference_mean=weighted('reference_mean'),alternative_mean=weighted('alternative_mean'),direct_mean_difference=weighted('direct_mean_difference'),direct_minus_exchange_error=weighted('direct_minus_exchange_error'),signed_sum_minus_exchange_error=weighted('signed_sum_minus_exchange_error'),signed_sum_difference=weighted('signed_sum_difference'),exchange_difference=weighted('exchange_difference'),arithmetic_consistent=all(r['arithmetic_consistent'] is True for r in result if r['stratum_weight']>0) if all(r['contrast_identifiable'] for r in result if r['stratum_weight']>0) else None,contrast_identifiable=all(r['contrast_identifiable'] for r in result if r['stratum_weight']>0))

def main():
 p=argparse.ArgumentParser(description=__doc__);p.add_argument('--reference',required=True);p.add_argument('--alternative',required=True);p.add_argument('--stratum-weights',required=True);p.add_argument('--output',required=True);a=p.parse_args()
 try:r=audit(load(a.reference),load(a.alternative),load(a.stratum_weights))
 except (ValueError,KeyError) as e:p.error(str(e))
 Path(a.output).write_text(json.dumps(r,indent=2,allow_nan=False)+'\n',encoding='utf-8')
 print('Arithmetic verified' if r['arithmetic_consistent'] else ('Contrast unidentified: missing exclusive outcomes' if not r['contrast_identifiable'] else 'Arithmetic mismatch'))

if __name__=='__main__':main()
```
