## Supplementary tables, data and code for "How perturbation response scores shape follow-up selection in single-cell chemical screens": README.md

# NM2 fixed-list checker V1

Python 3.12 (standard library only). Extract the archive and open PowerShell in the extracted directory. Run this exact command:

```powershell
python exchange_audit.py --reference reference.tsv --alternative alternative.tsv --stratum-weights stratum_weights.tsv --output result.json
```

Expected: `Arithmetic verified`. Compare `result.json` with `expected_result.json`; numeric output and sorted membership arrays are deterministic. Run the edge-case tests with `python -m unittest -v test_exchange_audit.py`.

The direction is **alternative minus reference**. Supply two already selected lists, one row per decision unit; the tool does not rank or select candidates. It performs deterministic arithmetic only, with no confidence intervals or tests of biological hypotheses.

## Field dictionary

Both selected-list files are UTF-8 TSV with required columns:

| Field | Meaning |
|---|---|
| stratum | Nonblank stratum identifier; with candidate forms the unique composite key |
| candidate | Nonblank identifier of one selected decision unit |
| decision_unit | Exactly `well` or `condition`; consistent within each stratum |
| outcome | Finite numeric endpoint on its native scale; blank, NA, NaN, null or none means missing |
| weight | Positive item weight, identical for all items and both lists within a stratum; cancels in its mean |

The stratum-weights TSV has `stratum` and `weight`. Weights must be finite, nonnegative, cover exactly the supplied strata, and sum to one (absolute tolerance 1e-12). Each stratum must have the same nonzero quota in both lists. Zero-weight strata remain described but cannot affect the pooled contrast. Unequal item weights are unsupported. Do not substitute a pooled total R/K for arbitrary stratum weights.

For wells with several cell backgrounds, supply the **prespecified aggregated well-level outcome** (for example, an equally weighted detection proportion). Four or fifty background measurements are not four or fifty budget slots. No automatic background aggregation is performed. A condition may include its design-specific line, dose and source direction in the stratum key.

## Outputs and missing data

`strata` lists sorted `shared_items`, `incoming_items`, `displaced_items`, their counts (`shared`, `added`, `removed`), quota, unit, weights, and identifiable means. `reference_mean` and `alternative_mean` are absolute whole-list means. `direct_mean_difference` subtracts these means. `signed_sum_difference` cancels shared observations before summation; `exchange_difference` multiplies the exclusive-mean difference by R/K, then applies the supplied stratum weights.

`direct_minus_exchange_error` and `signed_sum_minus_exchange_error` are numeric residuals where identifiable; `arithmetic_consistent` uses relative tolerance 1e-10 and absolute tolerance 1e-12. Shared-outcome consistency uses 1e-12 relative/absolute tolerance. JSON null means undefined or unidentified, never zero imputation. Shared missing outcomes can cancel while absolute means and the direct residual remain null. Missing exclusive outcomes make the relevant contrast unidentified. R=0 gives zero contrast and null exclusive means. Reversing complete inputs negates the contrast. Outcomes in [-1,0] and values outside [0,1] are legal: this is not a binary-only checker.

For outcomes in [a,b], |difference| <= (b-a)R/K. For nonnegative stratum weights summing to one, weight the layer-specific bounds. The original scientific analysis intervals are not estimated by this tool.

## Error examples

- Repeat a (stratum,candidate) row: `duplicate key`.
- Delete one row from only one list: `unequal within-stratum quotas`.
- Change a shared outcome in only one list: `inconsistent shared outcomes`.
- Set one item weight to 2 while others are 1: `unequal item weights`.
- Use `cell` or `background` as a budget unit: `unsupported decision unit`.
- Use infinity as an outcome or negative stratum weights: rejected.

The bundled lists are synthetic. The expected whole-list difference is 1/3. Private frozen-list regressions are recorded separately and are excluded from this archive. No original screening data, external raw measurements, absolute project paths, license grant or permanent archive identifier is included.
