## Supplementary tables, data and code for "How perturbation response scores shape follow-up selection in single-cell chemical screens": test_exchange_audit.py

```
import unittest,copy
from exchange_audit import audit
def row(c,y=1,w=1):return dict(stratum='h',candidate=c,decision_unit='well',outcome=y,weight=w)
W=[dict(stratum='h',weight=1)]
class AuditTests(unittest.TestCase):
 def test_known_exchange(self):
  r=audit([row('a'),row('b')],[row('a'),row('c',0)],W);self.assertEqual(r['exchange_difference'],-.5);self.assertTrue(r['arithmetic_consistent'])
 def test_identical(self):
  r=audit([row('a')],[row('a')],W);self.assertEqual(r['exchange_difference'],0);self.assertIsNone(r['strata'][0]['added_mean'])
 def test_shared_missing_cancels(self):
  r=audit([row('a','NA'),row('b')],[row('a','NA'),row('c',0)],W);self.assertEqual(r['exchange_difference'],-.5);self.assertIsNone(r['direct_mean_difference']);self.assertTrue(r['contrast_identifiable'])
 def test_exclusive_missing(self):
  r=audit([row('b')],[row('c','NA')],W);self.assertFalse(r['contrast_identifiable']);self.assertIsNone(r['exchange_difference'])
 def test_duplicate(self):
  with self.assertRaises(ValueError):audit([row('a'),row('a')],[row('b'),row('c')],W)
 def test_unequal_quota(self):
  with self.assertRaises(ValueError):audit([row('a')],[row('b'),row('c')],W)
 def test_unequal_weights(self):
  with self.assertRaises(ValueError):audit([row('a')],[row('b',w=2)],W)
 def test_inconsistent_outcome(self):
  with self.assertRaises(ValueError):audit([row('a')],[row('a',0)],W)
 def test_unit(self):
  x=row('b');x['decision_unit']='cell'
  with self.assertRaises(ValueError):audit([row('a')],[x],W)
 def test_bad_strata_weights(self):
  with self.assertRaises(ValueError):audit([row('a')],[row('b')],[dict(stratum='h',weight=.5)])
 def test_nonfinite(self):
  with self.assertRaises(ValueError):audit([row('a')],[row('b',float('inf'))],W)
 def test_native_continuous_outcome(self):
  r=audit([row('a',-20)],[row('b',130)],W);self.assertEqual(r['exchange_difference'],150)
 def test_negative_unit_interval(self):
  r=audit([row('a',-1)],[row('b',0)],W);self.assertEqual(r['exchange_difference'],1)
 def test_reverse_and_members(self):
  a,b=[row('a'),row('b')],[row('a'),row('c',0)]
  x,y=audit(a,b,W),audit(b,a,W)
  self.assertEqual(x['exchange_difference'],-y['exchange_difference'])
  self.assertEqual(x['strata'][0]['incoming_items'][0]['candidate'],'c')
  self.assertEqual(x['strata'][0]['displaced_items'][0]['candidate'],'b')
  self.assertEqual(x['direct_minus_exchange_error'],0)
  self.assertEqual(x['signed_sum_minus_exchange_error'],0)
 def test_weighted_strata(self):
  a,b=[row('a',0),dict(row('d',0),stratum='g')],[row('b',1),dict(row('e',-1),stratum='g')]
  r=audit(a,b,[dict(stratum='h',weight=.75),dict(stratum='g',weight=.25)])
  self.assertEqual(r['exchange_difference'],.5)
 def test_zero_weight_missing_stratum(self):
  a,b=[row('a',0),dict(row('d','NA'),stratum='g')],[row('b',1),dict(row('e','NA'),stratum='g')]
  r=audit(a,b,[dict(stratum='h',weight=1),dict(stratum='g',weight=0)])
  self.assertEqual(r['exchange_difference'],1);self.assertTrue(r['contrast_identifiable'])
 def test_unsupported_and_blank_unit(self):
  for unit in ['cell',' ', 'background']:
   with self.assertRaises(ValueError):audit([dict(row('a'),decision_unit=unit)],[dict(row('b'),decision_unit=unit)],W)
 def test_shared_missing_identical(self):
  r=audit([row('a','NA')],[row('a','NA')],W)
  self.assertEqual(r['exchange_difference'],0);self.assertIsNone(r['strata'][0]['added_mean'])
if __name__=='__main__':unittest.main()
```
