## Supplementary tables, data and code for "How perturbation response scores shape follow-up selection in single-cell chemical screens": extended.py

```
def install(scope):
 
 def ed1():
  start(110);head('a',2,5,'sciPlex3 · support for all five scores by plate pair')
  d=r('Fig2c_sciPlex3_joint_pairs').pivot(index=['cell_line','replicate','plate_id'],columns='depth',values='all_five_supported')
  t(12,14,'Cells/arm');t(166,14,'Supported')
  for i,k in enumerate(d.index):
   x=24+i*2.72
   if i%16==0:t(x+21.5,14,k[0],8,b=True)
   for j,dep in enumerate([16,32,48]):
    y=19+j*6;box(x,y,2.5,5.6,teal if d.loc[k,dep] else light)
    if not d.loc[k,dep]:ln(x+.2,y+4.7,x+2.2,y+.8,grey)
    if i%8==0:ln(x-.1,y,x-.1,y+5.7,white,1.2)
    if not i:t(12,y+2.8,str(dep));t(166,y+2.8,f'{d[dep].sum()}/48',8,b=True)
  box(44,41,4,3,teal);t(50,42.5,'Supported',ha='left');box(92,41,4,3,light);ln(92.5,43.8,95.5,41.2,grey);t(98,42.5,'Insufficient cells',ha='left')
  ln(2,49,178,49);head('b',2,55,'Pairs above the permutation threshold');t(177,55,'After cell quality filtering',ha='right',c=grey)
  z=r('ED3_vehicle_depth')
  for j,q in enumerate(z.itertuples()):
   x=34+j*48;t(x+21,63,f'{q.depth} cells per arm',8,b=True)
   for i,m in enumerate(ms+['all']):
    y=68+i*6;n=getattr(q,m+'_exceeds_q95') if i<5 else q.all_five_joint_exceedances
    if not j:t(30,y+2,labs[i] if i<5 else 'All five',ha='right')
    for a in range(7):box(x+4.8*a,y,4.3,4,colors.get(m,nav) if a<n else '#EFF4F7')
    t(x+36,y+2,f'{n}/{q.all_five_supported}',ha='left')
  save('Extended_Data_1')
 def side(a,l,lab):
  a.set(yticks=range(len(l)),yticklabels=l,ylim=(len(l)-.48,-.52),xlabel=lab);a.spines.left.set_visible(False);a.tick_params(axis='y',length=0);grid(a,'x')
 def key(x,y,s1,s2):
  dot(x,y,2.4,nav);t(x+3,y,s1,ha='left');box(x+18,y-1,2,2,nav);t(x+22,y,s2,ha='left')
 def ed2():
  start(180)
  for i,cl in enumerate(lines):
   head('ab'[i],2+90*i,5,cl+' · structure matching');key(53+90*i,5,'A','A+B')
   a=ax(24+90*i,12,59,36);side(a,labs,'Spearman ρ with −AUC');a.set_xlim(0,1)
   for j,m in enumerate(ms):
    for k,p in enumerate(['A','AB']):
     v=r('ED4_PRISM_AB_associations').query("cell_line==@cl and method==@m and population==@p").iloc[0]
     ci(a,j+(k-.5)*.35,v.ci95_low,v.rho,v.ci95_high,colors[m],'os'[k])
  ln(2,62,178,62);head('c',2,68,'Sensitivity of score associations');key(138,68,*lines)
  z=r('ED4_PRISM_sensitivity').query("population=='A' and method in @ms")
  for i,m in enumerate(ms):
   t(56+26*i,75,labs[i],8,colors[m],b=True)
   a=ax(45+i*26,80,22,30);zero(a)
   for j,s in enumerate(z.sensitivity.unique()):
    for k,cl in enumerate(lines):
     v=z.query('cell_line==@cl and method==@m and sensitivity==@s')
     if len(v):a.scatter(v.delta_rho,[j+(k-.5)*.36],s=12,color=colors[m],marker='os'[k])
   lim=max(.1,np.ceil(z.delta_rho.abs().max()*10)/10);a.set(xlim=(-lim*1.12,lim*1.12),xticks=[-lim,0,lim])
   side(a,['Four-dose support','Median aggregation','Culture 1 → 2','Culture 2 → 1','Exclude prior exposure','Original paired curve'] if not i else ['']*6,'')
  t(108,119,'Change in ρ from the primary analysis',8)
  ln(2,124,178,124);head('d',2,130,'Adjustment for RMS and cell support');head('e',92,130,'Equal-line mean associations')
  a=ax(25,136,57,31);zero(a);side(a,labs[1:],'Partial Spearman ρ')
  for i,m in enumerate(ms[1:]):
   for j,cl in enumerate(lines):
    z=r('ED4_PRISM_partial_association').query('score==@m and cell_line==@cl').iloc[0];ci(a,i+(j-.5)*.32,z.ci95_low,z.partial_rho,z.ci95_high,colors[m],'os'[j])
  a=ax(118,136,57,31);zero(a);side(a,labs+['Cell support'],'Mean Spearman ρ')
  for i,m in enumerate(ms+['B1']):
   v=r('Fig3b_PRISM_mean_association').query("method==@m and population=='A'").iloc[0];z=r('Fig3b_PRISM_mean_association_CI').query("method==@m and population=='A'").iloc[0]
   ci(a,i,z.ci95_low,v.rho_equal_cell_mean,z.ci95_high,colors[m])
  save('Extended_Data_2')
 def ed3():
  start(165)
  for j,m in enumerate(names):
   x=[4,24,49,62,88,102,134,156][j];ln(x,5,x+3.8,5,colors[m],1,'--' if j>5 else '-');scope['base'].plot([x+1.9],[5],marker=['o','D','^','s','v','x','+','o'][j],ms=3.3,c=colors[m],mfc='white');t(x+4.7,5,names[m],ha='left')
  for i,d in enumerate(ds):
   x=16+56*i;head('abc'[i],x-8,13,d);a=ax(x,19,46,39);grid(a);a.axvline(20,c=grey,ls='--',lw=.7)
   for m in names:
    z=r('ED1_budget_curves').query("dataset==@d and method==@m").sort_values('fraction')
    a.plot(z.fraction*100,z.outcome_value*100,marker=['o','D','^','s','v','x','+','o'][list(names).index(m)],ms=3.4,fillstyle='none',c=colors[m],ls='--' if m in ['R0','REF'] else '-')
   a.set(xticks=[10,20,30,40,50],ylim=[(20,104),(80,101),(95,100.3)][i],xlabel='Nominal budget (%)',ylabel='Detected (%)' if not i else '')
   head('def'[i],x-8,77,d+' · U minus V');a=ax(x,83,46,12);zero(a);a.set(yticks=[],xlim=(-4,8),xticks=[-4,0,4,8],xlabel='Yield difference (pp)');a.spines.left.set_visible(False)
   v=r('ED1_U_V_exploratory').query("dataset==@d").iloc[0];ci(a,0,v.bonferroni_simultaneous_ci_low*100,v.delta_percentage_points,v.bonferroni_simultaneous_ci_high*100,green)
  for i,(d,m) in enumerate(zip(ds,['M5','M2'])):
   head('gh'[i],2+90*i,114,d+' · '+names[m]+' minus RMS');a=ax(16+i*90,120,68,31);grid(a)
   z=r('BUDGET_DIFFERENCES_VERIFIED').query('dataset==@d').sort_values('fraction');a.axhline(0,c=grey,lw=.65);a.axvline(20,c=grey,lw=.65,ls='--');a.plot(z.fraction*100,z.rate_difference_pp,'o-',c=colors[m],ms=4);a.set(xticks=[10,20,30,40,50],xlabel='Nominal budget (%)',ylabel='Yield difference (pp)')
  save('Extended_Data_3')
 def ed4():
  start(130)
  t(173,5,'100 full-source and 99 same-depth estimates',ha='right');dot(7,5,2.3,nav);t(11,5,'Full-source reference',ha='left');box(55,4,2,2,nav);t(60,5,'Same-depth reference',ha='left')
  dot(25,67,2.3,nav);t(29,67,'Response correlation',ha='left');scope["base"].scatter([81],[67],s=19,c=nav,marker='^');t(85,67,'Continuous reliability',ha='left')
  for i,d in enumerate(ds):
   x=21+i*54;head('abc'[i],x-9,13,d);a=ax(x,19,45,34);grid(a)
   for j,m in enumerate(ms):
    z=r('ED2_ranking_stability').query('dataset==@d and method==@m')
    for k,ref in enumerate(['full_source','same_depth']):
     v=z[ref+'_median_jaccard'].dropna();a.scatter(j+(k-.5)*.36+np.linspace(-.085,.085,len(v)),v,c=colors[m],s=10,marker='os'[k],lw=.25,edgecolors=white,alpha=.8)
   a.set(ylim=(-.03,1.04),xticks=range(5),xticklabels=['RMS','Agr.','U','Sq. U','V'],ylabel='Median top-20% Jaccard' if not i else '')
   head('def'[i],x-9,75,d);a=ax(x,81,45,33);zero(a);side(a,labs[2:] if not i else ['']*3,'Difference vs RMS (native units)')
   for j,m in enumerate(ms[2:]):
    for k,ep in enumerate(['E3','E4']):
     z=r('SECONDARY_SIMULTANEOUS_18').query('dataset==@d and method==@m and endpoint==@ep').iloc[0]
     ci(a,j+(k-.5)*.31,z.simultaneous_ci_low,z.estimate,z.simultaneous_ci_high,colors[m],'o^'[k])
  save('Extended_Data_4')
 def ed5():
  start(82);head('a',2,5,'PRISM · 12 of 57 structures selected');head('b',95,5,'Exchange versus RMS')
  key(28,13,*lines);t(138,13,'Each tile represents one selected slot',c=grey)
  a=ax(25,20,59,47);zero(a);side(a,labs,'Mean −AUC uplift versus random')
  for i,m in enumerate(ms):
   for j,cl in enumerate(lines):
    v=r('Fig3d_PRISM_budget').query("method==@m and cell_line==@cl and population=='A'").iloc[0]
    ci(a,i+(j-.5)*.34,v.uplift_vs_random_Y_ci95_low,v.uplift_vs_random_Y,v.uplift_vs_random_Y_ci95_high,colors[m],'os'[j])
    if i:
     n=int(r('Fig3e_PRISM_replacements').query("method==@m and cell_line==@cl and population=='A'").added_n.iat[0]);y=20+(i-1)*13+j*5
     if not j:t(111,y+4.5,labs[i],ha='right')
     t(124,y+1.9,cl,ha='right')
     for k in range(12):box(126+k*3.5,y,3.15,3.95,colors[m] if k<n else light)
     t(170,y+1.9,str(n),b=True,ha='left')
  t(138,76,'Colored = added     Gray = retained',c=grey)
  save('Extended_Data_5')
 
 def ed6():
  start(164);head('a',2,5,'NCI-60 · two evaluations of Agreement versus RMS')
  s=r('NCI_support_overlap');u=s.query("resource=='DOSERESP' and record_type=='matched_accounting'").set_index('stage')['count']
  h=r('NCI_historical_coverage').query("resource=='DOSERESP' and method=='M2'").iloc[0]
  for i,(lab,desc,k) in enumerate([('Reselect on matched support',[f"{u['entities']} structures",f"{u['conditions']} conditions",f"{u['slots']} slots"],['mol','plate','ranks']),('Keep original membership',[f'{h.original_slots} slots',f'{h.exclusive_records} exclusive',f'{h.exclusive_covered} measured'],['ranks','plate','dish'])]):
   x=4+i*90;t(x+40,13,lab,8.3,b=True)
   for j in range(3):
    xx=x+12+28*j;icon(xx,23,k[j],teal if not i else blue);t(xx,32,desc[j])
    if j:arr(xx-19,23,xx-10,23)
  ln(90,10,90,35);ln(2,39,178,39)
  head('b',2,45,'Original multidose coverage');head('c',92,45,'Source-culture scenarios')
  head('d',2,105,'Delete-one-structure ranges');head('e',92,105,'Single-concentration overlap at 10 µM')
  for i,(lab,n,col) in enumerate([('Added',h.added_covered,orange),('Removed',h.removed_covered,blue)]):
   y=60+i*17;t(22,y,lab,ha='right')
   for k in range(282):box(25+k%47*.99,y-5.5+(k//47)*1.85,.85,1.54,col if k<n else light)
   t(73,y,f'{n}/282',c=col,ha='left',b=True)
  t(45,91,'One tile per directional entry',c=grey)
  key(119,53,'1 → 2','2 → 1')
  a=ax(118,59,55,24);zero(a);side(a,['Multidose','Single conc.'],'Growth-inhibition difference');a.set_xlim(-9,7)
  b=ax(26,117,58,30);zero(b);side(b,['Multidose','Single conc.'],'Growth-inhibition difference');b.set_xlim(-10,4)
  for i,res in enumerate(['DOSERESP','ONECONC']):
   z=r('NCI_directions').query("resource==@res and method=='M2' and dimension=='direction'").sort_values('category')
   for j,v in enumerate(z.within_category_delta_Y):a.scatter(v,i+(j-.5)*.4,c=nav,marker='os'[j],s=22)
   q=r('NCI_deletion_ranges').query("resource==@res and method=='M2'").iloc[0];ci(b,i+.1,q.deletion_min,q.point,q.deletion_max,orange,'D')
   b.text(-3,i-.18,f'{q.deletion_min:+.2f} to {q.deletion_max:+.2f}'.replace('-','−'),ha='center')
  for j,stage in enumerate(['pre_common_support_outcomes','locked_common_support']):
   z=s[s.record_type==stage].set_index('stage')['count'];y=120+22*j;n=z['O'];k=z['O_intersection_D10']
   t(97,y-5,['Before support filtering','Common support'][j],ha='left',b=True);t(173,y-5,f'n = {n}',ha='right')
   box(97,y,k*.7,7,teal);box(97+k*.7,y,(n-k)*.7,7,light);t(97+k*.35,y+3.5,str(k),c=white,b=True);t(97+(n+k)*.35,y+3.5,str(n-k),b=True)
  box(99,155,3,3,teal);t(104,156.5,'Shared',ha='left');box(130,155,3,3,light);t(135,156.5,'Additional',ha='left')
  save('Extended_Data_6')
 def ed7():
  start(179);head('a',2,5,'Illustrative fixed-quota selection')
  orders=['ABCDEF','BADCFE'];t(27,12,'Score A',8,b=True);t(80,12,'Score B',8,b=True)
  for i,k in enumerate(orders[0]):
   j=orders[1].index(k);col={'C':orange,'D':teal}.get(k,grey)
   ln(36,18+i*5.3,71,18+j*5.3,col,1.25 if k in 'CD' else .55)
   for x,y in [(27,18+i*5.3),(80,18+j*5.3)]:
    box(x-9,y-2.25,18,4.5,col if k in 'CD' else light);t(x,y,k,c=white if k in 'CD' else nav,b=True)
  ln(13,31.25,94,31.25,nav,.8,'--');t(10,31.25,'K = 3')
  t(135,12,'Independent outcome',8,b=True)
  for i,(lab,c,s) in enumerate([('Shared A and B',grey,'+    +'),('Removed C',orange,'−'),('Added D',teal,'+')]):
   t(106,19+i*7,lab,8,c,'left',True);t(153,19+i*7,s,9,c,b=True)
  t(135,43,'2/3 → 3/3 detected',8.5,b=True);ln(2,50,178,50)
  head('b',2,56,'Squared Euclidean V = 2p × RMS² on matched inputs');head('c',92,56,'Exchangeable-cell simulation')
  a=ax(18,69,66,34);d=r('Fig1b_matched_squared_V_identity')
  for i,cl in enumerate(ds):
   z=d[d.dataset==cl];a.scatter(z.independent_matched_target,z.S1,s=14,color=cols[i],alpha=.7,label=cl,lw=0)
  lim=[d.S1.min()*.8,d.S1.max()*1.2];a.plot(lim,lim,lw=.7,c=nav);a.set(xscale='log',yscale='log',xlabel='2p × RMS² on matched inputs',ylabel='Squared Euclidean V')
  from matplotlib.ticker import FuncFormatter
  for axis in [a.xaxis,a.yaxis]:axis.set_major_formatter(FuncFormatter(lambda x,p:f'{x:g}'))
  for i,lab in enumerate(ds):dot(21+i*22,63,2.2,cols[i]);t(24+i*22,63,lab,ha='left')
  a=ax(108,69,66,34);grid(a)
  for m in ['M3','M5']:
   z=r('Fig1c_U_V_finite_sample').query('method==@m').sort_values('depth')
   a.plot(z.depth,z.exchangeable_mean,'o-',ms=3,c=colors[m],label=names[m]);a.fill_between(z.depth,z.exchangeable_p025,z.exchangeable_p975,color=colors[m],alpha=.19)
  a.axhline(0,c=grey,ls='--',lw=.75);a.set(xticks=z.depth,xlabel='Cells per arm',ylabel='Ordinary energy statistic')
  for i,m in enumerate(['M3','M5']):ln(121+i*28,63,126+i*28,63,colors[m],1.3);t(128+i*28,63,names[m],ha='left')
  ln(2,118,178,118)
  for i,cl in enumerate(ds):
   x=15+59*i;head('def'[i],x-12,124,cl);z=r('Fig1d_f_rank_correlations').query("dataset==@cl");methodmatrix(x,128.5,z,7.9)
   value=z[z.method.isin(ms[2:4])&z.reference.isin(ms[2:4])].rho.iat[0];t(x+16,176,f'U vs squared U   ρ = {value:.6f}',c=teal,b=True)
  save('Extended_Data_7')
 
 scope.update({k:v for k,v in locals().items() if k.startswith("ed")})
 globals().update(scope)
```
