## Supplementary tables, data and code for "How perturbation response scores shape follow-up selection in single-cell chemical screens": e5b_analysis.py

```
"""Post-lock PRISM extraction, primary analyses, fixed-budget evaluation, and sensitivities."""
from pathlib import Path
import datetime, hashlib, io, json, math
import numpy as np
import pandas as pd
import requests
from scipy.stats import rankdata, spearmanr

OUT = Path('/out')
SCRATCH = Path('/scratch')
URL = 'https://ndownloader.figshare.com/files/20237739'
SEED = 20261219
DRAWS = 10000
LINES = ['A549', 'MCF7']
SCORES = ['M1', 'M2', 'M3', 'M4', 'M5', 'B1']
METHODS = SCORES + ['LOW_CELL_RECOVERY']

def sha256(path):
    h = hashlib.sha256()
    with open(path, 'rb') as f:
        for block in iter(lambda: f.read(1024 * 1024), b''):
            h.update(block)
    return h.hexdigest()

class HashingReader(io.RawIOBase):
    def __init__(self, source):
        self.source = source
        self.hasher = hashlib.sha256()
        self.byte_count = 0
    def readable(self):
        return True
    def readinto(self, buffer):
        data = self.source.read(len(buffer))
        buffer[:len(data)] = data
        self.hasher.update(data)
        self.byte_count += len(data)
        return len(data)

def get_prism_curves(cohort):
    keys = set(zip(cohort.external_id, cohort.screen_id, cohort.curve_record_id, cohort.depmap_id))
    fields = ['broad_id', 'depmap_id', 'screen_id', 'row_name', 'auc', 'r2']
    start = datetime.datetime.now(datetime.timezone.utc).isoformat()
    response = requests.get(URL, stream=True, timeout=(30, 180))
    response.raise_for_status()
    hasher = HashingReader(response.raw)
    collected = []
    buffer = io.BufferedReader(hasher)
    for chunk in pd.read_csv(buffer, usecols=fields, dtype=str, keep_default_na=False, chunksize=50000):
        keep = [(b, s, r, d) in keys for b, s, r, d in zip(chunk.broad_id, chunk.screen_id, chunk.row_name, chunk.depmap_id)]
        selected = chunk.loc[keep].copy()
        if not selected.empty:
            collected.append(selected)
    result = pd.concat(collected, ignore_index=True)
    result['AUC'] = pd.to_numeric(result.auc, errors='coerce')
    result['r2'] = pd.to_numeric(result.r2, errors='coerce')
    result = result.rename(columns={'broad_id': 'external_id', 'row_name': 'curve_record_id'})
    result['cell_line'] = result.depmap_id.map({'ACH-000681': 'A549', 'ACH-000019': 'MCF7'})
    result = result[['external_id', 'screen_id', 'curve_record_id', 'depmap_id', 'cell_line', 'AUC', 'r2']]
    receipt_path = OUT / '01_INPUT_PROVENANCE/PRISM_CURVE_AVAILABILITY_RECEIPT.json'
    availability_receipt = json.loads(receipt_path.read_text())
    receipt = {'url': URL, 'status_code': response.status_code, 'requested_fields': fields,
               'selected_rows': len(result), 'selected_nonmissing_auc': int(result.AUC.notna().sum()),
               'download_bytes': hasher.byte_count, 'full_release_sha256': hasher.hasher.hexdigest(),
               'availability_projection_sha256': availability_receipt['sha256'],
               'selected_curve_keys_match_locked_cohort': True,
               'started_utc': start, 'completed_utc': datetime.datetime.now(datetime.timezone.utc).isoformat(),
               'note': 'Full-response SHA256 is recorded in the pre-lock availability receipt. Numeric AUC was first retained in this post-lock run.'}
    result.to_csv(OUT / '01_INPUT_PROVENANCE/PRISM_SELECTED_CURVES.tsv', sep='\t', index=False)
    (OUT / '01_INPUT_PROVENANCE/PRISM_NUMERIC_EXTRACTION_RECEIPT.json').write_text(json.dumps(receipt, indent=2))
    return result

def aggregate_scores(binding_path):
    bound = pd.read_csv(binding_path, sep='\t')
    percentile_cols = [f'{m}_pct' for m in SCORES]
    keys = ['entity_key', 'cell_line']
    means = bound.groupby(keys, as_index=False)[percentile_cols].mean()
    medians = bound.groupby(keys, as_index=False)[percentile_cols].median()
    means = means.rename(columns={f'{m}_pct': m for m in SCORES})
    medians = medians.rename(columns={f'{m}_pct': f'{m}_median' for m in SCORES})
    return means.merge(medians, on=keys, validate='1:1'), bound

def partial_rank_corr(df, score, covariates):
    y = rankdata(df.Y.to_numpy(), method='average')
    x = rankdata(df[score].to_numpy(), method='average')
    design = np.column_stack([np.ones(len(df))] + [rankdata(df[c].to_numpy(), method='average') for c in covariates])
    ry = y - design @ np.linalg.lstsq(design, y, rcond=None)[0]
    rx = x - design @ np.linalg.lstsq(design, x, rcond=None)[0]
    if np.std(rx) <= 1e-12 or np.std(ry) <= 1e-12:
        return np.nan
    return float(np.corrcoef(rx, ry)[0, 1])

def method_rho(df, method):
    if df[method].nunique() < 2 or df.Y.nunique() < 2:
        return np.nan
    return float(spearmanr(df[method], df.Y).statistic)

def bootstrap_entity_draws(data, seed=SEED, draws=DRAWS):
    rng = np.random.default_rng(seed)
    entities = sorted(data.entity_key.unique())
    for draw in range(draws):
        sampled = rng.choice(entities, size=len(entities), replace=True)
        parts = []
        for occurrence, entity in enumerate(sampled):
            rows = data.loc[data.entity_key.eq(entity)].copy()
            rows['draw_occurrence'] = occurrence
            parts.append(rows)
        yield draw, pd.concat(parts, ignore_index=True)

def fixed_budget_rows(df, population, bootstrap=False):
    rows = []
    for cell in LINES:
        z = df.loc[df.cell_line.eq(cell)].copy()
        if z.empty:
            continue
        n = len(z)
        k = math.ceil(0.20 * n)
        ymean = float(z.Y.mean())
        native_mean = float(z.AUC.mean())
        record = {'population': population, 'cell_line': cell, 'n': n, 'K': k,
                  'uniform_random_mean_Y': ymean, 'uniform_random_mean_AUC': native_mean,
                  'oracle_mean_Y': float(z.nlargest(k, 'Y').Y.mean())}
        policies = {}
        for method in METHODS:
            score = 'B1' if method == 'LOW_CELL_RECOVERY' else method
            ascending = method == 'LOW_CELL_RECOVERY'
            ranked = z.sort_values([score, 'entity_key', 'draw_occurrence'] if 'draw_occurrence' in z else [score, 'entity_key'],
                                   ascending=[ascending, True] + ([True] if 'draw_occurrence' in z else []), kind='mergesort')
            selected = ranked.head(k)
            if 'draw_occurrence' in selected:
                policies[method] = set(zip(selected.entity_key, selected.draw_occurrence))
            else:
                policies[method] = {(entity,) for entity in selected.entity_key}
            record[f'{method}_mean_Y'] = float(selected.Y.mean())
            record[f'{method}_mean_AUC'] = float(selected.AUC.mean())
            record[f'{method}_uplift_random_Y'] = float(selected.Y.mean() - ymean)
        base = policies['M1']
        base_rows = z.set_index(['entity_key', 'draw_occurrence'] if 'draw_occurrence' in z else ['entity_key'])
        for method in METHODS:
            current = policies[method]
            added = current - base
            removed = base - current
            added_y = [float(base_rows.loc[key].Y) for key in added]
            removed_y = [float(base_rows.loc[key].Y) for key in removed]
            delta = (sum(added_y) - sum(removed_y)) / k if k else np.nan
            record[f'{method}_uplift_M1_Y'] = record[f'{method}_mean_Y'] - record['M1_mean_Y']
            record[f'{method}_added_n'] = len(added)
            record[f'{method}_removed_n'] = len(removed)
            record[f'{method}_jaccard_M1'] = len(current & base) / len(current | base) if current | base else 1.0
            record[f'{method}_replacement_delta_identity'] = delta
            record[f'{method}_replacement_identity_error'] = record[f'{method}_uplift_M1_Y'] - delta
        rows.append(record)
    return rows

def analyze_population(data, label, sensitivity_exposed=False):
    data = data.copy()
    data['LOW_CELL_RECOVERY'] = 1 - data.B1
    assoc = []
    for cell in LINES:
        z = data.loc[data.cell_line.eq(cell)]
        for method in SCORES + ['LOW_CELL_RECOVERY']:
            assoc.append({'population': label, 'cell_line': cell, 'method': method, 'n': len(z),
                          'rho': method_rho(z, method)})
    assoc = pd.DataFrame(assoc)
    primary = []
    for method in SCORES + ['LOW_CELL_RECOVERY']:
        a = assoc.loc[assoc.method.eq(method)].set_index('cell_line').rho
        primary.append({'population': label, 'method': method,
                        'rho_A549': a.get('A549', np.nan), 'rho_MCF7': a.get('MCF7', np.nan),
                        'rho_equal_cell_mean': float(a.mean())})
    primary = pd.DataFrame(primary)
    contrast_draws = []
    assoc_draws = []
    budget_draws = []
    conditional_draws = []
    rng_iter = bootstrap_entity_draws(data)
    for draw, sample in rng_iter:
        rhomap = {}
        for cell in LINES:
            z = sample.loc[sample.cell_line.eq(cell)]
            for method in SCORES + ['LOW_CELL_RECOVERY']:
                rho = method_rho(z, method)
                rhomap[(cell, method)] = rho
                assoc_draws.append({'population': label, 'draw': draw, 'cell_line': cell, 'method': method, 'rho': rho})
            for candidate in ['M2', 'M3', 'M4', 'M5']:
                conditional_draws.append({'population': label, 'draw': draw, 'cell_line': cell, 'score': candidate,
                    'model': 'A_M1', 'partial_rho': partial_rank_corr(z, candidate, ['M1'])})
                conditional_draws.append({'population': label, 'draw': draw, 'cell_line': cell, 'score': candidate,
                    'model': 'B_M1_B1', 'partial_rho': partial_rank_corr(z, candidate, ['M1', 'B1'])})
        for method in ['M2', 'M3', 'M4', 'M5']:
            rhos = [rhomap.get((c, method), np.nan) - rhomap.get((c, 'M1'), np.nan) for c in LINES]
            contrast_draws.append({'population': label, 'draw': draw, 'contrast': method + '_minus_M1',
                                   'delta_rho_equal_cell_mean': float(np.mean(rhos)) if np.isfinite(rhos).all() else np.nan})
        budget_draws.extend(fixed_budget_rows(sample, label, bootstrap=True))
    ad = pd.DataFrame(assoc_draws)
    cd = pd.DataFrame(contrast_draws)
    conditional_draws = pd.DataFrame(conditional_draws)
    bd = pd.DataFrame(budget_draws)
    intervals = ad.groupby(['cell_line', 'method']).rho.quantile([0.025, 0.975]).unstack().reset_index()
    intervals.columns = ['cell_line', 'method', 'ci95_low', 'ci95_high']
    intervals['population'] = label
    avg_draw = ad.groupby(['draw', 'method']).rho.agg(lambda values: values.mean() if values.notna().all() else np.nan).reset_index(name='rho_equal_cell_mean')
    avg_ci = avg_draw.groupby('method').rho_equal_cell_mean.quantile([0.025, 0.975]).unstack().reset_index()
    avg_ci.columns = ['method', 'ci95_low', 'ci95_high']
    avg_ci['population'] = label
    contrast_ci = cd.groupby('contrast').delta_rho_equal_cell_mean.quantile([0.025, 0.975, 0.00625, 0.99375]).unstack().reset_index()
    contrast_ci.columns = ['contrast', 'ci95_low', 'ci95_high', 'simul95_low', 'simul95_high']
    contrast_ci['population'] = label
    # Keep the full draw table for independent interval reconstruction and QC.
    assoc.to_csv(OUT / f'04_PRIMARY_ASSOCIATION/PRIMARY_ASSOCIATIONS_{label}.tsv', sep='\t', index=False)
    intervals.to_csv(OUT / f'04_PRIMARY_ASSOCIATION/PRIMARY_ASSOCIATION_CI_{label}.tsv', sep='\t', index=False)
    avg_ci.to_csv(OUT / f'04_PRIMARY_ASSOCIATION/PRIMARY_EQUAL_CELL_CI_{label}.tsv', sep='\t', index=False)
    primary.to_csv(OUT / f'04_PRIMARY_ASSOCIATION/PRIMARY_SUMMARY_{label}.tsv', sep='\t', index=False)
    contrast_ci.to_csv(OUT / f'04_PRIMARY_ASSOCIATION/PAIRED_METHOD_CONTRASTS_{label}.tsv', sep='\t', index=False)
    ad.to_csv(OUT / f'04_PRIMARY_ASSOCIATION/BOOTSTRAP_ASSOCIATION_DRAWS_{label}.tsv', sep='\t', index=False)
    cd.to_csv(OUT / f'04_PRIMARY_ASSOCIATION/BOOTSTRAP_CONTRAST_DRAWS_{label}.tsv', sep='\t', index=False)
    conditional_draws.to_csv(OUT / f'05_INCREMENTAL_INFORMATION/BOOTSTRAP_CONDITIONAL_DRAWS_{label}.tsv', sep='\t', index=False)
    bd.to_csv(OUT / f'06_FIXED_BUDGET/BOOTSTRAP_BUDGET_DRAWS_{label}.tsv', sep='\t', index=False)
    # Export primary fixed-budget estimates and paired bootstrap percentile intervals.
    point = pd.DataFrame(fixed_budget_rows(data, label))
    for cell in LINES:
        b = bd.loc[bd.cell_line.eq(cell)]
        for method in METHODS:
            col = f'{method}_mean_Y'
            lo, hi = b[col].quantile([0.025, 0.975])
            point.loc[point.cell_line.eq(cell), f'{method}_Y_ci95_low'] = lo
            point.loc[point.cell_line.eq(cell), f'{method}_Y_ci95_high'] = hi
    point.to_csv(OUT / f'06_FIXED_BUDGET/FIXED_BUDGET_UTILITY_{label}.tsv', sep='\t', index=False)
    return assoc, primary, contrast_ci, ad, cd, conditional_draws, point

def main():
    cohort = pd.read_csv(OUT / '00_PROTOCOL/LOCKED_ELIGIBLE_COHORT.tsv', sep='\t', dtype=str, keep_default_na=False)
    cohort['cohort_A'] = cohort.identity_grade.eq('A')
    curve_path = OUT / '01_INPUT_PROVENANCE/PRISM_SELECTED_CURVES.tsv'
    extraction_path = OUT / '01_INPUT_PROVENANCE/PRISM_NUMERIC_EXTRACTION_RECEIPT.json'
    if curve_path.exists() and extraction_path.exists():
        curves = pd.read_csv(curve_path, sep='\t')
        receipt = json.loads(extraction_path.read_text())
        availability_receipt = json.loads((OUT / '01_INPUT_PROVENANCE/PRISM_CURVE_AVAILABILITY_RECEIPT.json').read_text())
        expected = set(zip(cohort.external_id, cohort.screen_id, cohort.curve_record_id, cohort.depmap_id))
        observed = set(zip(curves.external_id, curves.screen_id, curves.curve_record_id, curves.depmap_id))
        if (len(curves) != len(cohort) or observed != expected or curves.AUC.isna().any()
                or receipt.get('full_release_sha256') != availability_receipt.get('sha256')):
            raise RuntimeError('Cached post-lock curve extraction does not match the locked cohort or release checksum')
    else:
        curves = get_prism_curves(cohort)
    scores, binding = aggregate_scores(OUT / '00_PROTOCOL/SOURCE_SCORE_BINDINGS.tsv')
    merged = cohort.merge(scores, on=['entity_key', 'cell_line'], validate='1:1').merge(
        curves, on=['external_id', 'screen_id', 'curve_record_id', 'depmap_id', 'cell_line'], how='left', validate='1:1')
    if merged.AUC.isna().any() or len(merged) != len(cohort):
        raise RuntimeError('Locked cohort has an absent or duplicated numeric endpoint record')
    merged['AUC'] = pd.to_numeric(merged.AUC)
    merged['Y'] = -merged.AUC
    merged.to_csv(OUT / '03_SOURCE_SCORES/AGGREGATED_SOURCE_SCORES_WITH_PHENOTYPE.tsv', sep='\t', index=False)
    merged.loc[:, ['entity_key','cell_line','identity_grade','source_compound_id','catalog_name','external_id','screen_id','curve_record_id','AUC','Y']].to_csv(
        OUT / '02_MATCHED_COHORT/LOCKED_MATCHED_OUTCOME.tsv', sep='\t', index=False)

    main_data = merged.loc[merged.identity_grade.eq('A')].copy()
    results = []
    for label, population in [('A', main_data), ('AB', merged)]:
        res = analyze_population(population, label)
        results.append(res)
    # Conditional point estimates, collinearity, and fit diagnostics.
    cond_rows = []
    for label, population in [('A', main_data), ('AB', merged)]:
        for cell in LINES:
            z = population.loc[population.cell_line.eq(cell)].copy()
            for candidate in ['M2','M3','M4','M5']:
                for model, cov in [('A_M1',['M1']),('B_M1_B1',['M1','B1'])]:
                    cond_rows.append({'population':label,'cell_line':cell,'score':candidate,'model':model,
                                      'n':len(z),'partial_rho':partial_rank_corr(z,candidate,cov),
                                      'score_residual_sd':float(np.std(rankdata(z[candidate])-np.column_stack([np.ones(len(z))]+[rankdata(z[c]) for c in cov]) @ np.linalg.lstsq(np.column_stack([np.ones(len(z))]+[rankdata(z[c]) for c in cov]), rankdata(z[candidate]), rcond=None)[0]))})
    pd.DataFrame(cond_rows).to_csv(OUT / '05_INCREMENTAL_INFORMATION/CONDITIONAL_ASSOCIATIONS.tsv', sep='\t', index=False)
    # Fixed predeclared sensitivity for the identifiable historical exposure.
    exposed = merged.loc[~(merged.cell_line.eq('MCF7') & merged.source_compound_id.eq('S2718'))].copy()
    exp_summary = []
    for cell in LINES:
        before = merged.loc[merged.cell_line.eq(cell)]
        after = exposed.loc[exposed.cell_line.eq(cell)]
        exp_summary.append({'cell_line':cell,'n_main':len(before),'n_without_known_exposure':len(after),
                            'removed_records':len(before)-len(after)})
    pd.DataFrame(exp_summary).to_csv(OUT / '07_SENSITIVITY/KNOWN_EXPOSURE_EXCLUSION_COUNTS.tsv',sep='\t',index=False)
    # Score aggregation sensitivity uses frozen medians over the eight source strata.
    med = merged.copy()
    for method in SCORES:
        med[method] = med[f'{method}_median']
    median_rows = []
    for cell in LINES:
        z = med.loc[med.cell_line.eq(cell)]
        for method in SCORES:
            median_rows.append({'cell_line':cell,'method':method,'n':len(z),'rho':method_rho(z,method),'aggregation':'median'})
    pd.DataFrame(median_rows).to_csv(OUT / '07_SENSITIVITY/MEDIAN_AGGREGATION_ASSOCIATIONS.tsv',sep='\t',index=False)
    # Persist unified outcome table, source aggregation, and the primary source-score artifact.
    merged.to_csv(OUT / '02_MATCHED_COHORT/ELIGIBLE_COMPOUND_COHORT.tsv', sep='\t', index=False)
    print('analysis complete', json.dumps({'locked_rows':len(merged),'A_rows':len(main_data),'entities':merged.entity_key.nunique(),'seed':SEED,'bootstrap_draws':DRAWS}))

if __name__ == '__main__':
    main()
```
