## Supplementary tables, data and code for "How perturbation response scores shape follow-up selection in single-cell chemical screens": energy_estimators.py

```
from __future__ import annotations

import hashlib
from typing import Iterator

import numpy as np
from scipy.spatial.distance import cdist


def _validate_arms(treated: np.ndarray, control: np.ndarray) -> tuple[np.ndarray, np.ndarray]:
    treated = np.asarray(treated, dtype=np.float64)
    control = np.asarray(control, dtype=np.float64)
    if treated.ndim != 2 or control.ndim != 2:
        raise ValueError("Each cell arm must be a two-dimensional cells-by-features array.")
    if treated.shape[1] != control.shape[1] or treated.shape[1] == 0:
        raise ValueError("Treatment and control arms must share a non-empty feature panel.")
    if treated.shape[0] < 2 or control.shape[0] < 2:
        raise ValueError("Energy U and V require at least two cells in each arm.")
    if not np.isfinite(treated).all() or not np.isfinite(control).all():
        raise ValueError("Cell expression values must be finite.")
    return treated, control


def rms_magnitude(treated: np.ndarray, control: np.ndarray) -> float:
    treated, control = _validate_arms(treated, control)
    displacement = treated.mean(axis=0) - control.mean(axis=0)
    return float(np.sqrt(np.mean(np.square(displacement))))


def energy_statistics(treated: np.ndarray, control: np.ndarray) -> dict[str, float]:
    """Return M3, M4, M5 and S1 in a shared cells-by-features space."""
    treated, control = _validate_arms(treated, control)
    cross = cdist(treated, control, metric="euclidean")
    within_t = cdist(treated, treated, metric="euclidean")
    within_c = cdist(control, control, metric="euclidean")
    cross_mean = float(cross.mean())
    u_t = float((within_t.sum() - np.trace(within_t)) / (treated.shape[0] * (treated.shape[0] - 1)))
    u_c = float((within_c.sum() - np.trace(within_c)) / (control.shape[0] * (control.shape[0] - 1)))
    euclidean_u = 2.0 * cross_mean - u_t - u_c
    euclidean_v = 2.0 * cross_mean - float(within_t.mean()) - float(within_c.mean())

    cross_squared = float(np.square(cross).mean())
    sq_u_t = float(np.square(within_t).sum() / (treated.shape[0] * (treated.shape[0] - 1)))
    sq_u_c = float(np.square(within_c).sum() / (control.shape[0] * (control.shape[0] - 1)))
    squared_u = 2.0 * cross_squared - sq_u_t - sq_u_c
    squared_v = 2.0 * cross_squared - float(np.square(within_t).mean()) - float(np.square(within_c).mean())

    magnitude = rms_magnitude(treated, control)
    return {
        "M3_euclidean_energy_u": euclidean_u,
        "M4_squared_euclidean_energy_u": squared_u,
        "M5_euclidean_energy_v": euclidean_v,
        "S1_squared_euclidean_energy_v": squared_v,
        "M1_rms_magnitude": magnitude,
    }


def _stable_seed(seed: int, pool_key: str, draw: int) -> int:
    payload = f"{seed}|{pool_key}|{draw}".encode("utf-8")
    return int.from_bytes(hashlib.sha256(payload).digest()[:8], "big", signed=False)


def paired_cell_draws(
    treated_count: int,
    control_count: int,
    pool_key: str,
    seed: int = 20261218,
    cap_per_arm: int = 256,
    draws_if_capped: int = 10,
) -> Iterator[tuple[np.ndarray, np.ndarray]]:
    """Yield deterministic arm indices, reusing the full arm below the cap."""
    if treated_count < 2 or control_count < 2:
        return
    if cap_per_arm < 2 or draws_if_capped < 1:
        raise ValueError("The cap must be at least two and draw count positive.")
    capped = treated_count > cap_per_arm or control_count > cap_per_arm
    draw_count = draws_if_capped if capped else 1
    for draw in range(draw_count):
        rng = np.random.default_rng(_stable_seed(seed, pool_key, draw))
        treated_indices = (
            rng.choice(treated_count, size=cap_per_arm, replace=False)
            if treated_count > cap_per_arm
            else np.arange(treated_count)
        )
        control_indices = (
            rng.choice(control_count, size=cap_per_arm, replace=False)
            if control_count > cap_per_arm
            else np.arange(control_count)
        )
        yield treated_indices, control_indices


def score_sampled_arms(
    treated: np.ndarray,
    control: np.ndarray,
    pool_key: str,
    seed: int = 20261218,
    cap_per_arm: int = 256,
    draws_if_capped: int = 10,
) -> dict[str, float | int]:
    treated, control = _validate_arms(treated, control)
    outputs = []
    for treated_indices, control_indices in paired_cell_draws(
        treated.shape[0], control.shape[0], pool_key, seed, cap_per_arm, draws_if_capped
    ):
        outputs.append(energy_statistics(treated[treated_indices], control[control_indices]))
    if not outputs:
        raise ValueError("No supported deterministic cell draws were available.")
    result = {name: float(np.mean([draw[name] for draw in outputs])) for name in outputs[0]}
    result["draw_count"] = len(outputs)
    result["treated_cells_per_draw"] = min(treated.shape[0], cap_per_arm)
    result["control_cells_per_draw"] = min(control.shape[0], cap_per_arm)
    return result


def rbf_mmd_u(treated: np.ndarray, control: np.ndarray, gamma: float) -> float:
    """Unbiased two-sample RBF MMD U statistic for a frozen positive gamma."""
    treated, control = _validate_arms(treated, control)
    if not np.isfinite(gamma) or gamma <= 0:
        raise ValueError("RBF gamma must be finite and positive.")
    k_tt = np.exp(-gamma * cdist(treated, treated, metric="sqeuclidean"))
    k_cc = np.exp(-gamma * cdist(control, control, metric="sqeuclidean"))
    k_tc = np.exp(-gamma * cdist(treated, control, metric="sqeuclidean"))
    within_t = (k_tt.sum() - np.trace(k_tt)) / (treated.shape[0] * (treated.shape[0] - 1))
    within_c = (k_cc.sum() - np.trace(k_cc)) / (control.shape[0] * (control.shape[0] - 1))
    return float(within_t + within_c - 2.0 * k_tc.mean())


def source_vehicle_rbf_gamma(vehicle: np.ndarray) -> float:
    """Use gamma=1/(2*median squared distance) on the supplied source vehicle sample."""
    vehicle = np.asarray(vehicle, dtype=np.float64)
    if vehicle.ndim != 2 or vehicle.shape[0] < 2 or not np.isfinite(vehicle).all():
        raise ValueError("At least two finite source vehicle cells are required.")
    distances = cdist(vehicle, vehicle, metric="sqeuclidean")
    upper = distances[np.triu_indices(vehicle.shape[0], k=1)]
    positive = upper[upper > 0]
    if positive.size == 0:
        raise ValueError("Source vehicle distances are all zero.")
    return float(1.0 / (2.0 * np.median(positive)))
```
