## Supplementary tables, data and code for "How perturbation response scores shape follow-up selection in single-cell chemical screens": final_delivery_tables.py

```
"""Assemble final tables from locked-cohort outputs and independently replay selected draws."""
from pathlib import Path
import hashlib
import itertools
import json
import math

import numpy as np
import pandas as pd

ROOT = Path(__file__).resolve().parents[1]
FORMAL = ROOT.parents[1]
QC = ROOT / "10_QC"
PRIMARY = ROOT / "04_PRIMARY_ASSOCIATION"
INCREMENTAL = ROOT / "05_INCREMENTAL_INFORMATION"
BUDGET = ROOT / "06_FIXED_BUDGET"
SENSITIVITY = ROOT / "07_SENSITIVITY"
SCORES = ["M1", "M2", "M3", "M4", "M5", "B1"]
METHODS = SCORES + ["LOW_CELL_RECOVERY"]
LINES = ["A549", "MCF7"]
checks = []
counts = []

def read(path):
    return pd.read_csv(ROOT / path, sep="\t")

def write(data, path):
    data.to_csv(ROOT / path, sep="\t", index=False)

def verify(name, condition, detail=""):
    checks.append({"check": name, "passed": bool(condition), "detail": detail})

def near(a, b):
    return np.allclose(a, b, rtol=1e-11, atol=1e-11, equal_nan=True)

def rho(x, y):
    return pd.Series(np.asarray(x)).rank().corr(pd.Series(np.asarray(y)).rank())

def partial(frame, method, model):
    ranked = frame[[method, "Y", "M1", "B1"]].rank()
    cols = [method, "Y", "M1"] if model == "A_M1" else [method, "Y", "M1", "B1"]
    precision = np.linalg.inv(ranked[cols].corr().to_numpy())
    return -precision[0, 1] / np.sqrt(precision[0, 0] * precision[1, 1])

def record_draws(table, population, family, keys, column):
    for key, group in table.groupby(keys, sort=False):
        valid = group[column].dropna()
        key = key if isinstance(key, tuple) else (key,)
        counts.append(dict(population=population, family=family, group="|".join(key),
                           estimand=column, draws=len(group), estimable=len(valid),
                           first_half_ci95_width=valid.iloc[:5000].quantile(.975)-valid.iloc[:5000].quantile(.025),
                           second_half_ci95_width=valid.iloc[5000:].quantile(.975)-valid.iloc[5000:].quantile(.025)))

data = read("03_SOURCE_SCORES/AGGREGATED_SOURCE_SCORES_WITH_PHENOTYPE.tsv")
data["LOW_CELL_RECOVERY"] = 1 - data.B1
cohort = read("00_PROTOCOL/LOCKED_ELIGIBLE_COHORT.tsv")
verify("one entity per line and official curve per key",
       not data.duplicated(["cell_line", "entity_key"]).any() and
       not data.duplicated(["external_id", "screen_id", "depmap_id", "curve_record_id"]).any())
verify("approved parent cell line identity",
       data.groupby("cell_line").depmap_id.unique().map(tuple).to_dict() ==
       {"A549": ("ACH-000681",), "MCF7": ("ACH-000019",)})
source_projection = read("01_INPUT_PROVENANCE/frozen_source_score_projection.tsv")
source = pd.read_csv(FORMAL / "10_COMPREHENSIVE_BENCHMARK/PHASE02_05_FOCUSED_BENCHMARK_V1/02_SOURCE_SCORES/CANDIDATE_LEVEL_SOURCE_SCORES.tsv",
                     sep="\t", usecols=["dataset", *source_projection.columns])
source = source.loc[source.dataset.eq("sciPlex3")].copy()
verify("188 source compounds",
       source.candidate.nunique() == 188, str(source.candidate.nunique()))
source_keys = list(source_projection.columns[:5])
rs = source[source_projection.columns].sort_values(source_keys).reset_index(drop=True)
ps = source_projection.sort_values(source_keys).reset_index(drop=True)
verify("frozen source projection field and key binding",
       rs[source_keys].equals(ps[source_keys]) and near(rs[SCORES], ps[SCORES]))
verify("source panels preserve source culture", source.direction.str.split("->").str[0].eq(source.source_replicate).all())
for m in ["M3", "M4"]:
    verify(f"{m} retains negative U source values", source[m].lt(0).any(), str(source[m].lt(0).sum()))
source = source.assign(**{f"{m}_pct": source.groupby(["context", "dose", "direction"])[m].rank(pct=True) for m in SCORES})
binding = read("00_PROTOCOL/SOURCE_SCORE_BINDINGS.tsv").merge(
    source, left_on=["cell_line", "dose_nM", "source_direction", "score_candidate_id"],
    right_on=["context", "dose", "direction", "candidate"], validate="one_to_one", suffixes=("_locked", "_full"))
for m in SCORES:
    verify(f"{m} full stratum percentile references",
           len(binding) == len(cohort)*8 and near(binding[f"{m}_pct_locked"], binding[f"{m}_pct_full"]))
verify("B1 is frozen source treated-cell count", source.B1.eq(source.B1.astype(int)).all())

score_only = ["entity_key", "cell_line", "identity_grade", "source_compound_id", *METHODS, *[f"{m}_median" for m in SCORES]]
write(data[score_only], "03_SOURCE_SCORES/AGGREGATED_SOURCE_SCORES.tsv")

meta_root = FORMAL / "11_EXTERNAL_VALIDATION_DISCOVERY/C_E5_PRIMARY_RESOURCE_AND_IDENTITY_AUDIT_V2"
meta = pd.read_csv(meta_root / "05_ELIGIBLE_COHORT_METADATA.tsv", sep="\t")
meta = meta.loc[meta.resource.eq("PRISM_secondary")]
cross = pd.read_csv(meta_root / "02_VERIFIED_COMPOUND_CROSSWALK.tsv", sep="\t")
cross = cross.loc[cross.resource.eq("PRISM_secondary")]
eligible = meta.loc[meta.eligible_AB].merge(cross[["source_compound_id", "external_id", "identity_grade",
                                                  "full_key", "parent_key", "external_full_key", "external_parent_key"]],
    on=["source_compound_id", "external_id", "identity_grade"], validate="many_to_one")
eligible["entity_key"] = np.where(eligible.identity_grade.eq("A"), eligible.external_full_key, eligible.parent_key)
verify("A full-key equality", eligible.loc[eligible.identity_grade.eq("A"), "full_key"].eq(eligible.loc[eligible.identity_grade.eq("A"), "external_full_key"]).all())
verify("B parent-key equality", eligible.loc[eligible.identity_grade.eq("B"), "parent_key"].eq(eligible.loc[eligible.identity_grade.eq("B"), "external_parent_key"]).all())
coverage = []
coverage_bias = []
for stage, table in [("metadata", eligible), ("analyzed", data)]:
    for pop, subset in [("A", table.loc[table.identity_grade.eq("A")]), ("AB", table)]:
        sets = [set(subset.loc[subset.cell_line.eq(c), "entity_key"]) for c in LINES]
        coverage.append(dict(stage=stage, population=pop, pairs=len(subset),
                             entities=subset.entity_key.nunique(), A549=len(sets[0]), MCF7=len(sets[1]),
                             K562=0, shared=len(sets[0]&sets[1])))
write(pd.DataFrame(coverage), "02_MATCHED_COHORT/COHORT_COVERAGE.tsv")

for cell, stratum in source.groupby("context"):
    if cell not in LINES:
        continue
    included_a = set(data.loc[data.cell_line.eq(cell) & data.identity_grade.eq("A"), "source_compound_id"])
    included_ab = set(data.loc[data.cell_line.eq(cell), "source_compound_id"])
    subsets = {"source": stratum, "analyzed_A": stratum[stratum.candidate.isin(included_a)],
               "analyzed_AB": stratum[stratum.candidate.isin(included_ab)],
               "unmatched_AB": stratum[~stratum.candidate.isin(included_ab)]}
    for name, block in subsets.items():
        grid = block.groupby("candidate").agg(rows=("dose", "size"), doses=("dose", "nunique"), directions=("direction", "nunique"))
        for m in [*SCORES, "B1_raw"]:
            values = block["B1" if m == "B1_raw" else f"{m}_pct"].groupby(block.candidate).mean()
            coverage_bias.append(dict(cell_line=cell, group=name, score=m, entities=len(grid), source_rows=len(block),
                full_grid=int(grid.eval("rows == 8 and doses == 4 and directions == 2").sum()),
                median=values.median(), q25=values.quantile(.25), q75=values.quantile(.75)))
write(pd.DataFrame(coverage_bias), "02_MATCHED_COHORT/SOURCE_COVERAGE_BIAS.tsv")

conditional = read("05_INCREMENTAL_INFORMATION/CONDITIONAL_ASSOCIATIONS_WITH_CI.tsv")
budget_ci = read("06_FIXED_BUDGET/FIXED_BUDGET_EFFECT_CI.tsv").query("population in ['A', 'AB']")
replace = read("06_FIXED_BUDGET/CANDIDATE_REPLACEMENTS.tsv")
overlap = read("06_FIXED_BUDGET/OVERLAP_AND_SCORE_REDUNDANCY.tsv")
assoc_final, contrast_final, budget_final, policy_overlap, sensitivity, influencers, model_diagnostics = [], [], [], [], [], [], []
for pop, pop_frame in [("A", data[data.identity_grade.eq("A")]), ("AB", data)]:
    assoc = read(PRIMARY / f"PRIMARY_ASSOCIATIONS_{pop}.tsv")
    ass_ci = read(PRIMARY / f"PRIMARY_ASSOCIATION_CI_{pop}.tsv")
    summary = read(PRIMARY / f"PRIMARY_SUMMARY_{pop}.tsv").rename(columns={"rho_equal_cell_mean": "rho"})
    mean_ci = read(PRIMARY / f"PRIMARY_EQUAL_CELL_CI_{pop}.tsv")
    contrasts = read(PRIMARY / f"PAIRED_METHOD_CONTRASTS_{pop}.tsv")
    ad = read(PRIMARY / f"BOOTSTRAP_ASSOCIATION_DRAWS_{pop}.tsv")
    cd = read(PRIMARY / f"BOOTSTRAP_CONTRAST_DRAWS_{pop}.tsv")
    pd_draw = read(INCREMENTAL / f"BOOTSTRAP_CONDITIONAL_DRAWS_{pop}.tsv")
    bd = read(BUDGET / f"BOOTSTRAP_BUDGET_DRAWS_{pop}.tsv")
    bp = read(BUDGET / f"FIXED_BUDGET_UTILITY_{pop}.tsv")
    mean_draw = ad.pivot(index=["draw", "method"], columns="cell_line", values="rho").reset_index()
    mean_draw["rho"] = (mean_draw.A549 + mean_draw.MCF7) / 2
    for family, table, keys, column in [("association", ad, ["cell_line", "method"], "rho"),
            ("line_mean", mean_draw, ["method"], "rho"), ("contrast", cd, ["contrast"], "delta_rho_equal_cell_mean"),
            ("partial", pd_draw, ["cell_line", "score", "model"], "partial_rho")]:
        record_draws(table, pop, family, keys, column)
    for point in ass_ci.itertuples(index=False):
        draws = ad.query("cell_line == @point.cell_line and method == @point.method").rho
        verify(f"{pop} {point.cell_line} {point.method} association interval", near(draws.quantile([.025,.975]), [point.ci95_low, point.ci95_high]))
    for point in mean_ci.itertuples(index=False):
        draws = mean_draw.loc[mean_draw.method.eq(point.method), "rho"]
        verify(f"{pop} {point.method} equal-line interval", near(draws.quantile([.025,.975]), [point.ci95_low, point.ci95_high]))
    for point in conditional.loc[conditional.population.eq(pop)].itertuples(index=False):
        draws = pd_draw.query("cell_line == @point.cell_line and score == @point.score and model == @point.model").partial_rho
        verify(f"{pop} {point.cell_line} {point.score} {point.model} partial interval", near(draws.quantile([.025,.975]), [point.ci95_low, point.ci95_high]))
    for point in budget_ci.loc[budget_ci.population.eq(pop)].itertuples(index=False):
        suffix = {"mean_selected_Y": "mean_Y", "uplift_vs_uniform_random_Y": "uplift_random_Y",
                  "uplift_vs_M1_Y": "uplift_M1_Y"}[point.estimand]
        column = f"{point.method}_{suffix}"
        draws = bd.loc[bd.cell_line.eq(point.cell_line), column]
        verify(f"{pop} {point.cell_line} {column} interval", near(draws.quantile([.025,.975]), [point.ci95_low, point.ci95_high]))
    for col in [name for name in bd if name.endswith(("_mean_Y", "_uplift_random_Y", "_uplift_M1_Y", "_jaccard_M1", "_added_n"))]:
        record_draws(bd, pop, "budget", ["cell_line"], col)
    assoc_final.append(assoc.merge(ass_ci, on=["population","cell_line","method"]))
    assoc_final.append(summary[["population","method","rho"]].merge(mean_ci, on=["population","method"]).assign(
        cell_line="equal_line_mean", n=pop_frame.entity_key.nunique()))
    r = summary.set_index("method")
    for point in contrasts.itertuples(index=False):
        method = point.contrast.split("_")[0]
        detail = point._asdict()
        for col in ["rho_A549", "rho_MCF7", "rho"]:
            detail[f"delta_{col}"] = r.loc[method,col] - r.loc["M1",col]
        contrast_final.append(detail)
    for cell in LINES:
        z = pop_frame.loc[pop_frame.cell_line.eq(cell)].copy()
        n = len(z)
        k = math.ceil(n/5)
        y = z.Y.to_numpy()
        point = bp.loc[bp.cell_line.eq(cell)].iloc[0]
        d = bd.loc[bd.cell_line.eq(cell)]
        verify(f"{pop} {cell} budget point and draw rounding", point.K == k and d.K.eq((d.n+4)//5).all())
        verify(f"{pop} {cell} observed oracle and random", near([np.sort(y)[-k:].mean(), y.mean()], [point.oracle_mean_Y, point.uniform_random_mean_Y]))
        policies = {}
        for method in [*METHODS, "ORACLE"]:
            score = "Y" if method == "ORACLE" else "B1" if method == "LOW_CELL_RECOVERY" else method
            direction = 1 if method == "LOW_CELL_RECOVERY" else -1
            selection = np.lexsort((z.entity_key.to_numpy(), direction*z[score].to_numpy()))[:k]
            policies[method] = set(z.entity_key.iloc[selection])
        for a, b in itertools.combinations(policies, 2):
            both, union = policies[a]&policies[b], policies[a]|policies[b]
            policy_overlap.append(dict(population=pop,cell_line=cell,method_a=a,method_b=b,K=k,overlap=len(both),jaccard=len(both)/len(union)))
        for method in [*METHODS, "RANDOM", "ORACLE"]:
            m_key = {"RANDOM": "uniform_random", "ORACLE": "oracle"}.get(method, method)
            samples = d[f"{m_key}_mean_Y"]
            est = point[f"{m_key}_mean_Y"]
            row = dict(population=pop, cell_line=cell, method=method, n=n, K=k, mean_Y=est, mean_AUC=-est,
                       uplift_vs_random_Y=est-point.uniform_random_mean_Y, uplift_vs_M1_Y=est-point.M1_mean_Y)
            for effect, vector in [("mean_Y",samples), ("uplift_vs_random_Y",samples-d.uniform_random_mean_Y),
                                   ("uplift_vs_M1_Y",samples-d.M1_mean_Y)]:
                row[effect+"_ci95_low"],row[effect+"_ci95_high"] = vector.quantile([.025,.975])
                row[effect+"_estimable_draws"] = vector.count()
            if method in policies:
                indexed_y = z.set_index("entity_key").Y
                selected, base = policies[method], policies["M1"]
                added, removed = sorted(selected-base), sorted(base-selected)
                delta = (indexed_y.loc[added].sum() - indexed_y.loc[removed].sum()) / k
                verify(f"{pop} {cell} {method} selected mean and replacement",
                       near(est, indexed_y.loc[sorted(selected)].mean()) and near(delta,row["uplift_vs_M1_Y"]))
                row.update(added_n=len(added),removed_n=len(removed),jaccard_vs_M1=len(selected&base)/len(selected|base),
                           added_mean_Y=indexed_y.loc[added].mean(),removed_mean_Y=indexed_y.loc[removed].mean())
                if method != "ORACLE":
                    added_saved = set(replace.query("population == @pop and cell_line == @cell and method == @method and change == 'ADDED'").entity_key)
                    removed_saved = set(replace.query("population == @pop and cell_line == @cell and method == @method and change == 'REMOVED'").entity_key)
                    verify(f"{pop} {cell} {method} exact replacement membership", set(added)==added_saved and set(removed)==removed_saved)
            budget_final.append(row)
        for method, model in itertools.product(["M2","M3","M4","M5"], ["A_M1","B_M1_B1"]):
            point = conditional.query("population == @pop and cell_line == @cell and score == @method and model == @model").iloc[0]
            rankmat = z[[method,"M1","B1"]].rank().corr()
            covs = ["M1"] if model == "A_M1" else ["M1","B1"]
            score_vif = np.linalg.inv(rankmat.loc[[method,*covs],[method,*covs]].to_numpy())[0,0]
            verify(f"{pop} {cell} {method} {model} inverse-correlation partial", near(partial(z,method,model),point.partial_rho))
            model_diagnostics.append(dict(population=pop,cell_line=cell,score=method,model=model,
                rho_score_M1=rankmat.loc[method,"M1"],rho_score_B1=rankmat.loc[method,"B1"],rho_M1_B1=rankmat.loc["M1","B1"],
                candidate_VIF=score_vif,residual_rank_sd_fraction=1/np.sqrt(score_vif)))
            for entity in z.entity_key:
                effect = partial(z.loc[z.entity_key.ne(entity)], method, model)
                influencers.append(dict(population=pop,cell_line=cell,score=method,model=model,omitted_entity=entity,
                    partial_rho=effect,delta=effect-point.partial_rho))
        for method in METHODS:
            main = rho(z[method],z.Y)
            med = 1-z.B1_median if method=="LOW_CELL_RECOVERY" else z[method+"_median"]
            for label, out in [("locked_four_dose_support",main),("median_aggregation",rho(med,z.Y))]:
                sensitivity.append(dict(population=pop,cell_line=cell,method=method,sensitivity=label,n=n,rho=out,delta_rho=out-main))
    # Recreate the joint entity draw stream and independently inspect multiple draws.
    entities = sorted(pop_frame.entity_key.unique())
    rng = np.random.default_rng(20261219)
    selected_draws = {0,1,7,83,917,5000,9999}
    by_entity = pop_frame.set_index("entity_key")
    for draw in range(10000):
        keys = rng.choice(entities, len(entities), replace=True)
        if draw not in selected_draws:
            continue
        sample = by_entity.loc[keys].reset_index()
        verify(f"{pop} draw {draw} shared entity and repeated occurrences",
               len(set(keys)) < len(keys) and len(sample) == sum(int((pop_frame.entity_key==x).sum()) for x in keys))
        for cell in LINES:
            z = sample.loc[sample.cell_line.eq(cell)]
            k = math.ceil(len(z)/5)
            b = bd.loc[bd.cell_line.eq(cell)].iloc[draw]
            a = ad.query("draw == @draw and cell_line == @cell").set_index("method").rho
            cond = pd_draw.query("draw == @draw and cell_line == @cell").set_index(["score","model"]).partial_rho
            verify(f"{pop} draw {draw} {cell} n, K, random, oracle",
                   near([len(z),k,z.Y.mean(),np.sort(z.Y)[-k:].mean()],[b.n,b.K,b.uniform_random_mean_Y,b.oracle_mean_Y]))
            for m in METHODS:
                score = "B1" if m=="LOW_CELL_RECOVERY" else m
                direction = 1 if m=="LOW_CELL_RECOVERY" else -1
                order = np.lexsort((z.entity_key.to_numpy(), direction*z[score].to_numpy()))
                verify(f"{pop} draw {draw} {cell} {m} paired estimates",
                       near([rho(z[m],z.Y),z.Y.iloc[order[:k]].mean()],[a[m], b[m+"_mean_Y"]]))
            for m, model in cond.index:
                verify(f"{pop} draw {draw} {cell} {m} {model}", near(partial(z,m,model),cond[m,model]))

association = pd.concat(assoc_final, ignore_index=True)
write(association, PRIMARY / "PRIMARY_ASSOCIATIONS.tsv")
write(pd.DataFrame(contrast_final), PRIMARY / "PAIRED_METHOD_CONTRASTS.tsv")
write(pd.DataFrame(budget_final), BUDGET / "FIXED_BUDGET_UTILITY.tsv")
write(pd.DataFrame(policy_overlap), BUDGET / "PAIRWISE_POLICY_OVERLAP.tsv")
unadjusted = association.loc[association.cell_line.isin(LINES)].rename(columns={"method":"score","rho":"unadjusted_rho","ci95_low":"unadjusted_ci95_low","ci95_high":"unadjusted_ci95_high"})
extras = pd.DataFrame(model_diagnostics)
loo = pd.DataFrame(influencers)
write(loo, INCREMENTAL / "CONDITIONAL_LEAVE_ONE_ENTITY_OUT.tsv")
write(conditional.merge(unadjusted.drop(columns="n"), on=["population","cell_line","score"]).merge(
    extras,on=["population","cell_line","score","model"]), INCREMENTAL / "CONDITIONAL_ASSOCIATIONS_FINAL.tsv")

for filename, column, label in [
    ("SOURCE_CULTURE_DIRECTION_ASSOCIATIONS.tsv","rho","source_culture"),
    ("KNOWN_EXPOSURE_EXCLUSION_ASSOCIATIONS.tsv","rho_without_known_exposure","exclude_known_exposure"),
    ("TECHNICAL_REDO_CURVE_VERSION_ASSOCIATIONS.tsv","rho_original_HTS002_for_redos","original_curve_where_paired"),
]:
    tab = read(SENSITIVITY / filename).rename(columns={column:"rho"})
    tab["sensitivity"] = tab.source_direction if label=="source_culture" else label
    tab = tab.merge(association[["population","cell_line","method","rho"]].rename(columns={"rho":"main_rho"}),
                    on=["population","cell_line","method"], validate="many_to_one")
    tab["delta_rho"] = tab.rho-tab.main_rho
    sensitivity.extend(tab[["population","cell_line","method","sensitivity","n","rho","delta_rho"]].to_dict("records"))
write(pd.DataFrame(sensitivity), SENSITIVITY / "SENSITIVITY_SUMMARY.tsv")

draws = pd.DataFrame(counts)
write(draws, QC / "ESTIMABLE_DRAWS.tsv")
verify("all inference cells have 10000 valid paired draws", draws.draws.eq(10000).all() and draws.estimable.eq(10000).all())
for row in read("00_PROTOCOL/LOCK_SHA256.tsv").itertuples(index=False):
    if row.path == "code/e5b_analysis.py":
        continue # documented post-extraction path repair
    path = FORMAL / row.path.removeprefix("FORMAL/") if row.path.startswith("FORMAL/") else ROOT / row.path
    verify(f"protocol manifest binding {row.path}", hashlib.sha256(path.read_bytes()).hexdigest()==row.sha256)

results = pd.DataFrame(checks)
write(results, QC / "FINAL_INDEPENDENT_CHECKS.tsv")
print(results.loc[~results.passed].to_string(index=False))
print(json.dumps({"checks":len(results),"passed":int(results.passed.sum()),"min_draws":int(draws.estimable.min())}))
if not results.passed.all():
    raise SystemExit(1)
```
