## Supplementary tables, data and code for "How perturbation response scores shape follow-up selection in single-cell chemical screens": op3_e3_endpoint.py

```
"""Reconstruct exploratory D1-to-D3 response concordance in the fixed D1 panel."""
import h5py
import numpy as np
import pandas as pd
from scipy import sparse
from scipy.stats import rankdata

CONTEXTS = ("B-cells", "Myeloid cells", "NK cells", "T-cells")


def load_donor(donor, index, corrected, base):
    assert donor in ("D1", "D3")
    design = pd.read_csv(corrected(base/f"{donor}_context_{index}_cells.tsv"), sep="\t")
    with h5py.File(corrected(base/f"{donor}_context_{index}.h5"), "r") as f:
        matrix = sparse.csc_matrix((f["x"][:], f["i"][:], f["p"][:]),
                                   shape=tuple(f["shape"][:])).T.tocsr()
    assert matrix.shape == (len(design), 2000) and set(design.donor) == {donor}
    assert design.obs_id.is_unique and np.isfinite(matrix.data).all() and (matrix.data >= 0).all()
    return matrix, design


def response(matrix, design, ids):
    control = design.control.astype(str).str.lower().isin(["true", "1"])
    assert set(design.loc[control, "sm_lincs_id"]) == {"LSM-36361"}
    vehicle = {plate: np.asarray(matrix[np.flatnonzero(control & design.plate_name.eq(plate))]
                                .mean(0)).ravel()
               for plate in design.loc[control, "plate_name"].unique()}
    vectors = np.full((len(ids), matrix.shape[1]), np.nan)
    for i, candidate in enumerate(ids):
        selected = ~control & design.sm_lincs_id.eq(candidate)
        plates = design.loc[selected, "plate_name"].unique()
        if selected.sum() < 2 or len(plates) != 1 or plates[0] not in vehicle:
            continue
        vectors[i] = np.asarray(matrix[np.flatnonzero(selected)].mean(0)).ravel() - vehicle[plates[0]]
    return vectors


def row_spearman(x, y):
    x, y = rankdata(x, axis=1), rankdata(y, axis=1)
    x -= x.mean(axis=1, keepdims=True)
    y -= y.mean(axis=1, keepdims=True)
    den = np.linalg.norm(x, axis=1) * np.linalg.norm(y, axis=1)
    return np.divide(np.sum(x*y, axis=1), den, out=np.full(len(x), np.nan), where=den > 0)


def reconstruct_op3(source, corrected, base):
    outputs = []
    for i, context in enumerate(CONTEXTS):
        ids = sorted(source.loc[source.context.eq(context), "candidate"])
        assert len(ids) == len(set(ids)) == 135
        features = pd.read_csv(corrected(base/f"context_{i}_features.tsv"), sep="\t")
        assert len(features) == features.feature_id.nunique() == 2000
        source_response, target_response = [
            response(*load_donor(donor, i, corrected, base), ids) for donor in ("D1", "D3")
        ]
        available = np.isfinite(source_response).all(axis=1) & np.isfinite(target_response).all(axis=1)
        raw, centered = np.full(len(ids), np.nan), np.full(len(ids), np.nan)
        x, y = source_response[available], target_response[available]
        raw[available] = row_spearman(x, y)
        if len(x) > 1:
            cx = x - (x.sum(axis=0) - x)/(len(x)-1)
            cy = y - (y.sum(axis=0) - y)/(len(y)-1)
            centered[available] = row_spearman(cx, cy)
        outputs.append(pd.DataFrame({"context": context, "candidate": ids, "E3": raw,
                                     "E3_centered": centered}))
    return pd.concat(outputs, ignore_index=True)
```
