## Supplementary tables, data and code for "How perturbation response scores shape follow-up selection in single-cell chemical screens": policy_ranking.py

```
"""Source-only ranking and multiplicity-aware selections."""
from math import ceil
from pathlib import Path
import hashlib

import numpy as np
import pandas as pd
from scipy.stats import rankdata

CORE = ("B1", "M1", "M2", "M3", "M4", "M5")
BUDGETS = (.10, .20, .30, .40, .50)
IDENTIFIERS = ["dataset", "direction", "stratum", "context", "dose", "candidate", "compound"]
SOURCE_KEYS = ["dataset", "direction", "context", "dose", "candidate"]
SCREENS = ("sciPlex3", "OP3", "Tahoe")


def digest(path):
    with Path(path).open("rb") as stream:
        return hashlib.file_digest(stream, "sha256").hexdigest()


def read_tsv(path, **kwargs):
    return pd.read_csv(path, sep="\t", float_precision="round_trip", **kwargs)


def write_tsv(frame, path):
    path = Path(path)
    tmp = path.with_suffix(".tmp")
    frame.to_csv(tmp, sep="\t", index=False, na_rep="NA")
    tmp.replace(path)


def budget(n, fraction=.2):
    return ceil(n*fraction - 1e-12)


def policies(score_matrix, weights, dataset):
    """Return policy ordering scores; rows and columns are candidates and contexts."""
    if not np.isfinite(score_matrix).all():
        raise ValueError("A full policy requires complete source scores")
    return batch_policy_scores(score_matrix, np.asarray(weights, dtype=int)[None, :], dataset)[0]


def order_and_take(scores, weights, fraction=.2):
    """Lexical candidate tie order is implicit in the presorted input."""
    order = np.argsort(-np.asarray(scores), kind="stable", axis=-1)
    ordered_w = np.take_along_axis(weights, order, axis=-1)
    k = np.ceil(fraction*weights.sum(axis=-1)-1e-12).astype(int)
    before = np.cumsum(ordered_w, axis=-1) - ordered_w
    takes = np.minimum(np.maximum(k[..., None]-before, 0), ordered_w)
    assert (takes.sum(axis=-1) == k).all()
    return order, takes


def groups(frame):
    for (dataset, stratum), group in frame.groupby(["dataset", "stratum"], sort=True):
        yield dataset, stratum, group.sort_values(["candidate", "context"]).reset_index(drop=True)


def wide(group, field):
    return group.pivot(index="candidate", columns="context", values=field)


def rank_frame(frame, methods=CORE, fractions=BUDGETS):
    outputs = []
    for dataset, stratum, group in groups(frame):
        for method in methods:
            scores = wide(group, method)
            values = scores.to_numpy()
            table = pd.DataFrame({"dataset": dataset, "stratum": stratum,
                                  "direction": group.direction.iat[0],
                                  "candidate": scores.index, "method": method})
            w = np.ones(len(table), dtype=int)
            valid = np.isfinite(values).all()
            table["status"] = "COMPLETE" if valid else "INCOMPLETE_SCORE_SUPPORT"
            table["policy_score"] = policies(values, w, dataset) if valid else np.nan
            table["decision_rank"] = np.nan
            for fraction in fractions:
                table[f"selected_{round(100*fraction)}"] = False
            if valid:
                order = np.argsort(-table.policy_score.to_numpy(), kind="stable")
                table.loc[order, "decision_rank"] = np.arange(1, len(table)+1)
                for fraction in fractions:
                    table.loc[order[:budget(len(table), fraction)], f"selected_{round(100*fraction)}"] = True
            outputs.append(table)
    return pd.concat(outputs, ignore_index=True)


def batch_policy_scores(values, weights, dataset):
    """Rebuild ordering scores for jointly resampled compound multiplicities."""
    weights = np.asarray(weights, dtype=int)
    if dataset == "sciPlex3":
        assert values.shape[1] == 1
        return np.broadcast_to(values[:, 0], weights.shape)
    n = weights.sum(axis=1)
    less = values[:, None, :] > values[None, :, :]
    equal = values[:, None, :] == values[None, :, :]
    if dataset == "Tahoe":
        basis = (less + .5*equal).mean(axis=2)
        return np.round((weights @ basis.T - .5)/np.maximum(n[:, None]-1, 1), 12)
    twice_rank_centered = (2*less + equal).astype(float)
    percentiles = ((weights @ twice_rank_centered.transpose(1, 0, 2).reshape(len(values), -1)).reshape(
        len(weights), len(values), values.shape[1]) / (2*np.maximum(n[:, None, None], 1)))
    return percentiles.mean(axis=2)


def smoke_test():
    rng = np.random.default_rng(20261218)
    values = rng.integers(-2, 4, (13, 4))
    weights = rng.multinomial(13, np.full(13, 1/13), size=97)
    for dataset in ("OP3", "Tahoe"):
        batch = batch_policy_scores(values, weights, dataset)
        order, taken = order_and_take(batch, weights)
        for j, w in enumerate(weights):
            expanded = np.repeat(np.arange(len(w)), w)
            r = rankdata(values[expanded], axis=0)
            if dataset == "OP3":
                score = ((r-.5)/len(expanded)).mean(axis=1)
            else:
                score = np.round(((r-1)/(len(expanded)-1)).mean(axis=1), 12)
            expected = np.bincount(expanded[np.argsort(-score, kind="stable")[:budget(len(expanded))]],
                                   minlength=len(w))
            actual = np.zeros(len(w), int)
            actual[order[j]] = taken[j]
            assert np.array_equal(expected, actual), (dataset, j, expected, actual)
    assert budget(84) == 17 and budget(135) == 27
    print("RANK_AND_WEIGHTED_BUDGET_SYNTHETIC_PASS")


if __name__ == "__main__":
    smoke_test()
```
