## Supplementary tables, data and code for "How perturbation response scores shape follow-up selection in single-cell chemical screens": source_metrics_v2.py

```
"""Source-only shared-arm estimators. Supersedes sampling helpers for production.

Historical locked files are retained unchanged. This module is bound by the
append-only stage implementation receipt before production and outcome joins.
"""
import hashlib
import numpy as np
from scipy.stats import rankdata

SEED = 20261218
METHODS = ["M1", "M2", "M3", "M4", "M5", "S1", "S2"]


def seed_for(key, draw=0):
    return int.from_bytes(hashlib.sha256(f"{SEED}|{key}|{draw}".encode()).digest()[:8], "big")


def indices(n, size, key, draw):
    if size >= n:
        return np.arange(n)
    return np.random.default_rng(seed_for(key, draw)).choice(n, size, replace=False)


def squared_distances(a, b):
    a = np.asarray(a, dtype=np.float64)
    b = np.asarray(b, dtype=np.float64)
    return np.maximum(np.sum(a*a, axis=-1)[..., :, None] +
                      np.sum(b*b, axis=-1)[..., None, :] -
                      2 * (a @ np.swapaxes(b, -1, -2)), 0)


def gamma_from_vehicle(c, key):
    g = np.asarray(c[indices(len(c), min(256, len(c)), "BW|"+key, 0)], float)
    sq = squared_distances(g, g)
    upper = sq[np.triu_indices(len(g), 1)]
    median = np.median(upper)
    gamma = 1/(2*median) if np.isfinite(median) and median > 0 else np.nan
    return float(gamma), int(np.sum(upper == 0)), len(g)


def agreement(t, c, key):
    """Ten independent disjoint splits of already sampled arms, median rho.

    This explicitly defined source-resampling diagnostic uses a deterministic
    hash RNG. Frozen full-pool M2 remains supplied by each historical scorer.
    """
    values = []
    for split in range(10):
        ti = np.random.default_rng(seed_for("SPLIT_T|"+key, split)).permutation(len(t))
        ci = np.random.default_rng(seed_for("SPLIT_C|"+key, split)).permutation(len(c))
        ht, hc = len(t)//2, len(c)//2
        a = t[ti[:ht]].mean(0)-c[ci[:hc]].mean(0)
        b = t[ti[ht:]].mean(0)-c[ci[hc:]].mean(0)
        ra, rb = rankdata(a), rankdata(b)
        ra -= ra.mean()
        rb -= rb.mean()
        den = np.linalg.norm(ra)*np.linalg.norm(rb)
        values.append(np.dot(ra, rb)/den if den > 0 else np.nan)
    return float(np.median(values))


def metrics(t, c, gamma, include_agreement=False, key=""):
    t, c = np.asarray(t, float), np.asarray(c, float)
    n, m = len(t), len(c)
    if min(n, m) < 2:
        raise ValueError("Two cells required per arm")
    tc, tt, cc = squared_distances(t, c), squared_distances(t, t), squared_distances(c, c)
    np.fill_diagonal(tt, 0)
    np.fill_diagonal(cc, 0)
    dc, dt, dr = np.sqrt(tc), np.sqrt(tt), np.sqrt(cc)
    delta = t.mean(0)-c.mean(0)
    rms2 = np.mean(delta*delta)
    m3 = 2*dc.mean()-dt.sum()/(n*(n-1))-dr.sum()/(m*(m-1))
    m5 = 2*dc.mean()-dt.mean()-dr.mean()
    m4 = 2*np.sum(delta*delta)-2*np.var(t, axis=0, ddof=1).sum()/n-2*np.var(c, axis=0, ddof=1).sum()/m
    s1_direct = 2*tc.mean()-tt.mean()-cc.mean()
    s1_target = 2*t.shape[1]*rms2
    if abs(s1_direct-s1_target) > 1e-7:
        raise AssertionError("Squared V identity failed")
    s2 = np.nan
    if np.isfinite(gamma):
        kt, kc, kx = np.exp(-gamma*tt), np.exp(-gamma*cc), np.exp(-gamma*tc)
        np.fill_diagonal(kt, 0)
        np.fill_diagonal(kc, 0)
        s2 = kt.sum()/(n*(n-1))+kc.sum()/(m*(m-1))-2*kx.mean()
    return dict(M1=float(np.sqrt(rms2)), M2=agreement(t,c,key) if include_agreement else np.nan,
                M3=float(m3), M4=float(m4), M5=float(m5), S1=float(s1_direct),
                S2=float(s2), identity_error=float(abs(s1_direct-s1_target)))


def score_arms(t, c, treatment_key, reference_key, gamma):
    n_draws = 10 if max(len(t), len(c)) > 256 else 1
    values = []
    for draw in range(n_draws):
        ti = indices(len(t), min(len(t),256), "T|"+treatment_key, draw)
        ci = indices(len(c), min(len(c),256), "C|"+reference_key, draw)
        values.append(metrics(t[ti],c[ci],gamma))
    out = {method:float(np.mean([v[method] for v in values])) for method in METHODS if method != "M2"}
    out.update(draw_count=n_draws, identity_error=max(v["identity_error"] for v in values),
               cells_t=min(len(t),256), cells_c=min(len(c),256))
    return out


def resampling_scores(t, c, treatment_key, reference_key, gamma):
    nt, nc = min(32,int(.8*len(t))), min(32,int(.8*len(c)))
    if min(nt,nc) < 4:
        return np.full((100,len(METHODS)),np.nan)
    result = np.empty((100,len(METHODS)))
    for draw in range(100):
        ti = indices(len(t),nt,"E7T|"+treatment_key,draw)
        ci = indices(len(c),nc,"E7C|"+reference_key,draw)
        value = metrics(t[ti],c[ci],gamma,True,f"{treatment_key}|{draw}")
        result[draw] = [value[name] for name in METHODS]
    return result
```
