## Supplementary tables, data and code for "How perturbation response scores shape follow-up selection in single-cell chemical screens": stage_d_decisions.py

```
"""Fixed-budget decision outcomes and paired compound uncertainty."""
import argparse
from datetime import datetime, timezone
import json
from pathlib import Path

import numpy as np
import pandas as pd
from scipy.stats import rankdata, spearmanr, kendalltau

from policy_ranking import (BUDGETS, CORE, SOURCE_KEYS, batch_policy_scores, budget,
                            digest, groups, order_and_take, read_tsv, wide, write_tsv)

N_BOOT = 10_000
SEED = 20261216
FAMILY = ("M3", "M4", "M5")
EXPLORATORY_FAMILY_SIZE = 3 * 3 * 2
SECONDARY = ("E3", "E4")
ENDPOINTS = ("E1", "E3", "E4", "E3_centered")


def ratio(num, den):
    num, den = np.asarray(num, dtype=float), np.asarray(den, dtype=float)
    shape = np.broadcast_shapes(num.shape, den.shape)
    return np.divide(num, den, out=np.full(shape, np.nan), where=den > 0)


def finite_ci(draws, alpha=.05):
    draws = np.asarray(draws)
    samples = draws[np.isfinite(draws)]
    if not len(samples):
        return np.nan, np.nan, 0
    return *np.quantile(samples, [alpha/2, 1-alpha/2]), len(samples)


def matrix_coeff(scores, weights, dataset):
    """Average-tie ranks over expanded clusters, expressed on original candidates."""
    less = (scores[None, :] < scores[:, None]).astype(float)
    tie = (scores[None, :] == scores[:, None])
    return weights @ (less + .5*tie).T


def weighted_spearman(x, y, weights):
    mask = np.isfinite(x) & np.isfinite(y)
    if mask.sum() < 3:
        return np.full(len(weights), np.nan)
    w = weights[:, mask]
    a = matrix_coeff(x[mask], w, None)
    b = matrix_coeff(y[mask], w, None)
    n = w.sum(axis=1)
    a -= ratio((a*w).sum(axis=1), n)[:, None]
    b -= ratio((b*w).sum(axis=1), n)[:, None]
    return ratio((w*a*b).sum(axis=1), np.sqrt((w*a*a).sum(axis=1)*(w*b*b).sum(axis=1)))


def adjusted_beta(x, magnitude, y, weights):
    """Standardized coefficient of x, controlling for Magnitude."""
    mask = np.isfinite(x)&np.isfinite(magnitude)&np.isfinite(y)
    if mask.sum() < 4:
        return np.full(len(weights), np.nan)
    w = weights[:, mask]
    v = np.stack((x[mask], magnitude[mask], y[mask]), axis=1)
    n = w.sum(axis=1)
    means = ratio(w@v, n[:, None])
    centered = v[None, :, :] - means[:, None, :]
    cov = np.einsum("bni,bn,bnj->bij", centered, w, centered, optimize=True)
    s = np.sqrt(np.diagonal(cov, axis1=1, axis2=2))
    corr = ratio(cov, s[:, :, None]*s[:, None, :])
    return ratio(corr[:, 0, 2]-corr[:, 0, 1]*corr[:, 1, 2], 1-corr[:, 0, 1]**2)


def decisions_for_stratum(dataset, key, group, ranked, W, rng, methods):
    """Record point estimates, common-weight decisions and fixed-list contrast data."""
    ids = wide(group, "M1").index
    lookup = group.drop_duplicates("candidate").set_index("candidate")
    clusters = lookup.loc[ids, "compound"].to_numpy()
    w = W.loc[:, clusters].to_numpy()
    labels = wide(group, "E1").to_numpy(float)
    observed = np.sum(labels == 1, axis=1)
    missing = np.sum(~np.isfinite(labels), axis=1)
    ncontext = labels.shape[1]
    y = observed/ncontext
    endpoints = {"E1": y}
    for endpoint in ENDPOINTS[1:]:
        values = wide(group, endpoint).to_numpy(float)
        # Each candidate outcome uses the complete frozen context set.
        endpoints[endpoint] = values.mean(axis=1)
    points, membership, replacement, replacement_units = [], [], [], []
    stats, random_draws, assoc = {}, {}, []
    idxs = np.arange(len(ids))
    denom_cells = w.sum(axis=1)*0
    direction = str(group.direction.iat[0])
    fixed_scope = dict(dataset=dataset, stratum=key, direction=direction)
    selected20 = {}
    method_scores = {}
    for method in methods:
        ranks = ranked[ranked.method.eq(method)].set_index("candidate").reindex(ids)
        if ranks.status.ne("COMPLETE").any():
            continue
        scores = ranks.policy_score.to_numpy(float)
        method_scores[method] = scores
        fixed = np.argsort(ranks.decision_rank.to_numpy(), kind="stable")
        selected20[method] = fixed[:budget(len(ids))]
        reranked = batch_policy_scores(wide(group, method).to_numpy(float), w, dataset)
        for f in BUDGETS:
            k = budget(len(ids), f)
            take = fixed[:k]
            assert np.array_equal(np.sort(take), np.flatnonzero(ranks[f"selected_{round(100*f)}"]))
            order, mult = order_and_take(reranked, w, f)
            n_take = mult.sum(axis=1)
            w_fixed = w[:, take]
            per = {}
            for endpoint, values in endpoints.items():
                point = values[take]
                valid = np.isfinite(values)
                if endpoint != "E1" and (f != .2 or not valid.all()):
                    continue
                total = np.sum(mult*values[order], axis=1)
                fixed_total = w_fixed @ values[take]
                per[endpoint] = (total, n_take, fixed_total, w_fixed.sum(axis=1))
                points.append(dict(**fixed_scope, fraction=f, endpoint=endpoint, method=method,
                             candidates=len(ids), backgrounds=ncontext, wells=k, denominator=k*ncontext,
                             successes=int(observed[take].sum()) if endpoint=="E1" else np.nan,
                             missing=int(missing[take].sum()) if endpoint=="E1" else 0,
                             value=point.mean(), value_upper=(point.mean()+missing[take].sum()/(k*ncontext))
                             if endpoint=="E1" else point.mean()))
            stats[method, f] = per
        for i, candidate in enumerate(ids):
            membership.append(dict(**fixed_scope, candidate=candidate, method=method,
                              policy_score=scores[i], decision_rank=int(ranks.decision_rank.iloc[i]),
                              selected_20=bool(ranks.selected_20.iloc[i]), E1=y[i],
                              numerator=int(observed[i]), denominator=ncontext,
                              endpoint_missing=int(missing[i]), E3=endpoints["E3"][i], E4=endpoints["E4"][i]))
    for f in BUDGETS:
        k = budget(len(ids), f)
        all_order, all_mass = order_and_take(np.broadcast_to(y, w.shape), w, f)
        random_slots = all_mass.sum(axis=1)
        stats["R0", f] = {"E1": ((w@y)*ratio(random_slots, w.sum(axis=1)),
                                  random_slots, np.full(len(w), np.nan), denom_cells)}
        stats["REF", f] = {"E1": ((all_mass*y[all_order]).sum(axis=1),
                                   random_slots, np.full(len(w), np.nan), denom_cells)}
        best = np.argsort(-y, kind="stable")[:k]
        rlo = y.mean()
        points.extend([
            dict(**fixed_scope, fraction=f, endpoint="E1", method="R0", candidates=len(ids),
                 backgrounds=ncontext, wells=k, denominator=k*ncontext,
                 successes=observed.mean()*k, missing=missing.mean()*k,
                 value=rlo, value_upper=rlo+missing.mean()/ncontext),
            dict(**fixed_scope, fraction=f, endpoint="E1", method="REF", candidates=len(ids),
                 backgrounds=ncontext, wells=k, denominator=k*ncontext,
                 successes=int(observed[best].sum()), missing=int(missing[best].sum()),
                 value=y[best].mean(),
                 value_upper=np.sort(y+missing/ncontext)[-k:].mean()),
        ])
        if f == .2:
            random_draws[f] = np.asarray([observed[rng.choice(len(ids), k, replace=False)].sum()
                                          for _ in range(len(w))])
            for i, candidate in enumerate(ids):
                membership.append(dict(**fixed_scope, candidate=candidate, method="REF",
                                  policy_score=y[i], decision_rank=np.argsort(np.argsort(-y, kind="stable"))[i]+1,
                                  selected_20=i in best, E1=y[i], numerator=int(observed[i]),
                                  denominator=ncontext, endpoint_missing=int(missing[i])))
    base = np.isin(idxs, selected20["M1"])
    for method in methods:
        if method not in selected20:
            continue
        chosen = np.isin(idxs, selected20[method])
        a, r = chosen & ~base, base & ~chosen
        k = base.sum()
        assert a.sum() == r.sum()
        gain = (y[a].sum()-y[r].sum())/k
        assert np.isclose(gain, y[chosen].mean()-y[base].mean(), atol=1e-14)
        background = wide(group, "E1").fillna(0)
        for label, mask in {"Shared": chosen & base, "Added": a, "Removed": r,
                            "Neither": ~(chosen|base)}.items():
            for context, outcomes in [("decision_mean", y), *list(background.items())]:
                replacement.append(dict(**fixed_scope, method=method, reference="M1", context=context,
                                  membership=label, candidate_count=int(mask.sum()),
                                  E1_sum=outcomes[mask].sum(),
                                  E1_mean=outcomes[mask].mean() if mask.any() else np.nan,
                                  selected_wells=int(k), stratum_delta=gain,
                                  max_absolute_single_share=(np.max(np.abs(y[a|r]))/np.abs(y[a|r]).sum())
                                  if a.any() and np.abs(y[a|r]).sum()>0 else np.nan))
            for i in np.flatnonzero(mask):
                replacement_units.append(dict(**fixed_scope, method=method, candidate=ids[i],
                                         membership=label, E1=y[i], contribution=(
                                             y[i]/k if label=="Added" else -y[i]/k if label=="Removed" else 0)))
        for endpoint, values in endpoints.items():
            score = method_scores[method]
            mask = np.isfinite(values)
            if mask.sum()<3 or len(np.unique(values[mask]))<2:
                continue
            rho = weighted_spearman(score, values, w)
            rho0 = weighted_spearman(method_scores["M1"], values, w)
            beta = adjusted_beta(score, method_scores["M1"], values, w) if method != "M1" else None
            point = spearmanr(score[mask], values[mask]).statistic
            ref = spearmanr(method_scores["M1"][mask], values[mask]).statistic
            lo, hi, n = finite_ci(rho)
            dlo,dhi,dn = finite_ci(rho-rho0)
            b = adjusted_beta(score, method_scores["M1"], values, np.ones((1,len(score))))[0] if beta is not None else np.nan
            blo,bhi,_ = finite_ci(beta) if beta is not None else (np.nan,np.nan,0)
            assoc.append(dict(**fixed_scope, method=method, endpoint=endpoint, n=int(mask.sum()),
                       rho=point, rho_low=lo, rho_high=hi, rho_boot_n=n, rho_delta_M1=point-ref,
                       rho_delta_low=dlo, rho_delta_high=dhi, rho_delta_boot_n=dn,
                       adjusted_standardized_beta=b, adjusted_beta_low=blo, adjusted_beta_high=bhi))
    return dict(points=points, membership=membership, replacement=replacement, units=replacement_units,
                stats=stats, random=random_draws, assoc=assoc, contexts=ncontext)


def partial_endpoint_sensitivity(dataset, key, group, W, methods):
    """Reselect on complete outcomes only where a full policy is unobservable."""
    output = []
    for endpoint in ENDPOINTS[1:]:
        endpoint_wide = wide(group, endpoint)
        valid = endpoint_wide.notna().all(axis=1)
        if valid.all() or valid.sum() < 3:
            continue
        ids = endpoint_wide.index[valid]
        cohort = group[group.candidate.isin(ids)]
        lookup = cohort.drop_duplicates("candidate").set_index("candidate")
        weights = W.loc[:, lookup.loc[ids, "compound"]].to_numpy()
        y = endpoint_wide.loc[ids].mean(axis=1).to_numpy()
        k = budget(len(ids))
        baselines = {}
        for method in methods:
            x = wide(cohort, method).to_numpy(float)
            if np.isfinite(x).all():
                ordered = np.argsort(-batch_policy_scores(x, np.ones((1,len(ids)),dtype=int), dataset)[0],
                                     kind="stable")[:k]
                order, mass = order_and_take(batch_policy_scores(x, weights, dataset), weights)
                baselines[method] = y[ordered].mean(), ratio((y[order]*mass).sum(axis=1), mass.sum(axis=1))
        for method, (point, draw) in baselines.items():
            conditional = draw - baselines["M1"][1]
            lo, hi, n = finite_ci(conditional)
            output.append(dict(dataset=dataset, stratum=key, direction=group.direction.iat[0],
                               endpoint=endpoint, method=method, candidates=len(ids), full_candidates=len(valid),
                               selected_wells=k, outcome_value=point, delta_vs_M1=point-baselines["M1"][0],
                               conditional_ci_low=lo, conditional_ci_high=hi, bootstrap_n=n,
                               support_scope="Complete-endpoint subset with reselection"))
    return output


def aggregate_arrays(components, method, f, endpoint, use_symmetric):
    arrays = [d["stats"].get((method, f), {}).get(endpoint) for d in components]
    if not arrays or any(a is None for a in arrays):
        return None
    if use_symmetric:
        directions = {}
        for d, arr in zip(components, arrays):
            directions.setdefault(d["direction"], []).append(arr)
        return tuple(np.mean([ratio(sum(a[j] for a in v), sum(a[j+1] for a in v))
                                 for v in directions.values()], axis=0) for j in (0, 2))
    return tuple(ratio(sum(a[j] for a in arrays), sum(a[j+1] for a in arrays)) for j in (0, 2))


def finalize_screen(dataset, parts, point_rows, methods):
    """Group point and bootstrap summaries at the protocol's native decision units."""
    plan = []
    if dataset == "sciPlex3":
        keys = [p["stratum"].split("|") for p in parts]
        plan.append(("SYMMETRIC", "ALL", parts, True))
        for col, scope in enumerate(("direction", "cell_line", "dose")):
            for label in sorted({k[col] for k in keys}):
                plan.append((label, scope, [p for p,k in zip(parts,keys) if k[col]==label], col!=0))
        plan.extend((p["stratum"], "stratum", [p], False) for p in parts)
    else:
        plan.extend((p["direction"], "direction", [p], False) for p in parts)
    result, inference, random, draws = [], [], [], []
    for label, scope, grp, symmetric in plan:
        keys = {g["stratum"] for g in grp}
        base_group = point_rows[point_rows.stratum.isin(keys)]
        main = ((dataset=="sciPlex3" and label=="SYMMETRIC") or (dataset=="OP3" and label=="D1->D3")
                or (dataset=="Tahoe" and label=="6->14"))
        for (f, endpoint), subset in base_group.groupby(["fraction","endpoint"]):
            observed = {}
            for method, p in subset.groupby("method"):
                if p.stratum.nunique() != len(keys):
                    continue
                def estimate(column):
                    if symmetric:
                        return np.mean([np.average(g[column], weights=g.wells)
                                        for _, g in p.groupby("direction")])
                    return np.average(p[column], weights=p.wells)
                value = estimate("value")
                observed[method] = value
                result.append(dict(dataset=dataset, scope=scope, scope_value=label, primary=main and f==.2 and endpoint=="E1",
                     fraction=f, endpoint=endpoint, method=method, candidates=p.candidates.sum(),
                     decision_unit="stratified directional condition" if dataset=="sciPlex3" else "compound treatment well",
                     selected_wells=p.wells.sum(), successes=p.successes.sum(min_count=1),
                     denominator=p.denominator.sum(), outcome_value=value,
                     outcome_upper=estimate("value_upper"), missing=p.missing.sum()))
            if "M1" not in observed:
                continue
            for row in result[-len(observed):]:
                method = row["method"]
                row["delta_vs_M1"] = observed[method]-observed["M1"]
                row["delta_vs_random"] = observed[method]-observed.get("R0",np.nan)
                row["oracle_remaining_headroom"] = observed.get("REF",np.nan)-observed[method]
                row["delta_vs_M1_pp"] = 100*row["delta_vs_M1"] if endpoint=="E1" else np.nan
                row["delta_vs_random_pp"] = 100*row["delta_vs_random"] if endpoint=="E1" else np.nan
                row["oracle_remaining_headroom_pp"] = 100*row["oracle_remaining_headroom"] if endpoint=="E1" else np.nan
            # E1 at all prespecified budgets. E3/E4 use the original 20% quota.
            base = aggregate_arrays(grp, "M1", f, endpoint, symmetric)
            for method in observed:
                if base is None:
                    continue
                pair = aggregate_arrays(grp, method, f, endpoint, symmetric)
                if pair is None:
                    continue
                effect = pair[0]-base[0]
                fixed = pair[1]-base[1]
                dlo,dhi,n = finite_ci(effect)
                flo,fhi,nf = finite_ci(fixed)
                ulo,uhi,_ = finite_ci(pair[0])
                primary_family = main and f==.2 and endpoint=="E1" and method in FAMILY
                exploratory_family = main and f==.2 and endpoint in SECONDARY and method in FAMILY
                family_n = 9 if primary_family else EXPLORATORY_FAMILY_SIZE if exploratory_family else 0
                alo,ahi,_ = finite_ci(effect, .05/family_n) if family_n else (np.nan,np.nan,0)
                inference.append(dict(dataset=dataset, scope=scope, scope_value=label, fraction=f,
                           endpoint=endpoint, method=method, reference="M1", estimate=observed[method]-observed["M1"],
                           conditional_ci_low=dlo, conditional_ci_high=dhi, utility_ci_low=ulo, utility_ci_high=uhi,
                           fixed_list_ci_low=flo, fixed_list_ci_high=fhi, bootstrap_n=n, fixed_list_n=nf,
                           family="PRIMARY_E1_NINE" if primary_family else "EXPLORATORY_E3_E4_EIGHTEEN"
                           if exploratory_family else "UNADJUSTED_CONDITIONAL",
                           family_size=family_n, simultaneous_ci_low=alo, simultaneous_ci_high=ahi,
                           supported_direction_sign=bool((alo>0) or (ahi<0)) if family_n else np.nan))
                if main and f==.2:
                    draws.append(pd.DataFrame(dict(dataset=dataset, scope_value=label, endpoint=endpoint,
                          method=method, draw=np.arange(1,len(effect)+1), utility=pair[0],
                          delta_vs_M1=effect, fixed_list_delta=fixed)))
        k = base_group[(base_group.fraction==.2)&base_group.method.eq("M1")&base_group.endpoint.eq("E1")].denominator.sum()
        if k:
            def random_rate(parts):
                strata = {p["stratum"] for p in parts}
                size = base_group[(base_group.fraction == .2) & base_group.method.eq("M1")
                                  & base_group.endpoint.eq("E1") & base_group.stratum.isin(strata)]
                return sum(p["random"][.2] for p in parts) / size.denominator.sum()
            if symmetric:
                rv = np.mean([random_rate([p for p in grp if p["direction"] == direction])
                              for direction in {p["direction"] for p in grp}], axis=0)
            else:
                rv = random_rate(grp)
            rl,rh,rn = finite_ci(rv)
            expectation = next(r["outcome_value"] for r in result if r["dataset"]==dataset and r["scope"]==scope
                               and r["scope_value"]==label and r["fraction"]==.2 and r["method"]=="R0"
                               and r["endpoint"]=="E1")
            random.append(dict(dataset=dataset,scope=scope,scope_value=label, exact_expectation=expectation,
                     draws_mean=rv.mean(), selection_randomization_p025=rl,
                     selection_randomization_p975=rh, draws=rn, denominator=int(k)))
    return result,inference,random,draws


def smoke_test():
    from policy_ranking import rank_frame
    rng = np.random.default_rng(20261216)
    n = 23
    ids = [f"d{i:02}" for i in range(n)]
    W = pd.DataFrame(rng.multinomial(n, np.full(n,1/n), 101), columns=ids)
    frame = pd.DataFrame(dict(dataset="OP3", direction="D1->D3", stratum="D1->D3",
            context=np.tile(["B","NK","M","T"],n), candidate=np.repeat(ids,4), compound=np.repeat(ids,4)))
    for field in CORE:
        frame[field] = rng.integers(0,5,len(frame))
    for endpoint in ENDPOINTS:
        frame[endpoint] = rng.integers(0,2,len(frame)) if endpoint=="E1" else rng.normal(size=len(frame))
    ranking = rank_frame(frame)
    d = decisions_for_stratum("OP3", "D1->D3", frame, ranking, W, rng, CORE)
    d.update(stratum="D1->D3",direction="D1->D3")
    points, infer, random, draws = finalize_screen("OP3", [d], pd.DataFrame(d["points"]), CORE)
    main = pd.DataFrame(points).query("primary == True")
    assert set(main.method) == set(CORE)|{"R0","REF"}
    assert main.denominator.eq(20).all()
    assert main.query("method == 'REF'").outcome_value.iat[0] >= main.outcome_value.max()-1e-14
    assert len(pd.DataFrame(infer).query("family == 'PRIMARY_E1_NINE'"))==3
    assert np.isclose(next(r["exact_expectation"] for r in random),frame.E1.mean())
    print("SYNTHETIC_DECISION_PIPELINE_PASS")


def main(root):
    results = root/"03_BENCHMARK_RESULTS"
    source_path = root/"02_SOURCE_SCORES/CANDIDATE_LEVEL_SOURCE_SCORES.tsv"
    ranks_path = root/"02_SOURCE_SCORES/SOURCE_ONLY_RANKINGS.tsv"
    join_path = results/"CORRECTED_OUTCOMES_JOINED.tsv"
    receipt = json.loads((results/"OUTCOME_JOIN_RECEIPT.json").read_text())
    source_receipt_path = root/"02_SOURCE_SCORES/SOURCE_SCORE_FREEZE_RECEIPT.json"
    assert receipt["source_receipt_sha256"] == digest(source_receipt_path)
    assert receipt["joined_sha256"] == digest(join_path)
    source_receipt = json.loads(source_receipt_path.read_text())
    for path in (source_path, ranks_path):
        assert digest(path) == source_receipt["assets"][str(path.relative_to(root))]
    source = read_tsv(source_path)
    outcomes = read_tsv(join_path)
    frame = source.merge(outcomes, on=SOURCE_KEYS, validate="1:1")
    assert len(frame) == len(source) == len(outcomes) == 13426
    ranks = read_tsv(ranks_path)
    methods = CORE + ("S2",)
    scopes, intervals, randomization, bootstrap = [], [], [], []
    part_results, selection, replacements, units, associations, cluster_draws = [], [], [], [], [], []
    sensitivity = []
    for dataset, cohort in frame.groupby("dataset"):
        ids = sorted(cohort.compound.unique())
        rng = np.random.default_rng(SEED)
        W = pd.DataFrame(rng.multinomial(len(ids), np.full(len(ids), 1/len(ids)), N_BOOT), columns=ids)
        cluster_draws.append(pd.DataFrame({"dataset": dataset, "draw": np.arange(1,N_BOOT+1),
                                          "unique_compound_clusters": W.gt(0).sum(axis=1)}))
        r0 = np.random.default_rng(SEED+1)
        parts = []
        for _, key, g in groups(cohort):
            selected = ranks[(ranks.dataset==dataset)&(ranks.stratum==key)]
            part = decisions_for_stratum(dataset,key,g,selected,W,r0,methods)
            sensitivity.extend(partial_endpoint_sensitivity(dataset,key,g,W,methods))
            part.update(stratum=key,direction=g.direction.iat[0])
            parts.append(part)
            print("POLICY_STRATUM",dataset,key,flush=True)
        points = pd.DataFrame([row for p in parts for row in p["points"]])
        a,b,c,d = finalize_screen(dataset,parts,points,methods)
        scopes.extend(a); intervals.extend(b); randomization.extend(c); bootstrap.extend(d)
        part_results.append(points)
        for p in parts:
            selection.extend(p["membership"]); replacements.extend(p["replacement"])
            units.extend(p["units"]); associations.extend(p["assoc"])

    policy = pd.DataFrame(scopes)
    anchor = policy[policy.primary & policy.method.isin(["M1","M2"])]
    anchors = {"sciPlex3": (720,773,908), "OP3": (105,103,108), "Tahoe": (819,819,850)}
    replay = []
    for dataset, (m1,m2,den) in anchors.items():
        actual = anchor[anchor.dataset.eq(dataset)].set_index("method")
        a,b = actual.loc["M1"], actual.loc["M2"]
        replay.append(dict(dataset=dataset, expected_m1=m1, expected_m2=m2,
                      actual_m1=int(a.successes), actual_m2=int(b.successes), expected_denominator=den,
                      actual_denominator=int(a.denominator),
                      match=bool(a.successes==m1 and b.successes==m2 and a.denominator==den==b.denominator)))
    inference_path = root/"05_STATISTICAL_INFERENCE"
    output = {"FIXED_BUDGET_POLICY_COMPARISON.tsv": policy[policy.endpoint.eq("E1")],
              "MULTI_ENDPOINT_COMPARISON.tsv": policy, "STRATUM_OUTCOME_COUNTS.tsv": pd.concat(part_results),
              "CANDIDATE_LEVEL_SELECTION.tsv": pd.DataFrame(selection),
              "CANDIDATE_REPLACEMENT_DECOMPOSITION.tsv": pd.DataFrame(replacements),
              "CANDIDATE_REPLACEMENT_MEMBERSHIP.tsv": pd.DataFrame(units),
              "HISTORICAL_POLICY_REPLAY.tsv": pd.DataFrame(replay)}
    if sensitivity:
        output["PARTIAL_ENDPOINT_SUPPORT_SENSITIVITY.tsv"] = pd.DataFrame(sensitivity)
    for name, table in output.items():
        write_tsv(table, results/name)
    output = {"MULTIPLE_COMPARISON_RESULTS.tsv": pd.DataFrame(intervals),
              "PAIRED_BOOTSTRAP_DRAWS.tsv": pd.concat(bootstrap, ignore_index=True),
              "ALL_CANDIDATE_ASSOCIATIONS.tsv": pd.DataFrame(associations),
              "RANDOM_SELECTION_DISTRIBUTION.tsv": pd.DataFrame(randomization),
              "BOOTSTRAP_EFFECTIVE_CLUSTERS.tsv": pd.concat(cluster_draws, ignore_index=True)}
    for name, table in output.items():
        write_tsv(table, inference_path/name)
    assert all(r["match"] for r in replay), replay
    res = {"status":"PASS","timestamp_utc": datetime.now(timezone.utc).isoformat(),
           "seed":SEED,"bootstrap_draws":N_BOOT,"historical_replay":replay,
           "corrected_join_sha256":digest(join_path),"no_screen_pooling":True}
    (results/"FORMAL_EVALUATION_RECEIPT.json").write_text(json.dumps(res,indent=2)+"\n")
    print(anchor.to_string(index=False))


if __name__ == "__main__":
    parser = argparse.ArgumentParser()
    parser.add_argument("--root", type=Path)
    parser.add_argument("--test", action="store_true")
    args = parser.parse_args()
    smoke_test() if args.test else main(args.root)
```
