## Supplementary tables, data and code for "How perturbation response scores shape follow-up selection in single-cell chemical screens": tahoe_source_primitives.py

```
import hashlib
import numpy as np
import pandas as pd
from scipy import sparse
from scipy.stats import rankdata

HASH_KEY='TahoeNM220261217'

def id_hash(ids):
    return pd.util.hash_array(np.asarray(ids,dtype=object),hash_key=HASH_KEY,categorize=False)

def ordered(indices, hashes, ids, kind, seed):
    ix=np.asarray(indices,dtype=np.int64)
    salt=np.uint64(int.from_bytes(hashlib.sha256(f'{kind}|{seed}'.encode()).digest()[:8],'little'))
    with np.errstate(over='ignore'):
        h=hashes[ix]^salt
        h=(h^(h>>np.uint64(30)))*np.uint64(0xbf58476d1ce4e5b9)
        h=(h^(h>>np.uint64(27)))*np.uint64(0x94d049bb133111eb)
        h=h^(h>>np.uint64(31))
    return ix[np.lexsort((ids[ix],h))]

def key_seed(key):
    return int.from_bytes(hashlib.sha256(('20261217|'+key).encode()).digest()[:8],'little')

def normalize_counts(x):
    x=x.astype(np.float64)
    if np.any(~np.isfinite(x.data)) or np.any(x.data<0) or np.any(x.data!=np.floor(x.data)):
        raise ValueError('Counts must be finite nonnegative integers')
    lib=np.asarray(x.sum(axis=1)).ravel()
    if np.any(lib<=0):
        raise ValueError('Zero-library cell encountered')
    x.data=np.log1p(x.data*np.repeat(1e6/lib,np.diff(x.indptr)))
    return x,lib

def mean_groups(x, groups):
    lengths=np.array([len(g) for g in groups])
    if np.any(lengths==0):
        raise ValueError('Empty mean group')
    membership=sparse.csc_matrix((np.repeat(1/lengths,lengths),
        (np.concatenate(groups),np.repeat(np.arange(len(groups)),lengths))),shape=(x.shape[0],len(groups)))
    return np.asarray((x.T@membership).toarray()).T

def row_spearman(a,b,constant=-1.):
    a=np.atleast_2d(a); b=np.atleast_2d(b)
    ra=rankdata(a,axis=1,method='average'); rb=rankdata(b,axis=1,method='average')
    ra-=ra.mean(1,keepdims=True); rb-=rb.mean(1,keepdims=True)
    den=np.sqrt(np.sum(ra*ra,axis=1)*np.sum(rb*rb,axis=1))
    return np.divide(np.sum(ra*rb,axis=1),den,out=np.full(len(a),constant,dtype=float),where=den>0)

def rank_basis(values):
    # Each row is a compound and each column a background.
    v=np.asarray(values,float)
    if not np.isfinite(v).all():
        raise ValueError('Incomplete source score population')
    return np.mean((v[:,None,:]>v[None,:,:])+.5*(v[:,None,:]==v[None,:,:]),axis=2)

def aggregate_scores(values,weights=None):
    n=len(values)
    if n<2:
        raise ValueError('Insufficient candidate population')
    weights=np.ones(n) if weights is None else np.asarray(weights)
    return np.round((rank_basis(values)@weights-.5)/(weights.sum()-1),12)

def top_indices(scores,compounds,k):
    return np.lexsort((np.asarray(compounds),-np.asarray(scores)))[:k]

def budget(n,fraction=.2):
    return int(np.ceil(fraction*n-1e-12))

def weighted_policy(basis,weights,utilities,fraction=.2):
    # Compound columns are lexicographically sorted before entry.
    weights=np.atleast_2d(weights)
    ns=weights.sum(1)
    scores=(weights@basis.T-.5)/(ns[:,None]-1)
    order=np.argsort(-scores,axis=1,kind='stable')
    multiplicities=np.take_along_axis(weights,order,axis=1)
    k=np.ceil(fraction*ns-1e-12).astype(int)
    before=np.cumsum(multiplicities,axis=1)-multiplicities
    take=np.minimum(np.maximum(k[:,None]-before,0),multiplicities)
    vals=np.take_along_axis(np.broadcast_to(utilities,weights.shape),order,axis=1)
    assert np.all(take.sum(1)==k)
    return np.sum(take*vals,axis=1)/k

def missing_bounds(values,coeff):
    values=np.asarray(values); coeff=np.asarray(coeff)
    known=np.isfinite(values)
    center=np.dot(values[known],coeff[known])
    return center+np.minimum(coeff[~known],0).sum(),center+np.maximum(coeff[~known],0).sum()


def full_split_scores(x,tr,co,ids,hashes):
    response=mean_groups(x,[tr,co])
    full=response[0]-response[1]
    correlations=[]
    for split in range(1,11):
        t=ordered(tr,hashes,ids,'T',split)
        c=ordered(co,hashes,ids,'C',split)
        nt,nc=len(t)//2,len(c)//2
        v=mean_groups(x,[t[:nt],t[nt:],c[:nc],c[nc:]])
        correlations.append(row_spearman(v[0]-v[2],v[1]-v[3])[0])
    return full,float(np.sqrt(np.mean(full*full))),float(np.median(correlations))
```
