## Supplementary tables, data and code for "How perturbation response scores shape follow-up selection in single-cell chemical screens": METHODS_ENVIRONMENT_AND_CHRONOLOGY.md

Historical selection results were known on 16 December 2026. Source-only sciPlex3 scoring was specified on 17 December after this exposure. The focused five-method protocol was fixed on 18 December before its new full-cohort scores and endpoint joins, while the historical findings were known. The PRISM protocol was recorded on 19 December before its main numerical join and retained the stated historical exposure. The direct ordinary U–V comparison followed result inspection. Supplementary Notes 4 and 9 provide the sequence and interpretation limits. The NCI protocol was locked at 14:06:00.906600 UTC on 19 December 2026 before formal matched-outcome evaluation completed at 14:07:38.553606 UTC. Historical sciPlex3 and PRISM results were already known, and an incidental non-target NCI example appeared during source searching. Targeted matched outcomes remained unread before lock. Historical ONECONC 10 μM coverage summaries were derived after evaluation from locked members. This was retrospective staged evaluation.

Core computations used the recorded Bioconductor container replication-structure-bioc version 20261115. Its image identifier and package records are provided with the selected original analysis scripts. Derived tables, display code and executable presentation checks accompany the supplementary materials. These checks regenerate displays and verify table arithmetic and mathematical identities. Full raw-data recomputation requires the documented source datasets and compute environment.
