## Supplementary tables, data and code for "How perturbation response scores shape follow-up selection in single-cell chemical screens": README.md

# Reproducing figures and checking fixed lists

Work in a disposable extracted copy. Commands replace the specified outputs. Use the versions in ENVIRONMENT.md and keep the numbered directories together. Set TEMP and MPLCONFIGDIR to writable temporary locations. From the extracted root on Windows, run

    python 06_REPRODUCIBILITY/checks/check_aggregate_results.py --output "%TEMP%/nm2_aggregate"
    python 06_REPRODUCIBILITY/render.py ed2 ed3 ed4 ed5 ed6

The example uses Windows Command Prompt syntax. Each SVG contains editable text and paths. Edit the schematic drawing functions separately from the data plotting calls in render.py and extended.py. Use the figure names in PANEL_SOURCE_MAP.tsv, as input filenames reflect earlier figure numbering.

The aggregate check examines derived arithmetic and interval metadata. For the separate synthetic example and standard-library tests, follow exchange_check/README.md or extract NM2_FIXED_LIST_CHECKER_V1.zip. This tool compares supplied selections and outcomes. It does not process cells, generate rankings, optimize quotas or provide statistical inference.

The complete local edition also accepts the following command with the private inputs present.

    python 06_REPRODUCIBILITY/render.py fig1 fig2 fig3 fig4 ed1 ed2 ed3 ed4 ed5 ed6 ed7

The aggregate edition can regenerate Extended Data Figures 2–6. Main Figures 1–4 and Extended Data Figures 1 and 7 are shown in the article but also require local data for reconstruction. The hypothetical illustration in Extended Data Figure 7a explains exchange arithmetic. External assay records must be obtained from their providers. See DATA_ORIGINS.tsv and SOURCE_AVAILABILITY.tsv. Selected original scripts in historical/ document the earlier calculations and require their original inputs, mappings, runtime and directory structure. No expression analysis or historical resampling is needed for display verification.
