## Supplementary tables, data and code for "How perturbation response scores shape follow-up selection in single-cell chemical screens": render.py

```
from pathlib import Path
import os,json,sys,hashlib
src=Path(__file__).resolve().parent
out=src.parent;sd=out/'05_SOURCE_DATA';qc=out/'07_PI_REVIEW';tmp=Path(os.environ['TEMP'])
def read(p):return p.read_text(encoding='utf-8-sig')
def dump(p,d):p.write_text(json.dumps(d,ensure_ascii=False,indent=2),encoding='utf8')
def sha(p):return hashlib.sha256(p.read_bytes()).hexdigest()
def obj(p):return json.loads(read(p))

import re
import pandas as pd, numpy as np, matplotlib as mpl
mpl.use("Agg")
import matplotlib.pyplot as plt
from matplotlib.patches import Rectangle,Ellipse,FancyBboxPatch,Polygon,Arc
from matplotlib.colors import LinearSegmentedColormap
import pymupdf as fitz
from PIL import Image
from functools import lru_cache
idx=dict(zip('COPNW',['CANDIDATE_LEVEL_SELECTION','CORRECTED_OUTCOMES_JOINED','AGGREGATED_SOURCE_SCORES_WITH_PHENOTYPE','MATCHED_MEMBERSHIP_AND_RESULTS','MATCHED_DESIGN_COEFFICIENTS']))
@lru_cache(None)
def r(k):
 p=sd/'local_PI_only'/(idx[k]+'.tsv') if k in idx else sd/(k+'.tsv')
 if (qc/'binding.json').exists():assert sha(p)==obj(qc/'binding.json')['sources'][p.name]
 return pd.read_csv(p,sep='\t',low_memory=False)
blue,orange,green,purple,gold,shared,det,miss,nav,grey=obj(src/'style_family.json')['colors']
light='#DFE8ED';teal='#08787A';pale='#D8F1ED';white='#FFFFFF'
ms=['M1','M2','M3','M4','M5']; labs=['RMS','Agreement','U','Squared U','V'];cols=[blue,orange,green,purple,gold]
names=dict(zip(ms+['B1','R0','REF'],labs+['Cell support','Random','Oracle']))
colors=dict(zip(names,cols+[grey,'#9DAEB9',nav]))
ds=['sciPlex3','OP3','Tahoe'];lines=['A549','MCF7'];ctx=['B-cells','Myeloid cells','NK cells','T-cells']
cmap=LinearSegmentedColormap.from_list('marine',['#F4F8FA','#BBE5E0','#54B9B3','#097780','#153B62'])
plt.rcParams.update({'font.family':'Arial','font.size':7.5,'axes.titlesize':8.5,'axes.labelsize':8,'axes.spines.top':False,'axes.spines.right':False,'pdf.fonttype':42,'svg.fonttype':'none','text.color':nav,'axes.labelcolor':nav,'axes.linewidth':.55,'axes.edgecolor':grey,'xtick.color':grey,'ytick.color':grey,'xtick.major.size':2.2,'ytick.major.size':2.2,'xtick.major.width':.5,'ytick.major.width':.5,'xtick.major.pad':2,'ytick.major.pad':2,'lines.linewidth':1.1,'svg.hashsalt':'nm2'})
def start(h):
 global f,H,base
 H=h;f=plt.figure(figsize=(180/25.4,h/25.4));base=ax(0,0,180,h);base.set(xlim=(0,180),ylim=(h,0));base.axis('off')
def ax(x,y,w,h):return f.add_axes([x/180,1-(y+h)/H,w/180,h/H])
def t(x,y,s,size=7.5,c=nav,ha='center',b=False,**kw):base.text(x,y,s,fontsize=size,color=c,ha=ha,va='center',weight='bold' if b else 'normal',**kw)
def head(l,x,y,s):t(x,y,l,11,nav,'left',True);t(x+6,y+.25,s,8.7,nav,'left',True)
def ln(x,y,u,v,c=light,w=.65,ls='-'):base.plot([x,u],[y,v],c=c,lw=w,ls=ls,solid_capstyle='round')
def box(x,y,w,h,c,e='none',lw=.45,rad=0):
 base.add_patch(FancyBboxPatch((x,y),w,h,boxstyle=f'round,pad=0,rounding_size={rad}',fc=c,ec=e,lw=lw) if rad else Rectangle((x,y),w,h,fc=c,ec=e,lw=lw))
def dot(x,y,a,c,e='none',h=None,lw=.55):
 base.add_patch(Ellipse((x,y),a,h or a,fc=c,ec=e,lw=lw))
def arr(x,y,u,v):base.annotate('',(u,v),(x,y),arrowprops=dict(arrowstyle='-|>',color=grey,lw=.9,shrinkA=0,shrinkB=0,mutation_scale=8))
def icon(x,y,kind,c=teal):
 if kind=='dish':
  box(x-7,y-1,14,4,'#C8DFED',grey,rad=1.7);dot(x,y-1,14,'#EFF9FB',grey,5)
  for i,j in [(-4,0),(-2,-.9),(1,.8),(3,-.7),(4.5,.3),(-2,.7),(0,-.5)]:dot(x+i,y-1+j,1.25,c,white,.98,.24)
 elif kind=='plate':
  box(x-7.6,y-4.3,15.2,8.6,'#EAF2F8',grey,rad=1.2)
  for i in range(6):
   for j in range(3):dot(x-5.75+i*2.3,y-2.35+j*2.35,1.68,c if (i+j)%3==1 else white,grey,lw=.28)
 elif kind=='cells':
  for i,j in [(-4,-1.8),(.5,-2.2),(4.4,.3),(-2,2.1),(1.9,2.7)]:
   dot(x+i,y+j,4.1,'#E6E2F5',purple,lw=.36);dot(x+i+.35,y+j,2.45,c)
 elif kind=='person':
  dot(x,y-2.5,4.7,c);box(x-4.3,y+.4,8.6,4.3,c,rad=1.8)
 elif kind=='mol':
  for xx in [x-2.1,x+2.1]:
   box(xx-3.5,y-2.5,7,5,'none',c,.95,2.4)
  ln(x-1,y,x+1,y,c,1.2)
 elif kind=='ranks':
  for i,w in enumerate([12,9,7,4]):box(x-6,y-4+i*2.35,w,1.55,c if i<2 else '#BFD2DE',rad=.46)
  ln(x-7,y+.28,x+7,y+.28,nav,.6,'--')
 elif kind=='split':
  for a,col in [(-3.6,blue),(3.6,c)]:
   dot(x+a,y,6.5,'#EDF6FA',col)
   for i in [-1,1]:
    for j in [-1,1]:dot(x+a+i*1.1,y+j*1.1,1.55,col)
def strip(coords,labels,types,cl,y=13):
 for i,(x,s,k,c) in enumerate(zip(coords,labels,types,cl)):
  icon(x,y,k,c);t(x,y+8.6,s,7.8,nav,b=True)
  if i:arr(coords[i-1]+10,y,x-10,y)
def zero(a):a.axvline(0,color='#91A5B2',ls='--',lw=.7,zorder=0)
def ci(a,y,lo,mid,hi,c,m='o'):
 a.plot([lo,hi],[y,y],c=c,lw=1.25,solid_capstyle='round');a.scatter(mid,y,s=18,c=c,marker=m,edgecolor=white,lw=.35,zorder=4)
def grid(a,axis='y'):a.set_axisbelow(True);a.grid(axis=axis,c=light,lw=.4)
def save(name):
 name=name.replace('Extended_Data_','Extended_Data_Figure_')
 path=out/('02_MAIN_FIGURES' if name.startswith('Figure') else '03_EXTENDED_DATA')/name
 path.parent.mkdir(exist_ok=True,parents=True)
 for txt in f.findobj(mpl.text.Text):
  size=txt.get_fontsize()
  txt.set_fontsize(8 if size>=11 else 7 if size>8 else 6.5)
 for a in f.axes[1:]:
  a.tick_params(labelsize=6.5)
  a.grid(False)
 for ext in ['pdf','svg','png']:f.savefig(path.with_suffix('.'+ext),dpi=600)
 # Express rotations about text anchors as equivalent translate + rotate.
 svg=path.with_suffix('.svg')
 def simple(m):
  x,y,u,v=m.groups()
  assert (x,y)==(u,v)
  return f'transform="translate({x} {y}) rotate(-90)"'
 svg.write_text(re.sub(r'x="([\d.]+)" y="([\d.]+)" transform="rotate\(-90 ([\d.]+) ([\d.]+)\)"',simple,svg.read_text(encoding='utf8')),encoding='utf8')
 (tmp/(name+'.html')).write_text('<!doctype html><meta charset="UTF-8">'+svg.read_text(encoding='utf8').split('<svg',1)[0].replace(svg.read_text(encoding='utf8').split('<svg',1)[0],'')+'<svg'+svg.read_text(encoding='utf8').split('<svg',1)[1],encoding='utf8')
 plt.close(f)
 with fitz.open(path.with_suffix('.pdf')) as doc:
  p=doc[0];p.get_pixmap(matrix=fitz.Matrix(1.7,1.7)).save(tmp/(name+'.png'))
  px=p.get_pixmap(dpi=96,colorspace=fitz.csGRAY);px.save(tmp/(name+'_gray.png'))
 print(name,flush=True)
def methodmatrix(x,y,d,w=6.4):
 for j,lab in enumerate(['RMS','Agr.','U','Sq. U','V']):
  t(x-1,y+(j+.5)*w,lab,7.5,grey,'right');t(x+(j+.5)*w,y+5*w+2.6,lab,7.5,grey)
  for i in range(j+1):
   v=1 if i==j else d.loc[(d.method==ms[j])&(d.reference==ms[i])|(d.method==ms[i])&(d.reference==ms[j]),'rho'].iat[0]
   box(x+i*w,y+j*w,w-.12,w-.12,light if i==j else cmap(np.clip((v-.5)*2,0,1)))
   t(x+(i+.5)*w,y+(j+.5)*w,'1' if i==j else (f'{v:.4f}'.lstrip('0') if w>7.3 else ('≈1' if v>.995 else f'{v:.2f}'.lstrip('0'))),7.5,white if i!=j and v>.794 else nav)
def paired(x,y):
 for xx,c in [(x-6,blue),(x+6,teal)]:
  box(xx-5,y-1,10,4,'#CFDEE8',grey,rad=1.5);dot(xx,y-1,10,'#EFF8FB',grey,4.5)
  for i,j in [(-2,-.2),(1,.4),(.15,-1),(2.7,-.4),(-1.4,.95)]:dot(xx+i,y-1+j,1.35,c,white,1,.25)
def glyph(x,y,k,c):
 if k=='paired':paired(x,y)
 elif k=='expr':
  for i in range(5):
   for j in range(4):box(x-9+i*1.8,y-3.5+j*1.8,1.54,1.55,[light,shared,teal,pale][(i*i+j+i*j)%4])
  for i,w in enumerate([7,5.5,4,2]):box(x+2,y-3.5+i*1.85,w,1.28,c)
 elif k=='cells4':
  for i in range(4):
   xx=x-9+i*6;dot(xx,y,5.4,'#E7E3F4',purple)
   for j in range(i%3+1):dot(xx+(j-i%3*.5)*1.2,y+.4*(-1)**j,2 if i%3 else 3.2,c)
 elif k=='pool':
  for i in [-1,1]:
   box(x+i*3-2.2,y-3.4,4.4,7.4,pale,grey,.45,1.8);box(x+i*3-2.6,y-4,5.2,1.2,grey)
   for u,v in [(-.65,-.9),(.56,.4),(-.65,1.8)]:dot(x+i*3+u,y+v,1.28,teal)
 elif k=='hold':
  icon(x,y,'plate',shared);dot(x-3.45,y,2.3,white,orange,lw=.8);ln(x-3.1,y-.4,x+.1,y-4.8,orange,1.1);dot(x+.5,y-5.3,1.2,orange)
 elif k=='shuffle':
  icon(x,y,'split',c);arr(x-3,y-4,x+3,y-4);arr(x+3,y+4,x-3,y+4)
 elif k=='scores':
  for i,col in enumerate(cols):dot(x-5+i*2.5,y,2.05,col)
 elif k=='split2':
  icon(x-6,y,'split',teal);arr(x+1.5,y,x+5,y);dot(x+8,y,5.3,pale,teal);ln(x+6.6,y,x+7.6,y+1.2,teal,1);ln(x+7.6,y+1.2,x+9.7,y-1.3,teal,1)
 else:icon(x,y,k,c)
def flow(xs,titles,subs,kinds,co,y=12):
 for j,(x,k) in enumerate(zip(xs,kinds)):
  glyph(x,y,k,co[j]);t(x,y+7,titles[j],8.3,b=True)
  if subs[j]:t(x,y+11.2,subs[j],c=grey)
  if j:arr(xs[j-1]+12,y,x-14,y)
def fig1():
 start(223);head('a',2,4,'Selection and evaluation in separate sciPlex3 cultures')
 flow([20,65,110,156],['Source culture','Response scoring','Top 20% within strata','Other culture'],['Treatment and vehicle','Single-cell profiles','37 or 38 slots per stratum','Split-half detection'],['paired','expr','ranks','split2'],[blue,blue,blue,teal],11)
 t(177,4,'24 strata   ·   908 slots per score',8,grey,'right',True)
 ln(2,26,178,26);head('b',2,30,'Rank correlations across screens');t(177,30,'U versus squared U     ·     rank correlation and shared selections',7.5,grey,'right')
 for i,d in enumerate(ds):
  x=16+59*i;z=r('U_U_PRIMARY_SELECTION_SUMMARY').query('dataset==@d').iloc[0]
  t(x+16,36,d,8.2,nav,b=True);methodmatrix(x,40,r('Fig1d_f_rank_correlations').query('dataset==@d'),7.2)
  q=r('Fig1d_f_rank_correlations').query("dataset==@d and method in ['M3','M4'] and reference in ['M3','M4']").rho.iat[0]
  t(x+29,42,f'ρ = {q:.6f}',7.5,nav,b=True)
  box(x+19,45,20,1.65,light);box(x+19,45,20*z.shared/z.quota,1.65,teal)
  t(x+29,49.5,f'{z.shared}/{z.quota} shared',7.5,nav)
  box(x+14.43,61.65,6.97,6.92,'none',teal,.95)
 C=r('C').query("dataset=='sciPlex3' and method in ['M1','M5']").copy()
 C['k']=C.groupby(['stratum','direction','method']).selected_20.transform('sum')
 assert set(C.k)=={37,38} and ((C.decision_rank<=C.k)==C.selected_20).all()
 C['offset']=C.decision_rank-C.k
 u,v=[C[C.method==m].set_index(['stratum','direction','candidate']).sort_index() for m in ('M1','M5')]
 assert u.index.equals(v.index) and u.E1.equals(v.E1)
 x,y=u.offset,v.offset;only=[(x<=0)&(y>0),(x>0)&(y<=0)]
 assert len(u)==4486 and [int(u.E1[s].sum()) for s in only]==[46,27] and u.E1[(x<=0)&(y<=0)].sum()==674
 g=pd.DataFrame(dict(x=x,y=y)).value_counts().reset_index(name='n')
 head('c',2,86,'4,486 directional records · 188 compound clusters');head('d',93,86,'Selection boundary · 108 exclusive slots')
 for i,(pos,lim,ticks) in enumerate([(16,(-41,156),[-25,0,50,100,150]),(107,(-22,22),[-20,-10,0,10,20])]):
  a=ax(pos,92,65,65);a.set(xlim=lim,ylim=lim,xticks=ticks,yticks=ticks,xlabel='RMS rank − stratum quota',ylabel='Euclidean V rank − stratum quota')
  a.plot(lim,lim,lw=.65,c='#B0BFCB',zorder=0)
  a.axvline(.5,c=grey,lw=.65,ls='--');a.axhline(.5,c=grey,lw=.65,ls='--')
  if not i:
   a.add_patch(Rectangle((-22,-22),44,44,fc='none',ec=nav,lw=.8));a.annotate('See d',(22,-22),(48,-28),arrowprops=dict(arrowstyle='-',color=nav,lw=.55),ha='left',va='center')
  for j,(cond,c) in enumerate([((g.x>0)&(g.y>0),'#ADBFCA'),((g.x<=0)&(g.y<=0),grey),((g.x<=0)&(g.y>0),blue),((g.x>0)&(g.y<=0),gold)]):
   h=g[cond];a.scatter(h.x,h.y,s=h.n*([1.4]*4 if not i else [6]*4)[j],c=c,alpha=.68 if j<2 else .94,linewidths=0)
  if i:
   for xx,yy,lab,col in [(-20,19,'RMS only · 54',blue),(5,-19,'V only · 54',gold),(-20,-3,'Shared',nav),(10,3,'Neither',grey)]:a.text(xx,yy,lab,color=col,weight='bold',ha='left',bbox=dict(fc='white',ec='none',pad=.3,alpha=.72))
  else:
   a.text(.31,.91,'Rank ρ = 0.983',transform=a.transAxes,weight='bold')
   a.text(.94,.037,'854 shared slots',ha='right',transform=a.transAxes)
   a.text(.94,.395,'Records per point',transform=a.transAxes,ha='right',color=grey)
   for j,n in enumerate([1,5,15]):
    a.scatter(.65+.12*j,.335,s=1.4*n,c=grey,lw=0,transform=a.transAxes)
    a.text(.65+.12*j,.265,str(n),ha='center',transform=a.transAxes)
   a.text(.94,.133,'24 strata · 908 slots',transform=a.transAxes,ha='right',color=grey)
 assert len(g)==3012 and g.n.max()==15
 assert len(set(u.index.get_level_values('stratum')))==24
 for s in only:assert s.sum()==54 and max(x[s].abs().max(),y[s].abs().max())<=22
 head('e',2,174,'Detection in exclusive slots');head('f',86,174,'Yield differences versus RMS · simultaneous 95% CIs')
 for j,(s,c,lab) in enumerate(zip(only,[blue,gold],['RMS','V'])):
  z=[u,v][j][s].reset_index().sort_values(['stratum','direction','decision_rank']);yy=181+15*j
  t(3,yy+3,lab,8,c,'left',True)
  for i,k in enumerate(z.E1):dot(13+i%18*2.87,yy+(i//18)*3,2.18,c if k else white,c)
  t(66,yy+3,f'{int(z.E1.sum())}/54',8.2,c,'left',True)
 t(3,206,'Filled = detected     Open = missed     ·     674 shared detections',7.5,grey,'left')
 t(3,212,'RMS 720 vs V 701   ·   19 fewer detections with V',9,nav,'left',True);t(3,218,'V minus RMS    −2.093 pp    [−3.736, −0.330]',8,nav,'left',True)
 for j,d in enumerate(ds):
  a=ax(108+j*24,185,21,22);zero(a);t(118.5+j*24,181,d,8,b=True)
  for i,m in enumerate(ms[2:]):
   z=r('Fig4c_method_contrasts').query('dataset==@d and method==@m').iloc[0]
   if not j and i==2:a.axhspan(1.54,2.46,color='#FBF0D8',zorder=-1)
   ci(a,i,z.simultaneous_ci_low*100,z.estimate*100,z.simultaneous_ci_high*100,colors[m])
  a.set(xlim=(-5.45,5.45),ylim=(2.5,-.5),yticks=range(3),yticklabels=labs[2:] if not j else [],xticks=[-5,0,5]);a.tick_params(axis='y',length=0);a.spines.left.set_visible(False)
 t(143,216,'Yield difference (percentage points)',8)
 save('Figure_1')

def fig2():
 start(210);head('a',2,4,'OP3 selection at a fixed budget')
 flow([15,50,86,121,158],['Donor 1','135 treatment wells','27 selected wells','Donor 3','Four backgrounds'],['Source','Rank by score','Fixed quota','Evaluation','B, myeloid, NK and T'],['person','plate','ranks','person','cells4'],[blue,teal,orange,teal,purple],11)
 ln(2,26,178,26);head('b',2,30,'All 135 treatment wells');t(177,30,'76/135 wells at 100%    ·    rings mark selected wells',7.5,grey,'right')
 C=r('C').query("dataset=='OP3' and method in ['M1','M2']").copy()
 for i,m in enumerate(ms[:2]):
  z=C[C.method==m];co=cols[i];a=ax(16+i*89,42,70,37);grid(a)
  assert len(z)==135 and z.selected_20.sum()==27 and (z.E1==1).sum()==76
  for k in [False,True]:
   g=z[z.selected_20==k].groupby(['policy_score','E1']).size().reset_index(name='n')
   a.scatter(g.policy_score,g.E1,s=g.n*7,c=co if k else '#859FB4',alpha=.9 if k else .62,lw=0)
   if k:a.scatter(g.policy_score,g.E1,s=g.n*19,fc='none',ec=co,lw=.6)
  a.set(xlim=(-.03,1.035),ylim=(-.09,1.09),xticks=np.arange(0,1.01,.25),yticks=np.arange(0,1.01,.25),yticklabels=['0','25','50','75','100'],xlabel=labs[i]+' score',ylabel='Detected backgrounds (%)' if not i else '')
  q=r('Fig4e_all_candidate_associations').query("dataset=='OP3' and endpoint=='E1' and method==@m").iloc[0]
  t(51+89*i,37,f'{labs[i]}     ρ = {q.rho:.3f}   [{q.rho_low:.3f}, {q.rho_high:.3f}]',8.3,co,b=True)
 t(90,94,f'Paired difference in ρ   +{q.rho_delta_M1:.3f}   [{q.rho_delta_low:.3f}, {q.rho_delta_high:.3f}]',8,nav,b=True)
 ln(2,99,178,99);head('c',2,104,'Detection in the 33 distinct selected wells')
 box(122,102.5,3,3,'#8DD3C7');t(127,104,'Detected',ha='left');box(148,102.5,3,3,nav);t(149.5,104,'×',8,white);t(153,104,'Missed',ha='left')
 u,v=[C[(C.method==m)&C.selected_20].sort_values('decision_rank').set_index('candidate') for m in ms[:2]]
 O=r('O').query("dataset=='OP3' and direction=='D1->D3'").pivot(index='context',columns='candidate',values='E1').loc[ctx]
 assert np.allclose(O[u.index].mean(),u.E1) and np.allclose(O[v.index].mean(),v.E1)
 x=24;w=4.53
 for j,s in enumerate(['B cells','Myeloid','NK cells','T cells']):t(22,119.9+j*5.6,s,ha='right')
 head('d',2,144,'Detected')
 for i,(z,col,lab) in enumerate(zip([u[~u.index.isin(v.index)],u[u.index.isin(v.index)],v[~v.index.isin(u.index)]],[blue,teal,orange],['RMS only','Shared','Agreement only'])):
  n=len(z);mid=x+n*w/2;d=O[z.index].to_numpy();assert d.shape==(4,[6,21,6][i]) and d.sum()==[24,81,22][i]
  t(mid,111,lab+f' ({n})',7.5,col,b=True);box(x,114.8,n*w-.25,1.55,col if i!=1 else shared)
  if i==1:
   for rk in [4,23]:
    jj=np.flatnonzero(z.decision_rank.values==rk)[0];xx=x+(jj+.5)*w;t(xx,112,'RMS rank '+str(rk),b=True);ln(xx,114,xx,116.7,nav,1)
  for j,k in np.ndindex(d.shape):
   xx=x+w*k;yy=117+j*5.6;box(xx,yy,w-.23,5.3,'#8DD3C7' if d[j,k] else nav)
   if not d[j,k]:t(xx+2.15,yy+2.55,'×',10,white,b=True)
  box(x,139.5,n*w-.23,.68,col);t(mid,144,f'{d.sum():.0f}/{d.size}',9,col,b=True)
  x+=n*w+1.7
 for x1,x2,y,col,lab in [(24,148,148,blue,'RMS   105/108'),(52.88,176.4,154,orange,'Agreement   103/108')]:
  ln(x1,y-1.5,x1,y,col);ln(x2,y-1.5,x2,y,col);ln(x1,y,x2,y,col)
  t((x1+x2)/2,y,lab,8,col,b=True,bbox=dict(fc=white,ec='none',pad=1.7))
 ln(2,158,178,158);head('e',2,163,'Exchange versus RMS');head('f',98,163,'Agreement yield versus RMS')
 t(10,170,'Screen',b=True);t(38,170,'Fraction replaced',b=True);t(66,170,'Removed',b=True);t(86,170,'Added',b=True);t(105,170,'Δ (pp)',b=True);t(141,170,'Pointwise conditional 95% CI',b=True)
 a=ax(115,174,58,22);zero(a);a.set(xticks=[-10,-5,0,5,10],xlim=(-10,10),ylim=(2.5,-.5),yticks=[],xlabel='Yield difference (percentage points)');a.spines.left.set_visible(False)
 for i,d in enumerate(ds):
  z=r('SELECTION_EXCHANGE_VERIFIED').query("dataset==@d and method=='M2'").iloc[0];yy=174+(i+.5)*22/3
  t(3,yy,d,8,nav,'left',True);ln(22,yy,42,yy,light,1.6);base.scatter([22+20*z.added/z.slots],[yy],s=23,c=orange,zorder=3);t(44,yy,f'{z.added}/{z.slots}',ha='left')
  t(66,yy,f'{z.removed_successes:.0f}/{z.added_measurements}');t(86,yy,f'{z.added_successes:.0f}/{z.added_measurements}')
  q=r('Fig4c_method_contrasts').query("dataset==@d and method=='M2'").iloc[0];ci(a,i,100*q.conditional_ci_low,100*q.estimate,100*q.conditional_ci_high,orange);t(104,yy,format(q.estimate*100,'+.3f').replace('-','−') if q.estimate else '0.000',b=True)
 t(3,202,'Exchange scale   0–100%     Counts show detections.',c=grey,ha='left')
 save('Figure_2')
def sw(a,xx,y,c):
 # horizontal offsets resolve collisions without altering the observed ordinate
 pts=[]
 for v in sorted(y,reverse=True):
  for j in range(101):
   u=xx+(.023*((j+1)//2)*(-1)**j)
   if all(((u-h)/.022)**2+((v-k)/.011)**2>=1 for h,k in pts):break
  pts.append((u,v))
 a.scatter(*np.array(pts).T,s=2.1,c=c,edgecolors='none')

def fig3():
 start(209);head('a',2,4,'OP3 · held-out DMSO well');t(93,4,'sciPlex3 · two vehicle wells on one plate',8.6,nav,'left',True)
 for j in range(2):
  xs=[13+90*j,35+90*j,57+90*j,78+90*j]
  for i,x in enumerate(xs):
   glyph(x,14,[['hold','cells','pool','scores'],['split','cells','shuffle','scores']][j][i],purple if i==1 else teal)
   if i:arr(xs[i-1]+8.1,14,x-8.1,14)
   t(x,22,[['Query well','Other wells','Matched null','Five scores'],['Well pair','16 per arm','Relabel pool','Five scores']][j][i],b=True)
  t(45+j*90,29,['Query excluded from both pools   ·   20 observed and 399 null draws','Pooled cells   ·   999 conditional label permutations'][j],c=grey)
 ln(89.5,9,89.5,30);ln(2,34,178,34)
 head('b',2,39,'OP3 · minimum percentile across five scores');head('c',100,39,'OP3 · individual scores')
 z=r('Fig2b_OP3_well_context_diagnostics');ids=z.physical_well_id.unique()
 assert len(ids)==16 and z.core_five_evaluable.sum()==56 and z.core5_all_exceed.sum()==42
 for j,s in enumerate(['B cells','Myeloid','NK cells','T cells']):t(18,57+j*5,s,ha='right')
 for i,k in enumerate(ids):
  data=z[z.physical_well_id==k].set_index('context').loc[ctx];x=19+i*4.65+1.5*(i//8)
  if i%8==0:t(x+18.5,46,'Plate '+data.plate.iloc[0][-3:],8,b=True)
  t(x+2.2,51,data.well.iloc[0])
  for j,(_,q) in enumerate(data.iterrows()):
   yy=54.6+j*5;v=q.core5_minimum_percentile;box(x,yy,4.48,4.8,cmap((v-.5)*2) if pd.notna(v) else light)
   if not q.core_five_evaluable:ln(x+.7,yy+4,x+3.8,yy+.8,grey,.75)
   elif q.core5_all_exceed:dot(x+2.25,yy+2.4,2.5,'none',white,lw=.85)
 for j in range(100):box(19+j*.54,79,.77,2.4,cmap(j/99))
 for j,s in enumerate(['0.50','0.75','1.00']):t(19+27*j,85,s)
 dot(6,92,3.8,nav);dot(6,92,2.3,'none',white);t(10,92,'All five > 0.95',ha='left');box(46,90,4,4,light);ln(46.5,93.5,49.5,90.5,grey);t(52,92,'Not evaluable',ha='left')
 t(4,102,'42/56 evaluable contexts across 15/16 wells',8.2,teal,'left',True)
 a=ax(116,47,60,51);grid(a);a.axhline(.95,c=nav,ls='--',lw=.7)
 for i,m in enumerate(ms):sw(a,i,z[m+'_median_percentile'].dropna(),cols[i])
 a.set(xlim=(-.52,4.52),ylim=(.50,1.025),xticks=range(5),xticklabels=['RMS','Agr.','U','Sq. U','V'],ylabel='Median empirical percentile',yticks=[.5,.6,.7,.8,.9,.95,1])
 b=ax(116,111,60,16);grid(b)
 for i,m in enumerate(ms):
  vals=z[m+'_median_percentile'].dropna()
  v=vals[vals>=.98].sort_values(ascending=False).values
  b.scatter(i+np.array([(.023*((j+1)//2)*(-1)**j) for j in range(len(v))]),v,s=1.35,c=cols[i],lw=0)
 b.set(xlim=(-.52,4.52),ylim=(.979,.002+1),xticks=[],yticks=[.98,.99,1])
 a.add_patch(Rectangle((-.5,.98),5,.024,fc='none',ec=nav,lw=.55))
 ln(176,49,178,49,nav,.55);ln(178,49,178,127,nav,.55);ln(176,127,178,127,nav,.55)
 t(4,114,'Enlarged range   0.98–1.00',8,nav,'left',True);t(4,124,'At 1.00',7.5,grey,'left')
 for i,m in enumerate(ms):
  t(30+14*i,119,['RMS','Agr.','U','Sq. U','V'][i],c=cols[i])
  t(30+14*i,124,f"{(z[m+'_median_percentile']==1).sum()}/56",b=True)
 ln(2,134,178,134);head('d',2,139,'sciPlex3 · empirical percentiles in 48 same-plate pairs');t(176,139,'Each score   3/48     ·     All five   1/48',8,nav,'right',True)
 v=r('Fig2c_sciPlex3_physical_pairs').query("depth==16 and method in @ms")
 keys=['cell_line','replicate','plate_id'];g=v.pivot(index=keys,columns='method',values='empirical_percentile');h=v.pivot(index=keys,columns='method',values='exceeds_q95').loc[g.index]
 assert len(g)==48 and h.all(axis=1).sum()==1 and (h.sum()==3).all()
 for j,m in enumerate(ms):
  t(21,151.6+j*4.7,labs[j],ha='right')
  for i,k in enumerate(g.index):
   x=23+i*3.17;y=149.3+j*4.7
   if not j and h.loc[k].all():base.scatter([x+1.48],[148],marker='v',s=11,c=nav)
   value=g.loc[k,m]
   if j==0 and i%16==0:t(x+25,146,k[0],8,b=True)
   box(x,y,2.98,4.5,cmap(value))
   if h.loc[k,m]:dot(x+1.5,y+2.25,1.85,white)
   if i%8==0 and i>0:ln(x-.1,y,x-.1,y+4.55,white,1.45 if i%16==0 else .72)
 for j in range(100):box(23+j*.48,176,.68,2.2,cmap(j/99))
 t(20,177,'0');t(74,177,'1');dot(85,177,3.8,nav);dot(85,177,1.8,white);t(89,177,'Score above its permutation 95th percentile',ha='left')
 ln(2,182,178,182);head('e',2,187,'sciPlex3 · joint exceedance across depths')
 z=r('ED3_vehicle_depth')
 for i,q in enumerate(z.itertuples()):
  x=7+i*58;t(x,194,f'{q.depth} cells per arm',8,nav,'left',True);t(x+51,194,'Primary' if not i else 'Exploratory',7.5,grey,'right')
  for j in range(q.all_five_supported):box(x+.87*j,198,.72,4.1,nav if j<q.all_five_joint_exceedances else '#BCD3DE')
  t(x+51,200,f'{q.all_five_joint_exceedances}/{q.all_five_supported}',8,nav,'right',True)
 save('Figure_3')

def fig4():
 start(222);head('a',2,4,'Independent functional readouts')
 icon(12,17,'dish',teal);t(41,11,'Match',c=grey);t(23,14,'sciPlex3',8.5,teal,'left',True);t(23,20,'24 h · RNA',ha='left')
 for i,(lab,link,cap) in enumerate([('PRISM secondary','Structure × line','120 h · viability (−AUC)'),('NCI-60','Structure × line × dose','~48 h · growth inhibition')]):
  y=11+12*i;arr(43,17,53,y);icon(62,y,'mol' if not i else 'plate',blue if not i else purple);t(71,y,lab,8.2,nav,'left',True);t(97,y,link,ha='left');t(176,y,cap,ha='right')
 ln(2,31,178,31);head('b',2,36,'PRISM · 57 structures per cell line');head('c',105,36,'PRISM · rank associations')
 P=r('P').query("cohort_A==True")
 assert len(P)==114 and P.entity_key.nunique()==60
 for i,cl in enumerate(lines):
  t(33+i*47,43,cl,8.1,b=True);z=P[P.cell_line==cl]
  for j,m in enumerate(ms[:2]):
   a=ax(17+47*i,47+j*34,36,26)
   a.scatter(z[m],z.Y,s=11,color=cols[j],lw=.25,edgecolors=white,alpha=.78)
   a.set(xlim=(0,1.02),ylim=(-1.52,-.37),xticks=[0,.5,1],yticks=[-1.4,-1,-.6]);grid(a)
   if not i:a.set_ylabel('−AUC')
   else:a.set_yticklabels([])
   if not j:a.set_xticklabels([])
   a.text(.04,.93,labs[j],transform=a.transAxes,color=cols[j],weight='bold',va='top')
 t(58,116,'Source score',8)
 d=r('Fig3b_PRISM_associations').query("population=='A'").pivot(index='method',columns='cell_line',values='rho')
 for i,cl in enumerate(lines):
  t(126+11*i,43,cl,8,b=True)
  for j,m in enumerate(ms):
   v=d.loc[m,cl];x=126+11*i;y=53+10*j
   if not i:t(120,y,labs[j],ha='right')
   box(x-5.35,y-4.8,10.7,9.6,cmap((v-.35)/.46));t(x,y,f'{v:.3f}',7.5,white if v>.62 else nav)
 t(160,43,'Mean Δρ vs RMS',b=True);t(160,53,'Reference',c=grey)
 a=ax(146,58,30,40);zero(a)
 for j,q in enumerate(r('Fig3c_PRISM_paired_contrasts').sort_values('method').itertuples()):
  ci(a,j,q.simul95_low,q.delta_rho,q.simul95_high,colors[q.method])
 a.set(ylim=(3.5,-.5),xlim=(-.15,.15),xticks=[-.1,0,.1],yticks=[]);a.spines.left.set_visible(False)
 t(141,108,'All four simultaneous 95% CIs include zero',b=True)
 z=r('Fig3e_PRISM_replacements').query("population=='A' and method=='M2'").set_index('cell_line')
 t(142,116,f"Agreement replaces {int(z.loc['A549','added_n'])}/12 (A549) and {int(z.loc['MCF7','added_n'])}/12 (MCF7)",c=grey)
 ln(2,121,178,121);head('d',2,126,'Original lists — outcome coverage   ·   NCI-60 multidose')
 h=r('NCI_historical_coverage').query("resource=='DOSERESP' and method=='M2'").iloc[0]
 for j,(n,c,s) in enumerate([(h.added_covered,orange,'Added'),(h.removed_covered,blue,'Removed')]):
  y=133+6*j;t(22,y,s,ha='right');base.add_patch(Rectangle((25,y-1.9),75,3.8,fc=light,ec="#B1C2CB",hatch="////",lw=0));box(25,y-1.9,75*n/282,3.8,c);t(103,y,f'{n}/282',c=c,ha='left',b=True)
 t(148,133,f'{h.exclusive_covered}/{h.exclusive_records} measured',8.5,b=True);t(148,139,'Full contrast unknown',c=grey)
 ln(2,145,178,145);head('e',2,150,'Matched cohort — reselection');head('f',96,150,'Whole-list differences versus RMS')
 n=r('N').query("resource=='DOSERESP' and comparison_method=='M2' and membership in ['ADDED','REMOVED']")
 w=r('W').query("resource=='DOSERESP' and method=='M2'")
 g=n.merge(w,on=['resource','full_key','cell_line','dose_nM','direction'],validate='1:1')
 assert len(g)==180 and g.full_key.nunique()==37
 a=ax(17,165,69,36);grid(a)
 q=r('NCI_aggregate').query("resource=='DOSERESP' and method=='M2'").iloc[0]
 for i,(s,c,mu) in enumerate([('ADDED',orange,q.added_exchange_mean_Y),('REMOVED',blue,q.removed_exchange_mean_Y)]):
  z=g[g.membership==s].sort_values('Y');w=z.coefficient.abs();assert len(z)==90 and np.allclose(np.average(z.Y,weights=w),mu) and np.allclose(w,1/236)
  a.step(np.r_[-20,z.Y,135],np.r_[0,w.cumsum()/w.sum(),1],where='post',color=c,lw=1.15,ls='--' if i else '-')
  a.plot(z.Y,[-.056-.075*i]*len(z),'|',ms=3.4,c=c,alpha=.68,mew=.5)
  ln(10+42*i,158,16+42*i,158,c,1.4,'--' if i else '-');t(18+42*i,158,f'{s.title()}   {mu:.2f}',c=c,ha='left',b=True)
 a.set(xlim=(-20,135),ylim=(-.19,1.04),yticks=[0,.25,.5,.75,1],xticks=[0,30,60,90,120],ylabel='Cumulative weight',xlabel='Growth inhibition (native units)')
 t(46,214,'49 structures   ·   37 exchanged   ·   90 of 236 slots per list',7.5);t(46,219,'90/236 × 5.08406 ≈ 1.93884 units',8,b=True)
 for i,res in enumerate(['DOSERESP','ONECONC']):
  y=162+30*i;t(138,y-5,['DOSERESP · multidose','ONECONC · single concentration'][i],8,b=True)
  a=ax(119,y,55,16.8);zero(a)
  for j,m in enumerate(ms[1:]):
   v=r('NCI_aggregate').query('resource==@res and method==@m').iloc[0];z=r('NCI_intervals').query("resource==@res and method==@m and endpoint=='Y'").iloc[0]
   ci(a,j,z.lower,v.delta_Y,z.upper,colors[m],'s' if 'Bonferroni' in z.interval_type else 'o')
  a.set(yticks=range(4),yticklabels=labs[1:],ylim=(3.5,-.5),xlim=[(-4,8),(-18,8)][i],xticks=[[-4,0,4,8],[-16,-8,0,8]][i]);a.spines.left.set_visible(False);a.tick_params(axis='y',length=0)
 t(140,218,'Growth-inhibition difference (native units)')
 save('Figure_4')

from extended import install
install(globals())
if __name__=="__main__":
 for number in sys.argv[1:]:globals()[number]()
```
