## Supplementary tables, data and code for "How perturbation response scores shape follow-up selection in single-cell chemical screens": README.md

# Supplementary tables, aggregate source data and code

How perturbation response scores shape follow-up selection in single-cell chemical screens

The supplementary notes accompany the article. See 04_SUPPLEMENTARY/SUPPLEMENTARY_TABLE_INDEX.tsv for the tables, 05_SOURCE_DATA/SHARING_SCOPE.md for availability and 06_REPRODUCIBILITY/DATA_ORIGINS.tsv for attribution and reuse. The standalone fixed-list checker and its test data are in 08_PREPRINT_CANDIDATE/NM2_FIXED_LIST_CHECKER_V1.zip.
